# When the site predicts the diagnosis: evaluation and mitigation of site shortcuts in neuroimaging classifiers

**DOI:** 10.64898/2026.12.01.770434

**Authors:** Jincheng Hu, Ping Xie, Jiaxin Li, Sha Wang, Mengchen Liu, Guoqian Jiang

## Abstract

When diagnoses are associated with sites, classifiers can exploit site information and appear to generalize under subject-level cross-validation. We study class-pure data, where each training site contributes one diagnosis. Under an additive site-effect model, class-pure data separate diagnosis from site only if case and control sites have equal expected site effects, which these data cannot test. A design coefficient from site-by-class counts scales the site-effect variance of the pooled case-control contrast, whereas within-site case-control differences contain no site effect. This motivates three components: evaluation on held-out sites, bridging participants of the missing class, and a logistic loss on within-site case-control pairs. We tested each component against pre-specified criteria on resting-state fMRI from four cohorts covering autism, attention-deficit/hyperactivity disorder, major depressive disorder and schizophrenia, with the within-site area under the ROC curve (AUC) at held-out sites as reference. With one or two sites per class, subject-level cross-validation overestimated this reference by 0.37 to 0.46 on average in five cohort-disorder comparisons. Bridging participants raised the site-reversal AUC, computed on held-back opposite-class participants at training sites, more than as many same-class additions; in both autism cohorts, higher design coefficients corresponded to lower values. Linear within-site training kept the mean site-reversal AUC above 0.5 in every bridged design and lowered the mean within-site AUC relative to pooled training by at most 0.017 with five two-way bridges per site and 0.074 overall. In one autism cohort, sites holding both classes in unequal proportions produced a milder shortcut than class-pure sites, and within-site training kept the site-reversal AUC at 0.60 or above.

## 1. Introduction

Resting-state functional connectivity is widely studied as a candidate marker of psychiatric and neurodevelopmental disorders, including autism spectrum disorder (ASD), attention deficit hyperactivity disorder (ADHD), major depressive disorder (MDD) and schizophrenia (SZ). Because a single hospital rarely recruits enough participants, such studies pool data across sites, as in the ABIDE, ADHD-200 and SRPBS consortia [1, 2, 3].

Pooling increases the sample size but also introduces between-site differences in acquisition and recruitment. These differences can be as large as the effects of the disorders [4], and in three of the four cohorts studied here, connectivity features predicted site identity with a balanced accuracy of 0.72 to 0.92, against a chance level of at most 0.17 (Section 6.1). If the site is associated with the diagnosis, a model may exploit site information as a proxy for the diagnosis and fail to generalize to other sites, a phenomenon known as shortcut learning [5, 6].

This study addresses the most extreme form of association between site and diagnosis. For example, a child psychiatry clinic may scan children with autism, whereas typically developing children are scanned at a university laboratory in another city. Each site then contributes participants of a single diagnosis, so that the site determines the label; we call such sites *class-pure*. Class-pure sites arise naturally, because patients are recruited where they are treated and controls where they are most readily recruited. Such sites also occur in public consortia: the ABIDE-II collection KUL_3 contains only autistic participants, and several ADHD-200 and SRPBS sites contribute only controls to a given comparison. The training data of an early classifier of adult autism included a site that recruited only controls because it was not a medical institution [7]. Early COVID-19 chest radiograph collections had the same structure [8].

Subject-level cross-validation can obscure such site shortcuts, because a held-out patient comes from a site that contributed only patients to training. This bias requires no leakage: training and test participants are disjoint, but they share the association between site and diagnosis. In 50 repeats of our ABIDE-I experiments with two training sites per class, subject-level cross-validation estimated a mean area under the ROC curve (AUC) of 0.94 for models whose mean within-site AUC at independent held-out sites, which compares cases and controls from the same site, was 0.575. Subject-level performance reported from class-pure data can therefore be dominated by site information.

In a systematic study of data leakage in connectome-based prediction, Rosenblatt et al. noted that leakage through site correction would likely have a large impact if patients were scanned at one site and controls at another, and that a model intended for new sites requires leave-one-site-out prediction [9]. Their analyses, however, did not include data in which patients and controls were scanned at different sites, where subject-level cross-validation is biased even without leakage. Leaving out whole sites is an established protocol [10], yet when each held-out site contributes a single class, the resulting AUC compares cases and controls from different sites, whereas a model deployed at a new hospital must separate that hospital’s own cases from its own controls, which is what the within-site AUC measures.

Existing correction methods do not resolve the problem either. Harmonization protects the diagnosis as a covariate [11, 12], which is impossible when diagnosis and site coincide; debiasing methods require *bias-conflicting* samples [13, 14, 15], here cases at control sites or controls at case sites, and none are available; and exact site invariance [16, 17, 18] removes the information that separates the classes [19]. These methods can reweight or transform the available observations, but class-pure training data supply no within-site case-control contrast with which to distinguish the diagnosis from an unrestricted site effect. In genomics, completely confounded batch designs likewise preclude both batch correction and reliable prediction [20, 21].

We address this problem with a site-level framework (Fig. 1). We describe site effects with an additive model, in which each site shifts the features of all its participants by the same amount regardless of diagnosis, as in the location part of the ComBat model [11, 12]. Under this model, class-pure data cannot separate diagnosis from site without an assumption on the site effects. The pooled difference in class means is unbiased if case and control sites have equal expected site effects, which these data cannot test, and under the stronger assumption of exchangeable site effects, additional participants of each site’s own class do not reduce the site component of its error. The site shift cancels, however, in the difference between a case and a control from the same site.

**Figure 1:**
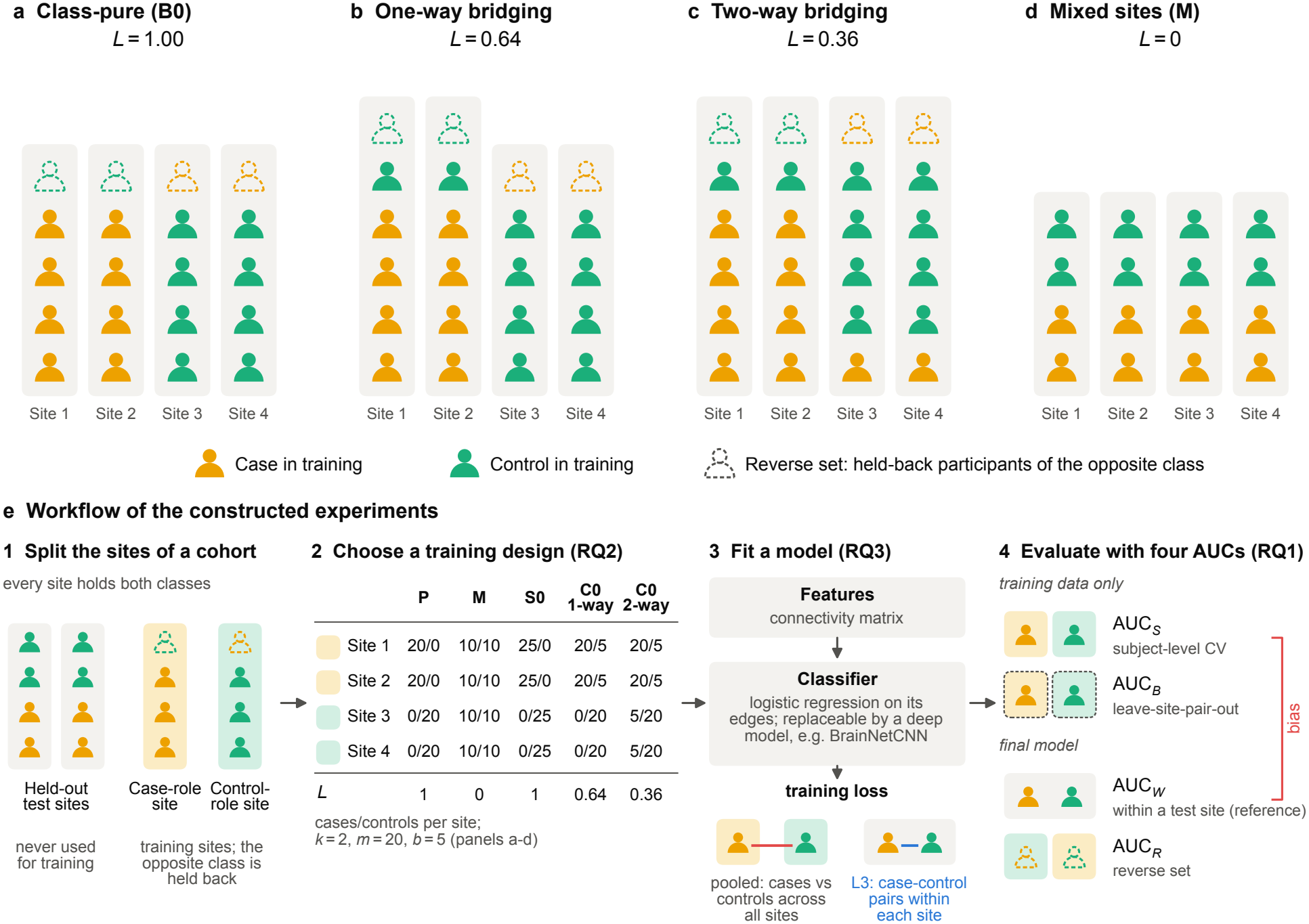
Training designs and workflow of the constructed experiments. (a–d) Designs with *k* = 2 sites per class; each column is one site and each figure five participants (*m* = 20, *b* = 5); dashed figures mark the reverse set, and *L* is the design coefficient of Eq. (5). The mixed reference (d) assigns no class roles and has no reverse set. (e) Workflow shared by all constructed experiments: (1) split the sites of a cohort; (2) choose a training design, which sets *L*; (3) train a replaceable classifier with the pooled loss or on within-site case-control pairs (L3); (4) evaluate with four AUCs, each comparing a different pair of participants (Table 1). Dashed outlines mark sites left out of an LSPO fold; the bias is the difference between an internal estimate and AUC_*W*_ (Section 5.2).

The model motivates three components. For evaluation, models are assessed on held-out sites. When only class-pure training data are available and each class has at least two training sites, one case site and one control site can be held out together, which we call leave-site-pair-out (LSPO). Participants of the opposite diagnosis held back at the training sites form a reverse set, on which we compute a site-reversal AUC; in a collection that is class-pure by origin, they must be recruited for this purpose. For design, a design coefficient *L*, computed from the planned table of participants per site and class, guides the recruitment of a few *bridging* participants of the missing class. For estimation, a classifier is trained only on within-site case-control pairs. The three components correspond to three research questions:

**Table 1:** Quantities, reference standards and components defined in this study. AUC values follow Eq. (2), with ties counted one half, on the pair sets of Eq. (3). Source: this study, or the work from which a quantity is taken.

| Quantity | Definition | Source |
|---|---|---|
| *AUC measures* |  |  |
| Within-site AUC at site *r*, AUC<sub>*W*,*r*</sub> | AUC(𝒫<sub>*W*,*r*</sub>), over the case-control pairs of held-out site *r*; unchanged by an offset shared by all scores of the site | [26] |
| Within-site AUC, AUC<sub>*W*</sub> | Mean of AUC<sub>*W*,*r*</sub> over the held-out sites that hold both classes, with equal weight; reference standard for every evaluation protocol | This study |
| Pair-weighted within-site AUC, $\widetilde{\mathrm{AUC}}_W$ | AUC over all within-site case-control pairs, so that sites count by their numbers of pairs; tuning criterion of L3 | [26] |
| Seen-site AUC, AUC<sub>*S*</sub> | AUC(𝒫<sub>*S*</sub>): held-out case at a case-role site, held-out control at a control-role site; estimated by subject-level cross-validation | This study |
| Between-site AUC, AUC<sub>*B*</sub> | AUC(𝒫<sub>*B*</sub>): case and control from two different held-out sites; leave-site-pair-out estimates a target of this form | This study |
| Site-reversal AUC, AUC<sub>*R*</sub> | AUC(𝒫<sub>*R*</sub>) on the reverse set: held-back case at a control-role site, held-back control at a case-role site; below 0.5 with AUC<sub>*W*</sub> above 0.5, it indicates a site shortcut | This study; two-batch contrast of [21] |
| Same-diagnosis site AUC | AUC separating unused participants of one diagnosis at case-role sites from those at control-role sites; above 0.5 means higher scores at case-role sites | This study |
| *Design* |  |  |
| Class-pure site | Site that contributes participants of only one class to the training sample, *a*<sub>*s*</sub> + *t*<sub>*s*</sub> > 0 and *a*<sub>*s*</sub>*t*<sub>*s*</sub> = 0 | This study |
| Design coefficient, *L*; relative design coefficient, *L*/*L*<sub>pure</sub> | *L* = ∑<sub>*s*</sub> *c*<sub>*s*</sub><sup>2</sup>, where *c*<sub>*s*</sub> is the share of the training cases at site *s* minus its share of the training controls (Eq. 5), computed from the planned table of participants; *L*/*L*<sub>pure</sub>, with *L*<sub>pure</sub> = 2/*k*, is the fraction of the site term of the class-pure design that a design retains | This study |
| Bridging participants | Participants of the missing class recruited at a class-pure site in the same way as its original participants; one-way at the sites of one role, two-way at all training sites | This study |
| Cost of class purity, M−P | Difference in AUC<sub>*W*</sub> between the mixed design M, the reference, and the class-pure design P with the same sites and numbers of participants | This study |
| *Evaluation and estimation* |  |  |
| Leave-site-pair-out, LSPO | Holds out one case site and one control site in each of *k*<sup>2</sup> folds and averages the fold AUCs; requires *k* ≥ 2 | This study |
| Additional drop, DiD | Drop in AUC of a collection that is class-pure by origin when its site is held out, minus the drop of mixed-site participants of the same class, the reference | This study |
| Within-site pairwise logistic loss, L3 | Logistic loss on the score differences of within-site case-control pairs, tuned by $\widetilde{\mathrm{AUC}}_W$; pooled training is the reference | This study; matched-pair principle of [47] |

**RQ1** *Evaluation*. How closely do subject-level cross-validation and leave-site-pair-out evaluation agree with the within-site AUC at independent held-out sites when the training sites are class-pure?

**RQ2** *Design*. Do additional participants of the missing class reduce the reliance of a model on the site more than the same number of additional participants of each site’s own class, and can the effect of a design be anticipated from its table of participants per site and class?

**RQ3** *Estimation*. On the same bridged data, can training on within-site case-control pairs improve the site-reversal AUC relative to pooled training while preserving the within-site AUC at held-out sites?

That connectivity predicts the site shows that site information is available, not that a diagnostic model uses it, and a lower AUC at new sites does not by itself show such use, because new sites also differ in population and acquisition. We therefore construct class-pure training sets from sites that contain both classes, so that the site-reversal AUC falls below 0.5 when the model ranks by site, and the within-site AUC at independent held-out sites tests whether it distinguishes cases from controls at a new site. Matched comparisons isolate the roles of class composition and of the training objective (Section 5.3), and each component was tested against criteria fixed in advance on resting-state fMRI from four cohorts covering four disorders. To cover associations between site and diagnosis that fall short of class purity, we also varied the case fraction across training sites that all contain both classes. Natural collections provide a descriptive check of the evaluation step; the effects of bridging and within-site training were established in constructed designs.

The central idea of this study is that a within-site contrast between classes is an experimental condition that can be designed. This contrast determines which evaluation targets can be measured directly and which comparisons a training loss can use. From a machine learning perspective, class-pure sites constitute a spurious correlation without bias-conflicting samples, and our results show that a small number of such samples, collected by design, weakens it, and that training on the within-site contrasts they create removes most of it.

## 2. Related work

### 2.1. What evaluation protocols estimate

An evaluation protocol estimates discrimination on a particular set of case-control pairs, and common protocols differ in the pairs they use. Subject-level cross-validation holds out participants of the training sites, so its estimate includes any site difference that the model has learned; confounding between batch and group inflates such estimates [22], and residual site effects can bias accuracy unless the evaluation accounts for sites [23]. In histopathology, compared with folds that ignored the site, keeping each submitting site within a single fold lowered the estimated AUC by 0.069 on average across 58 prediction targets [24]. Across 13 medical datasets of five modalities, the AUC on held-out patients of the training dataset exceeded the AUC on an external dataset by 0.20 on average, a gap that the authors attributed to shortcuts through acquisition differences that the training and test folds share [25]. Validation on held-out sites instead evaluates transfer to sites excluded from training [10]. When each held-out site contributes a single class, however, no AUC can be computed within a held-out site, and an AUC over several held-out sites compares cases and controls from different sites; discrimination between clusters differs from discrimination within clusters [26]. Leave-pair-out cross-validation, which holds out one case and one control at a time, is nearly unbiased for the AUC in small samples [27]; leave-site-pair-out evaluation holds out a case site and a control site instead, so each fold compares the cases of one held-out site with the controls of another. Evaluation protocols can also conceal leakage through model selection [28] or instability across training domains [29].

Test sets can be constructed so that the association between a nuisance variable and the label is removed or reversed. A hip fracture model with an AUC of 0.78 on a random test set reached 0.52 on a test set in which fracture risk was balanced across patient and hospital process variables [30], and test sets in which a synthetic attribute is anticorrelated with the label estimate the worst-case loss from a shortcut [31]. The within-site AUC removes the association from the comparison, because a case and a control of the same site share any site offset in their scores, and the reverse set of Section 3.1 reverses it with real participants of the training sites, so that a model that scores case-role sites higher has a site-reversal AUC below 0.5. Table 1 states the pairs that each protocol compares, and Section 6.2 measures how far each estimate lies from the within-site AUC at new sites.

### 2.2. What corrections require and what designs add

Existing corrections require, explicitly or implicitly, some overlap between site and diagnosis, which class-pure data do not provide. Harmonization models such as ComBat [11, 12] and its deep variants [32] protect the diagnosis as a covariate, which requires the diagnosis not to be perfectly collinear with the site indicators. Even with partial overlap, batch correction can shrink true group differences or create spurious ones when groups are unevenly distributed across batches [33]. The apparent gains of ComBat with a protected diagnosis can arise from the use of the diagnoses of test participants [34], and when covariate distributions barely overlap, causal methods decline to decide whether a batch effect exists [35].

Shortcut learning, often through the hospital or acquisition source [5, 6, 8, 30], is addressed by group reweighting [13], contrastive learning across attributes [14], emphasis of bias-conflicting samples [15], class-wise loss balancing [36] and domain generalization for classes seen in a single domain [37]. These methods can be run on class-pure data, group reweighting with each site as a group, but without a contrast between classes within a site the diagnostic effect cannot be separated from unrestricted site effects (Proposition 1(a)), and such data contain no bias-conflicting samples. Multi-site classifiers of functional connectivity, including population graphs [38, 39], domain adaptation [40, 41], federated learning [42], site-dependence minimization [18] and site-wise confounder correction [43], were developed on data in which most sites contain both classes. Adversarial training [16, 17, 44] learns features from which a nuisance variable such as the site cannot be predicted; when each site holds one class, features that do not predict the site do not predict the diagnosis either. Section 6.3 evaluates group reweighting, the population graph of Parisot et al. [38] and the pipeline of Kunda et al. [18] on class-pure data, and Section 6.5 evaluates adversarial removal of site information on bridged data.

Design-based remedies create the missing overlap instead of correcting for its absence. In genomics, a predictor trained on two batches that each held one outcome failed on the unseen combinations [21]. Remeasured controls [45] and technical bridging samples [46] measure the same material in several batches, whereas the reference panel design of single-cell studies requires only that batches share cell types, with one batch containing all of them and every other batch at least two [20]. In neuroimaging, traveling-subject designs scan the same participants at several sites to separate measurement from recruitment differences [4]. Like the reference panel design, our bridging participants create overlap in class rather than repeated measurement: they are new individuals of the missing class at the same site, and under an additive site effect the shift of their site cancels in the difference between a case and a control of that site. Within-site contrasts are also the basis of conditional logistic regression for matched case-control data [47] and of site fixed effects; L3 applies this principle to the pairs that bridging creates. The pairs of L3 share the site and differ in label, so they correspond to the hard negatives of contrastive debiasing, which share the spurious attribute but differ in class [14]. Dataset audits estimate the risk of a shortcut from collected data, by the association of an attribute such as the acquisition site with the label and by how well the input predicts the attribute [31]. The design coefficient *L* of Section 3.3 requires only the planned table of participants per site and class, so it can be computed before any data are collected, and under exchangeable site effects it is the coefficient of the site covariance in the variance of the difference between the class means.

## 3. Problem setting and theory

This section formalizes the problem and the reasoning behind the three components of Section 4. Section 3.1 defines the designs, the site-effect model and the performance measures. Section 3.2 shows that, without an assumption that cannot be tested, class-pure data cannot separate the diagnostic effect from site effects. Section 3.3 measures how much site variation any design passes into the difference of the class means, Section 3.4 shows that within-site contrasts remove this variation at the cost of a smaller effective sample size whenever the case fraction differs between sites, and Section 3.5 links the design coefficient to the scores from which the AUCs are computed. Supplementary Section S1 contains the proofs of Propositions 1–3 and Corollary 1 and two further propositions: Proposition S1 concerns the score gaps of linear scorers, and Proposition S2 the within-site and between-site AUC targets. That section also gives boundary cases of the allocation result, the argument on site-invariant representations and a Monte Carlo check.

### 3.1. Class-pure sites, designs and targets

#### Designs

Participant *i* at site *s*(*i*) has a feature vector *x*_*i*_ ∈ ℝ^*d*^, here the edges of a functional connectivity matrix, and a diagnosis *y*_*i*_ ∈ {0, 1}, with 1 for a case. The training *design* is the table of how many cases *a*_*s*_ and controls *t*_*s*_ each site contributes, with totals *N*_*A*_ = ∑_*s*_ *a*_*s*_ and *N*_*T*_ = ∑_*s*_ *t*_*s*_. A training site is *class-pure* if it contributes participants of only one class to the training sample, that is, if *a*_*s*_ + *t*_*s*_ *>* 0 and *a*_*s*_*t*_*s*_ = 0; the same site may hold both classes in the original cohort. We study training sets in which each class comes from *k* class-pure sites with *m* participants each, so that each class has *n* = *km* participants. Such a set can be augmented with *bridging participants*: *b* participants of the other class, recruited at the same site and processed through the same acquisition pipeline. *One-way* bridging adds controls only to the case sites; *two-way* bridging adds the missing class at every site. Fig. 1a–d shows these designs for *k* = 2, *m* = 20 and *b* = 5, with each column a site and each figure five participants. In the class-pure design (a), sites 1 and 2 contribute only cases and sites 3 and 4 only controls. One-way bridging (b) adds five controls to each case site, and two-way bridging (c) also adds five cases to each control site. The mixed design (d) uses the same four sites and the same number of participants as (a) but draws both classes from every site; it is the reference for the cost of class purity (Section 5.2). The value above each panel is the design coefficient *L* of Section 3.3, which falls from 1 for the class-pure design to 0.64, 0.36 and 0.

#### Site-effect model

Throughout, we use the additive model

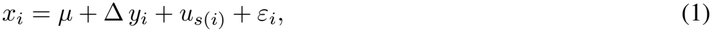

where *µ* is a common intercept, Δ is the mean difference between a case and a control of the same site, *u*_*s*_ is the shift added by site *s*, and *ε*_*i*_ is individual variation. The *ε*_*i*_ are i.i.d. with mean 0 and covariance Σ_*ε*_, independent of the site effects and of the design. The results below rely on different subsets of two assumptions.

(A0) *Additivity*: the site effect is the same for both classes within a site, so the expected case-control difference Δ_*s*_ at every site equals Δ, and there is no site-by-diagnosis interaction *η*_*s*_ = Δ_*s*_ − Δ.

(A1) *Exchangeable site effects*: the *u*_*s*_ are i.i.d. with mean *m*_*u*_ and covariance Σ_*u*_, independently of which class a site contributes. The unbiasedness of the pooled mean contrast in Propositions 1(b) and 2 holds already under the weaker (A1^*′*^): E[*u*_*s*_] does not depend on the class a site contributes; the variance expressions and the score gaps of Section 3.5 use (A1).

The site effect *u*_*s*_ collects the measurement and sampling differences of a site that its cases and controls share, and such differences can be as large as disorder effects [4]. Differences in the clinical composition of the cases between sites, such as illness duration or medication, violate (A0) if they make Δ_*s*_ vary by site. Systematic recruitment differences violate (A1^*′*^) if they shift the mean site effect of case sites relative to control sites. When no site holds both classes, neither assumption can be checked from the data.

#### Performance measures

For a score *f* and a set P of case-control pairs, let

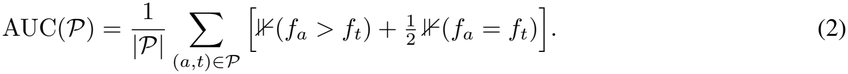

Let *S*_*A*_ and *S*_*T*_ be the training sites assigned the case role and the control role, respectively, in the class-pure design; these roles are fixed before any bridging participants are added, so they remain defined when bridging gives every site both classes. In Section 6.6, the case-leaning and control-leaning sites take these roles. Let *S*_*N*_ be a set of held-out sites, not used for training, that contain both classes. Pairs are formed only from participants who were not used for training, so bridging participants are excluded, and the four main measures, listed with the other quantities defined in this study in Table 1, differ in the sites from which the two members of a pair are drawn:

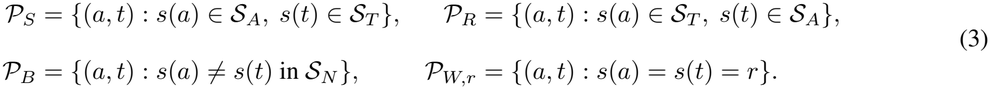

The seen-site AUC is AUC_*S*_ = AUC(P_*S*_), and the between-site AUC is AUC_*B*_ = AUC(P_*B*_). The within-site AUC at a held-out site *r* ∈ *S*_*N*_ , AUC_*W,r*_ = AUC(P_*W,r*_), is the cluster-specific concordance of van Klaveren et al. [26], and AUC_*W*_ is its mean over these sites with equal weight. AUC_*W*_ is the reference throughout, because a classifier deployed at a new site has to rank the cases of that site above its controls; Section 4.1 shows which measure each evaluation protocol estimates. The participants in *P*_*R*_ form the *reverse set*: they are held back at the training sites, and their diagnosis is opposite to the role assigned to their site; Fig. 1a–c draws them as dashed figures. A model that scores case-role sites higher orders these pairs incorrectly, so a site-reversal AUC AUC_*R*_ = AUC(P_*R*_) well below 0.5, together with an AUC_*W*_ above 0.5, indicates a site shortcut; Parker and Leek used the same contrast with two genomic batches [21].

### 3.2. Non-identifiability of the diagnostic effect in class-pure designs

A difference between a case-only and a control-only site may reflect a disease effect, a site effect or any combination of the two, and additional participants of the class that each site already contributes cannot distinguish between them.

#### Proposition 1

(Class-pure sites). *Suppose every training site is class-pure. (a) If the site effects are unrestricted*, (Δ, {*u*_*s*_}) *and* (Δ + *δ*, {*u*_*s*_ − *δ γ*_*s*_}), *where γ*_*s*_ *is the class of site s, generate the same distribution of the training data for every δ* ∈ ℝ^*d*^; *hence any estimator T satisfies* max{E∥*T* − Δ∥^2^, E∥*T* − Δ − *δ*∥^2^} ≥ ∥*δ*∥^2^*/*4. *(b) Under (A1), with k sites per class and m participants per site, the difference of the two class means* 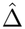 *is unbiased and*

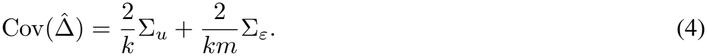

Part (a) holds because Δ*γ*_*s*_ and *u*_*s*_ enter the data only through their sum: at a case site, only the total of the diagnostic effect and the site shift is observed. Moving any amount from one to the other leaves the training data unchanged, so the case sites as a group may differ systematically from the control sites, and no estimator can rule this out. Because the two parameter values produce the same data, any estimator has, under at least one of them, an expected squared error of at least ∥*δ*∥^2^*/*4, however many participants each site contributes. Part (a) is the multi-site form of the observation that completely confounded batch designs admit no correction [20].

Part (b) states what an assumption buys. If the site effects are exchangeable, as (A1) assumes, the difference of the class means is correct on average over sites drawn anew, but its error has two parts. The site term 2Σ_*u*_*/k* depends only on the number of sites per class, whereas the noise term 2Σ_*ε*_*/*(*km*) shrinks as the number of participants per site grows. Adding participants of the same class to class-pure sites therefore cannot substitute for adding sites, and (A1) itself cannot be checked from class-pure data.

### 3.3. The design coefficient

Proposition 1 covers only designs in which every site is class-pure. Bridging produces designs in which some or all sites hold both classes, and sites that hold both classes in different proportions, studied in Section 6.6, also lie between the class-pure and the mixed design. For any design define

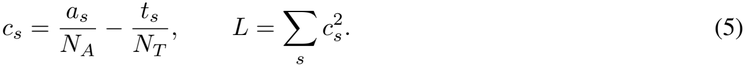

Here *c*_*s*_ is the share of all training cases at site *s* minus its share of all training controls. A site that supplies a quarter of the training cases and a quarter of the training controls has *c*_*s*_ = 0: its shift enters both class means equally and cancels in their difference. A case-only site that supplies half of the cases has *c*_*s*_ = 0.5, and its shift enters the case mean alone. *L* sums their squares over sites; under (A1), it is the coefficient of the site covariance in the variance of the difference between the class means.

#### Proposition 2

(Design coefficient). *Under (A0)*, 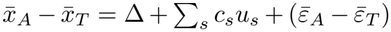. *Under (A1) this contrast is unbiased and*

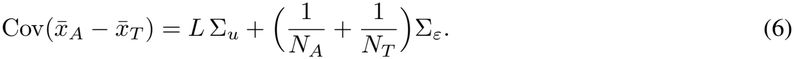

*L* = 0 *if and only if all non-empty sites have the same case fraction; a 1:1 ratio is not required. For the symmetric designs of Section 3.1, with k sites per class, m participants per site and b bridges per bridged site*,

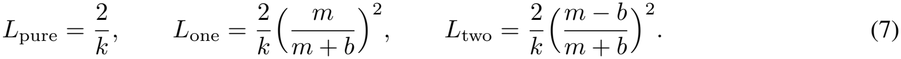

Because *L*_pure_ = 2*/k* is the coefficient of the site term in Proposition 1(b), Proposition 2 extends that result to any design. For *k* = 2 and *m* = 20, five two-way bridges per site reduce *L* from 1 to 0.36, the site term of a class-pure design with 2*/*0.36 ≈ 5.6 sites per class. The following corollary gives the allocation of a bridging budget that minimizes *L*.

#### Corollary 1

(Allocation). *Let U controls be added to the case sites and V cases to the control sites. Over real-valued allocations: (i) for fixed U and V* , *L is minimized by spreading each budget evenly over the sites of its side. (ii) if the total budget B* = *U* + *V may be split between the sides and B* ≤ 2*km, that is, if the bridges do not outnumber the original training participants, L is minimized by U* = *V* = *B/*2, *i*.*e. B/*(2*k*) *bridges per site. The condition B* ≤ 2*km cannot be dropped (Supplementary Section S1)*.

### 3.4. Within-site contrasts and site invariance

Bridging reduces the site term but does not eliminate it unless *L* = 0. A case and a control from the same site carry the same site shift *u*_*s*_, which cancels in their difference.

#### Proposition 3

(Within-site contrasts). *(a) Under (A0), for a case a and a control t at the same site, x*_*a*_ − *x*_*t*_ = Δ + *ε*_*a*_ − *ε*_*t*_. *Any deterministic procedure that uses only such within-site differences, with a fixed penalty and tuning rule, is invariant to arbitrary changes of the site shifts u*_*s*_. *(b) Let h*_*s*_ = *a*_*s*_*t*_*s*_*/*(*a*_*s*_ + *t*_*s*_), *H* = ∑_*s*_ *h*_*s*_, *and, at each site with* 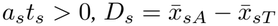; *suppose H >* 0, *and let sums involving D*_*s*_ *run over these sites. The least-squares slope of x on y with site fixed effects equals* 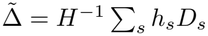, *which is unbiased with covariance* Σ_*ε*_*/H*.

Part (a) is the basis of the within-site estimator L3 of Section 4.3, which uses only within-site case-control differences and tunes its penalty by within-site pairs. Part (b) shows the trade-off with Proposition 2. The within-site contrast contains no site term *L*Σ_*u*_, but only sites that hold both classes contribute, each with weight *h*_*s*_, and class-pure sites carry no weight. The effective sample size *H* of the within-site mean contrast is therefore at most that of the pooled contrast, *N*_*A*_*N*_*T*_ */*(*N*_*A*_ + *N*_*T*_), with equality only when all sites have the same case fraction, that is, when *L* = 0. For *k* = 2, *m* = 20 and five two-way bridges per site, every site has *h*_*s*_ = 20 · 5*/*25 = 4 and *H* = 16, whereas the pooled contrast has a noise term of Σ_*ε*_*/*25 and, in addition, the site term 0.36 Σ_*u*_. Unlike Propositions 1(b) and 2, part (b) requires no assumption on the site effects beyond (A0): they may take any values and may differ systematically between case-role and control-role sites, so the untestable (A1^*′*^) is no longer needed. Under (A1), which of the two contrasts has the smaller error depends on how large the site variation is relative to the individual variation; if (A1^*′*^) fails, the pooled contrast is biased by ∑_*s*_ *c*_*s*_ E[*u*_*s*_] unless this weighted sum vanishes, as it does when *L* = 0. The practical limits of the invariance in part (a) are discussed in Sections 4.3 and 8.

Making the representation independent of the site is not an alternative on class-pure data. When each site holds one class, the site determines the diagnosis, so a representation that carries no information about the site carries none about the diagnosis either [19]; Supplementary Section S1 gives the argument. Class-conditional alignment [44] aligns sites only within a class: case-role sites are aligned with one another and control-role sites with one another, and the difference between the two groups is left unconstrained. Section 6.3 evaluates the MIDA pipeline, which reduces the dependence of the features on the site, and Section 6.5 an adversarial network on bridged data.

### 3.5. Design coefficient and expected score gaps

Propositions 1–3 concern the estimated diagnostic direction, whereas a classifier is evaluated by the scores it assigns to new participants. Proposition S1 in the Supplementary Material, derived after the experiments, links the design coefficient to these scores for a linear scorer whose weight vector is a fixed positive semidefinite matrix *Q* times the estimated diagnostic direction; with *Q* equal to the identity, the weights are the difference of the class means. Under (A0) and (A1), in the symmetric designs, with *b* ≤ *m* under two-way bridging, the expected score gap between the case and the control of a reverse-set pair contains, besides the diagnostic signal Δ^⊤^*Q*Δ, the site term 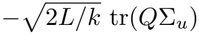. This term is never positive: it lowers the expected score of a case from a control-role site relative to that of a control from a case-role site, and so pushes the ranking of the reverse set towards reversal. For a pair from P_*S*_, the pairs compared by subject-level cross-validation, the term has the same magnitude and the opposite sign, so the same shortcut favors the correct ranking of these pairs and can inflate AUC_*S*_. In both cases its magnitude grows with 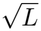 for fixed *k*.

The site term vanishes for a pair from the same site, because the shift of that site enters both scores equally. Within-site comparisons such as AUC_*W*_ therefore do not register it. In the symmetric designs, sites with the same role have the same coefficient *c*_*s*_, so the shortcut becomes visible only in comparisons between sites with opposite roles, such as AUC_*R*_ and the same-diagnosis site AUC of Section 5.4; in general, the site term of a pair depends on the difference *c*_*s*_ − *c*_*r*_ between the coefficients of its two sites. For the scorer built from the within-site contrast of Proposition 3, which follows the same principle as L3, the expected site term vanishes for every pair. Section 6.4 tests the corresponding relation between *L* and AUC_*R*_. The proposition describes expected score gaps for a fixed *Q*; the AUC also depends on the spread of the scores, so the proposition gives no guarantee for the AUC, in particular not for regularized logistic regression with a tuned penalty.

## 4. Site-level evaluation, design and estimation

Proposition 1 implies that, when sites are class-pure, the independent units of evidence are sites rather than participants: additional participants of the same class at a site estimate the mean of that site more precisely but do not separate it from the diagnosis. The framework therefore has three components, each compatible with standard score-based classifiers (Fig. 1e), and each takes the site as its unit: evaluation holds out sites (Section 4.1), the design adds the missing class at training sites to lower *L* (Section 4.2), and estimation uses only within-site contrasts (Section 4.3). Each evaluation protocol has its own requirements, stated below; L3 needs sites that hold both classes, which mixed sites already provide and bridging creates at class-pure sites.

### 4.1. Evaluation protocols

#### Subject-level cross-validation

For the class-pure design P, when folds are drawn over participants, every test participant shares a site with training participants of the same class. The procedure therefore estimates AUC_*S*_ rather than AUC_*W*_ , and a site shortcut contributes to the estimate as if it were diagnostic signal. Section 3.5 shows that the site term of the expected score gap is positive for the pairs in P_*S*_, a mechanism that can inflate the estimate; by Proposition 1, this term does not shrink as *m* grows for fixed *k*, so recruiting more participants of the same class per site does not remove it. In our experiments with one or two sites per class, subject-level cross-validation overestimated AUC_*W*_ by 0.37 to 0.46 on average (Section 6.2). Its AUC is averaged over folds, because pooling scores from different models can bias the AUC in small samples [27], and LSPO is averaged in the same way.

#### Leave-site-pair-out (LSPO)

On class-pure data, the usual leave-one-site-out split holds out a site with only one class, on which no AUC can be computed; the smallest held-out unit with both classes is one case site together with one control site. Each fold of LSPO therefore holds out one case site and one control site, trains on the remaining *k* − 1 sites of each class and computes the AUC on the two held-out sites; the estimate is the mean over all *k*^2^ pairs, so it requires *k* ≥ 2. The two held-out sites did not contribute to training, so under (A1) the site direction learned by the model has no systematic relation to their site effects, and LSPO does not count the shortcut as diagnostic signal; if case sites and control sites differ systematically, for example in acquisition protocol, a held-out pair shares this difference and LSPO can count it. Each fold compares a case from one held-out site with a control from another, so the fold average, with a different model in each fold, estimates a between-site target of the form AUC_*B*_ rather than AUC_*W*_. For Gaussian site effects and residuals and a fixed linear score *w*^⊤^*x* with *w*^⊤^Δ *>* 0 and *w*^⊤^Σ_*ε*_*w >* 0, AUC_*B*_ ≤ AUC_*W*_ (Proposition S2 in the Supplementary Material). LSPO also trains on one site pair fewer than the final model. Both differences tend to lower the LSPO estimate, but for a refitted model the theory does not fix the sign of its error, so we report its empirical bias and spread.

#### Site-reversal stress test

Section 3.5 shows that, in the symmetric designs, the site term enters only comparisons between training sites with opposite roles, which neither AUC_*W*_ nor LSPO contains; the reverse set provides exactly such comparisons. In a collection that is class-pure by origin, the reverse set must be recruited in both directions, cases at control-role sites and controls at case-role sites, for example by holding back some participants of two-way bridging. A value of AUC_*R*_ well below 0.5 indicates that the model ranks by site or has learned the diagnostic direction with the wrong sign; an AUC_*W*_ above 0.5 excludes the second. A value at or above 0.5 does not establish that the model ignores sites, since diagnostic signal can mask site offsets; the same-diagnosis site AUC of Section 5.4 compares participants of one diagnosis and is therefore not subject to this masking.

### 4.2. Design criterion

The design criterion is to choose, among feasible recruitment plans, the one with the smallest *L*. In the symmetric designs, a larger *L* shifts the expected score gap of reverse pairs towards reversal (Section 3.5), and Section 6.4 observes a corresponding association between *L* and AUC_*R*_, exploratory in ABIDE-I and pre-specified in ABIDE-II. The design coefficient (Eq. 5) depends only on the table of participants per site and class, so recruitment plans can be compared by *L* before data collection; *L/L*_pure_ gives the fraction of the site term of the class-pure design with the same *k* that a plan retains, and, for *L >* 0, 2*/L* is the equivalent number of class-pure sites per class in the site-variance term. By Corollary 1, a fixed budget is best spread evenly over the sites and, for budgets *B* ≤ 2*km*, divided equally between case and control sites. The corollary concerns real-valued allocations; when the budget cannot be divided evenly, the feasible integer tables should be compared directly by *L*, because rounding the even allocation need not minimize *L* (Supplementary Section S1). *L* treats the site effects of different sites as independent. Collections of one institution may share a scanner, so their site effects can be positively correlated; when cases and controls must be collected separately, placing the two collections at the same institution can then lower the site variance that enters the class contrast (Section 6.4). Bridging participants should be recruited in the same way as the original participants of the site: controls from a different population scanned on the same machine can change the case-control difference at that site, which violates (A0).

### 4.3. Within-site estimation

#### Within-site pairwise logistic loss (L3)

A pooled model, the standard approach, fits one logistic regression to all training participants regardless of their site, with one loss term per participant, so any feature that separates case sites from control sites improves its fit; on class-pure data, separating the classes and separating case sites from control sites are the same task. L3 also fits one model to all training sites, but Proposition 3 motivates training only on differences between a case and a control from the same site; pairing is used only during training, and at test time each participant is scored individually. Let *P* = {(*a, t*) : *s*(*a*) = *s*(*t*), *y*_*a*_ = 1, *y*_*t*_ = 0} be the within-site case-control pairs, *N*_pair_ = |*P*|, and *z* the standardized features. L3 fits *f* (*x*) = *w*^⊤^*z* without intercept by minimizing

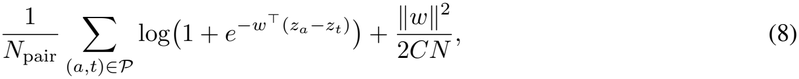

where *N* is the number of training participants, so that *C* has the same scale as in standard logistic regression. A direction along which only the sites differ changes both scores of a pair equally and therefore cannot lower the loss; only directions that separate cases from controls within a site are rewarded. An intercept would cancel in every difference, so the model has none. Class-pure sites contribute no pairs, so L3 cannot be trained on the class-pure design P. The site shift cancels in every difference *z*_*a*_ − *z*_*t*_, but because the standardization is estimated from all training participants, its scale depends on the site shifts, so our implementation is invariant to them only approximately. Up to normalization, the data term of L3 equals the negative conditional logistic log-likelihood [47] when every site with both classes holds one case and one control; class-pure sites contribute to neither, and with larger mixed strata the two differ (Supplementary Section S1).

#### Hyperparameter selection

*C* is selected in an inner cross-validation on the training participants, with min(5, *b*) folds stratified by site and diagnosis, so that every validation fold holds both classes at every bridged site. The criterion is the pair-weighted within-site 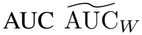 of each validation fold (Table 1), averaged over folds; unlike AUC_*W*_ , which weights sites equally, it weights all within-site case-control pairs of the fold equally. The pooled models are tuned, as is common, by subject-level inner cross-validation, which rewards a site shortcut; 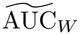 does not, because site offsets cancel within each site. For the same reason it cannot detect residual reliance on sites, which remains possible, for example because our standardization is only approximately invariant, so the stress test is still needed.

## 5. Experimental setup

The experiments address the three research questions of Section 1: RQ1 on evaluation, how far internal estimates lie from the AUC_*W*_ at held-out sites; RQ2 on design, whether additional participants of the missing class reduce the reliance on sites more than additional participants of each site’s own class, and whether *L* anticipates this effect; and RQ3 on estimation, whether L3 raises AUC_*R*_ while preserving AUC_*W*_. The criteria for success were fixed in writing before the corresponding results were computed and are listed in Supplementary Section S2. Section 5.1 describes the data, Section 5.2 the construction of class-pure training sets from multi-site cohorts, Section 5.3 the methods and the three matched comparisons, and Section 5.4 the measures and the statistical analysis.

### 5.1. Datasets

Table 2 summarizes the four cohorts. Collections from the same institution were merged into one site, because they may share a scanner; only the pre-specified same-institution comparison of Section 6.4 and an ADHD-200 sensitivity analysis with separate Peking collections keep them apart. For ABIDE-I [1], we used all 1035 participants with a functional file in the Preprocessed Connectomes Project release [48], processed with CPAC, band-pass filtering and no global signal regression; the features were Fisher-*z* transformed Pearson correlations between the 200 regions of the CC200 atlas [49]. ABIDE-II [50] served as a replication with different participants, a different pipeline, DCAN with censoring at 0.2 mm framewise displacement, and a different atlas, the Gordon parcellation [51] plus subcortical regions. ADHD-200 provided a second disorder; we used its Athena release [2] with the 190 non-empty CC200 regions. The open release of the SRPBS database [3] provided two adult disorders, MDD and SZ, each compared with the healthy controls of the same sites. The SRPBS images were preprocessed with a single fixed pipeline without global signal regression, participants with excessive motion or insufficient regional coverage were excluded, and CC200 connectivity was computed on 178 regions (Supplementary Section S4).

**Table 2:** Cohorts, diagnostic comparisons and class-pure constructions; the two SRPBS comparisons share one pool of controls. *n*: participants per class in a constructed training set; *k*: class-pure sites per class; *b*: bridging participants per site; repeats: repetitions of the random construction. Participants are eligible cohort totals, including collections that contribute only controls; the mixed sites hold 440 (MDD) and 391 (SZ) of the 666 SRPBS controls.

|  | ABIDE-I | ABIDE-II | ADHD-200 | SRPBS MDD | SRPBS SZ |
|---|---|---|---|---|---|
| Disorder, age group | ASD, children and adults | ASD, children and adults | ADHD, children and adolescents | MDD, adults | SZ, adults |
| Participants (case/control) | 505/530 | 248/320 | 325/540 | 194/666 | 117/666 |
| Features (edges) | 19,900 | 61,776 | 17,955 | 15,753 | 15,753 |
| Mixed sites (test sites per repeat) | 17 (5) | 13 (4) | 5 (3) | 5 (3) | 4 (2) |
| Designs (repeats) | *n* = 40, *k* ∈ {1, 2, 4, 6}; *n* ∈ {20, 80}, *k* = 2 (50) | *n* = 20, *k* ∈ {1, 2, 4} (50) | *n* = 20, *k* = 1 (60) | *n* = 20, *k* = 1 (60) | *n* = 20, *k* = 1 (63) |
| Bridging | *b* ∈ {2, 5, 10}, *k* ∈ {2, 4} | *b* ∈ {2, 5}, *k* ∈ {2, 4} | *b* ∈ {2, 5} | *b* ∈ {2, 5} | *b* ∈ {2, 5} |
| Natural class-pure collection | n.a. | KUL_3 (cases only) | WashU (controls only) | SWA (controls only) | COI (controls only) |

### 5.2. Constructing class-pure training sets

In a collection that is class-pure by origin, the sites hold no participants of the opposite class, so there is no reverse set and no mixed design on the same sites to compare with, and the cost of class purity cannot be measured. We therefore constructed class-pure training sets from cohorts in which most sites hold both classes: the same sites supply the class-pure training data and the reverse set, and the held-out test sites also hold both classes. The natural collections serve as a check. In each repeat, some sites are held out for testing; in the ABIDE-I constructions, the five test sites were drawn from the 13 sites other than the four largest, NYU, UM, UCLA and USM, which always remained in the training pool, so that sites large enough for designs with few sites per class, such as 40 participants per site at *k* = 1, were always available. From the remaining pool, *k* sites contribute only cases and *k* other sites only controls, with *n* participants per class; this is design P. The mixed design M uses the same 2*k* sites and the same number of participants but draws both classes from every site, so that M−P is the cost of class purity. When a class total did not divide evenly across sites, we sampled up to the rounded-up quota at each site and randomly trimmed each class to its total. M therefore had *L* = 0 in ABIDE-I except at *k* = 6 (mean 0.0074); in ABIDE-II at *k* = 4, its mean *L* was 0.014, and in one of 50 repeats the trimming left one site with controls only. Bridged designs and the reverse set are defined in Section 3.1 and Fig. 1. The cross-class bridged design C0 adds *b* participants of the missing class at each bridged site; the same-class control S0 adds the same number of participants of the class that each site already contributes, so that C0−S0 compares whether the added participants fill the class missing at their site, not how many are added. A pooled logistic regression trained on a design takes the name of the design, except that the model trained on P is called B0, the pure baseline. Within a repeat, all designs share the test sites, methods on the same design use the same participants, and contrasts are paired differences.

Fig. 1e summarizes this workflow in four steps. (1) Some mixed sites of a cohort are held out as test sites, and the training sites are drawn from the remaining pool. In P, S0 and C0, each training site has a case or a control role; its participants of the opposite class do not enter training, except those recruited as bridges in C0, and the others form the reverse set. M uses the same sites without roles and has no reverse set. The test sites never enter training; only the two transductive published methods use their unlabeled features (Section 5.3). (2) The training design, P, M, S0 or C0, sets the cases and controls that each training site supplies and, through this table, the value of *L* (RQ2). (3) A classifier, here *ℓ*_2_-penalized logistic regression on the edges of the connectivity matrix (Section 5.3), is fitted to all training participants with the pooled loss or to the within-site case-control pairs with L3 (RQ3). Deep models can take its place: BrainNetCNN, which reads the connectivity matrix directly, replaced it in a robustness analysis (Section 6.7), and a frozen BrainNetCNN encoder supplied the representation for linear heads, including L3, in a deep extension that also included end-to-end and domain-adversarial models (Section 6.5, Supplementary Section S6). (4) Internal validation refits the model within the training sites, by subject-level cross-validation or LSPO, and estimates AUC_*S*_ or AUC_*B*_; the final model scores the test sites, giving AUC_*W*_ , and the reverse set, giving AUC_*R*_. The difference between an internal estimate and AUC_*W*_ is the bias examined for RQ1. Design parameters were set from the site tables before the results of the corresponding designs were computed; for SRPBS, the leave-one-site-out performance from a companion analysis of the same data was already known (Supplementary Section S2).

The natural collections test whether the effects seen in the constructed experiments also appear in data that are class-pure by origin. They were KUL_3 with 21 cases, WashU with 47 controls, and SWA and COI, the largest control-only SRPBS sites of the two comparisons, fixed in advance; Pittsburgh in ADHD-200, with 92 controls and 4 cases, was fixed in advance as a secondary, near-class-pure target. For each, we compare subject-level five-fold cross-validation with leave-one-site-out evaluation on the mixed sites plus the collection. Pittsburgh was added to the pool that already held WashU; its four cases remained in the fitting data, and its AUC compares its controls with the cases of the five mixed sites. Holding out a site can also lower the AUC of mixed-site participants, because less training data remain and sites differ, so the drop for the collection alone does not isolate class purity. We therefore report a difference in differences (DiD), which subtracts a reference: it is the drop in AUC for the collection minus that for mixed-site participants of the same class, each scored against the opposite class from the mixed sites. For KUL_3, sensitivity was the pre-specified measure, and the AUC version of the DiD is exploratory. All AUCs entering the DiD pool out-of-fold scores, and the collection also differs from the mixed sites in population, so the DiD is descriptive, not causal.

### 5.3. Methods compared

All linear models are *ℓ*_2_-penalized logistic regressions on standardized features. For the pooled models B0, M, S0 and C0, *C* ∈ {10^*−*3^, 10^*−*2^, 10^*−*1^, 1} is selected by stratified five-fold cross-validation over training participants, following common practice. L3 (Eq. 8) uses *C* ∈ {10^*−*3^, … , 10} selected as in Section 4.3; in the ABIDE-I bridged designs, the additional value *C* = 10 was selected in 6.9% of the L3 fits. L1 is logistic regression with one intercept per site, which corresponds to the site fixed effects of Proposition 3(b) and is the standard way to absorb additive site shifts; it must drop class-pure sites, whose intercepts diverge. To test whether existing remedies work without bridging, Section 6.3 evaluates methods that use only class-pure data: hyperparameter tuning by LSPO, removal of the site-mean subspace, per-site standardization, Group DRO with one group per site [13] and two one-class models; a third one-class model, which measures distances from half of the known controls at each test site, was evaluated on bridged designs only. ComBat with diagnosis protected was applied only where some training sites hold both classes, in the bridged designs and in the designs of Section 6.6, because protecting the diagnosis requires both classes at a site. We also reproduced, within three percentage points of their published ABIDE-I accuracy, two published multi-site methods: the population graph convolutional network [38] and the pipeline of Kunda et al. [18], which reduces the dependence of connectivity on site by maximum independence domain adaptation (MIDA). Both are transductive: they used test-site features during fitting, with diagnostic labels withheld. The reverse set was kept out of training and scored afterwards; the original setting, in which the unlabeled reverse set also entered the fit, is reported in Supplementary Section S3. Supplementary Table S4 summarizes the designs and methods.

We used three matched comparisons. M − P compares two sampling rules on the same training sites and total sample size: each site contributes one class or both. C0 − S0 keeps the base training set, the number of added participants of each class and the evaluation participants, and changes only the role of the sites that receive the added participants of each class: sites that lack that class in C0, sites that already contribute it in S0. In the one-way comparison, for example, both arms add the same number of controls, at the case-role sites for C0 and at the control-role sites for S0. The comparison uses the repeats in which both allocations are feasible, because S0 requires each site to supply *m* + *b* participants of its own class. L3 − C0 keeps the training and evaluation participants and changes only the training objective and its tuning.

### 5.4. Performance measures and statistical analysis

The primary measures are AUC_*W*_ and, for every design that has a reverse set, AUC_*R*_ (Table 1); each is computed within a repeat and averaged across repeats. Ranges are the 2.5th and 97.5th percentiles across repeats, not confidence intervals, because repeats share participants. The corrected resampled *t*-test [52], applied to 82 contrasts in ABIDE-I, ABIDE-II and ADHD-200 with Holm correction within six pre-specified families, served as an approximate check (Supplementary Section S7); the conclusions rest on replication across four cohorts with no shared participants, assessed separately in ABIDE-II, ADHD-200 and the two SRPBS comparisons, which share their controls.

Two secondary measures describe how the site enters the features and the scores. In ABIDE-I, with all 1035 participants at 17 sites, ABIDE-II, with 546 participants at its 13 mixed sites, and ADHD-200, with 769 participants at its five mixed sites and WashU, a multinomial logistic regression predicted the site from the features, with nested five-fold cross-validation stratified by site and five seeds, using all participants, controls only or cases only; its balanced accuracy was compared with chance, the inverse of the number of sites in the subset, and with 100 runs on permuted site labels that reuse the penalty selected most often on the real labels, an approximate permutation reference. For a model trained in ABIDE-I, the same-diagnosis site AUC is the AUC with which its score separates unused participants of one diagnosis at case-role sites from those at control-role sites; it was computed for each diagnosis with at least five unused participants at the sites of each role and averaged over the diagnoses available. A value above 0.5 means higher scores at case-role sites, and a value near 0.5 means little systematic ordering of scores by training-site role within a diagnosis; it does not show that the score is independent of the site.

## 6. Results

Unless otherwise specified, results are means over 50 ABIDE-I repeats with the CC200 atlas, with percentile ranges in brackets and, for paired differences, the number of repeats with the expected sign; cross-cohort comparisons name the cohort and number of repeats. For the constructed designs, evaluation protocols are assessed against AUC_*W*_ on independent held-out sites; for the natural collections, we report a descriptive contrast between two evaluation protocols. Supplementary Table S3 lists 68 pre-specified criteria or groups of criteria with their outcomes: 42 were met, 17 were not, 4 were met in part, 4 could not be assessed and 1 was descriptive.

Section 6.1 shows the cost of class-pure training and the site shortcut it induces, and Section 6.2 answers RQ1. Section 6.3 shows that, without bridging, none of the existing methods we evaluated removed the shortcut while preserving discrimination, which motivates bridging; Sections 6.4 and 6.5 answer RQ2 and RQ3. Section 6.6 extends the analysis to sites that hold both classes in unequal proportions, and Section 6.7 reports replications in other cohorts and disorders.

### 6.1. Effect of class purity on generalization and site reliance

The mixed design M, with the same sites and number of participants as P, is the reference for the cost of class purity, M − P. For AUC_*W*_ , cases and controls were compared within each of the same five held-out sites, and the five AUCs were averaged with equal weight; for AUC_*R*_, the scored participants were those held back at the training sites of P whose diagnosis was opposite to the role of their site. With one site per class, P reached AUC_*W*_ = 0.578, compared with 0.636 for M (Fig. 2a). The AUC_*R*_ of P was 0.03, a near-complete inversion of the case-control ranking in the reverse set (Fig. 2b).

**Figure 2:**
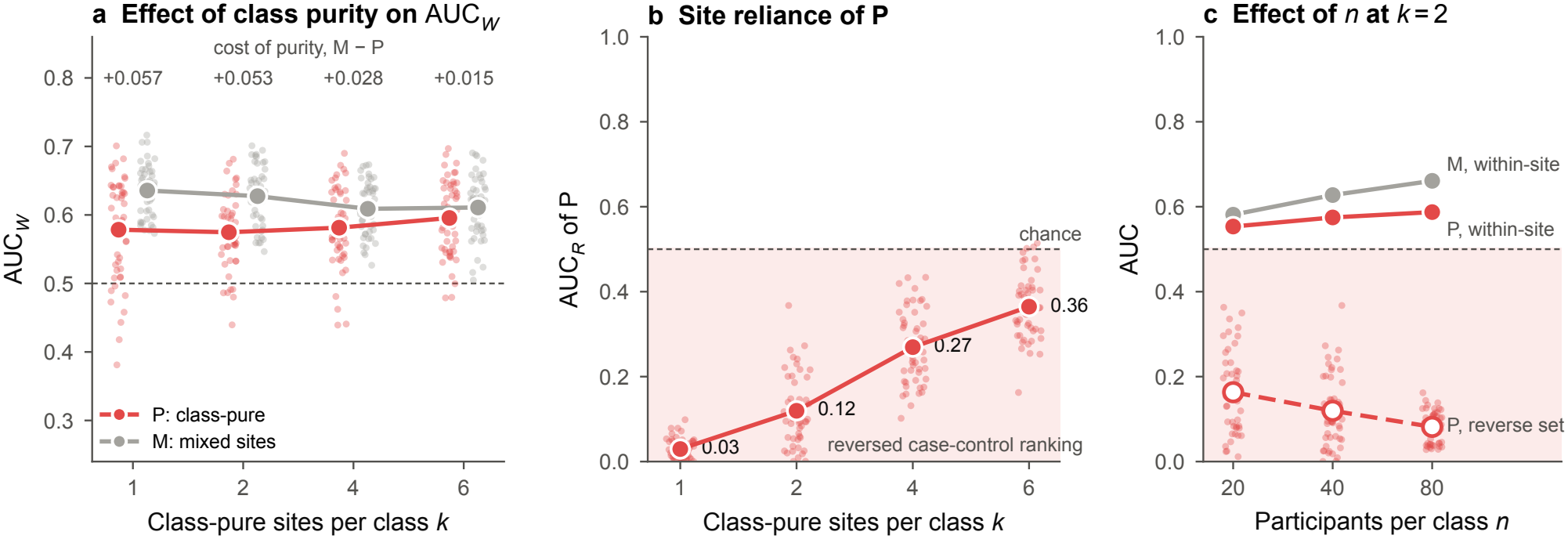
Class-pure training across site counts and sample sizes (ABIDE-I, CC200). (a) AUC_*W*_ on held-out test sites for the class-pure design P (red) and the mixed design M (grey), trained on the same sites with *n* = 40 participants per class in total; M draws both classes from the same 2*k* sites, so that a larger *k* spreads the participants over more and smaller sites; numbers at the top are the mean cost M*−*P. (b) AUC_*R*_ of P; values in the shaded region below chance indicate an inverted case-control ranking in the reverse set. (c) At *k* = 2, additional participants per class raise the AUC_*W*_ of M more than that of P and lower the AUC_*R*_ of P (hollow markers, dashed line); at *n* = 80 all repeats use the four largest sites. Small dots are single repeats (50 per condition), large markers are means.

With 40 participants per class, increasing *k* from 1 to 6 raised the mean AUC_*R*_ of P from 0.03 to 0.36, higher at *k* = 6 in all 50 repeats, consistent with the site term 2Σ_*u*_*/k* of Proposition 1(b); the mean remained below 0.5. The cost M−P narrowed from 0.057 to 0.015: P gained 0.017 in mean AUC_*W*_ , with increases in 25 of 50 repeats, and M lost 0.025, with decreases in 36 repeats. A post hoc check of the sampled sites showed that, at *k* = 1, both training sites came from the four largest sites, because only these could supply 40 participants of one class; at *k* = 6, all 12 training-pool sites contributed, and the four largest accounted for 33% of the participants of M. These comparisons vary the number of training sites, their composition and the number of participants per site together, and they do not identify the cause of the decrease of M.

Additional participants per site yielded little improvement for P. At *k* = 2, increasing *n* from 20 to 80 raised the mean AUC_*W*_ by 0.034 for P (30 of 50 repeats) and by 0.080 for M (45 of 50), and the mean AUC_*R*_ of P fell from 0.16 to 0.08 (36 of 50; Fig. 2c), consistent with Proposition 1(b), under which more participants per site reduce the noise term but not the site term. At *n* = 80, all repeats used the four largest sites, which accounted for 35% of the training participants at *n* = 20. P and M were matched on training sites within each setting of *n*; across settings, the eligible training sites and the participants forming the reverse set changed. Class-pure training thus cost AUC_*W*_ relative to mixed training and induced a site shortcut, which more sites per class weakened but more participants per site did not.

The shortcut is possible because the site is readily identifiable from the connectivity features: in ABIDE-I, ABIDE-II and ADHD-200, a classifier identified the site with a balanced accuracy of 0.72 to 0.92, against a chance level of at most 0.17 (Fig. 3a), and it identified the site far above chance also among controls only or cases only, with balanced accuracies of 0.55 to 0.91 and 0.49 to 0.90. The scores of the class-pure model show that it used this information. Within one diagnosis, its score separated participants of case-role sites from those of control-role sites with an AUC of 0.92 at *k* = 2 and 0.81 at *k* = 4 (Fig. 3b). In a post hoc description of individual scores at *k* = 2, it ranked the controls held back at case-role sites above the cases at new sites, with median ranks of 0.74 and 0.52 on a scale from the most control-like to the most case-like participant, and the cases held back at control-role sites below the controls at new sites, with 0.24 and 0.43 (Fig. 3c). The typical control at a case-role site was thus ranked as more case-like than the typical case at a new site.

**Figure 3:**
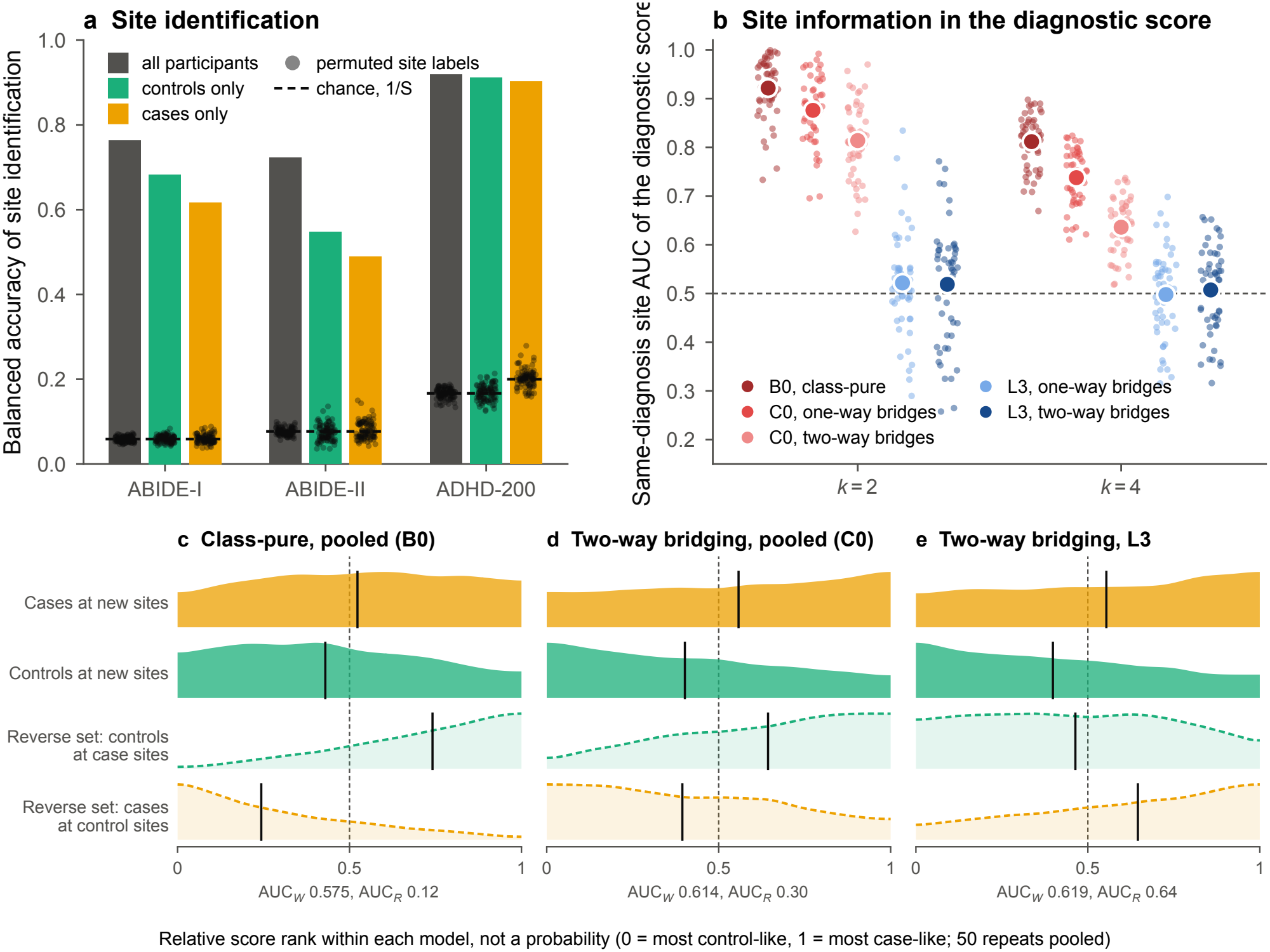
Sites are identifiable from connectivity, and the score of a model trained on class-pure sites orders participants by site. (a) Balanced accuracy of a multinomial logistic regression that predicts the site from the connectivity features, using all participants (grey), controls only (aqua) or cases only (gold); black dots are 100 runs with permuted site labels, and dashed lines mark chance, 1*/S* for the *S* sites of a subset. (b) Same-diagnosis site AUC: within one diagnosis, the AUC with which the diagnostic score separates participants from case sites and from control sites; 0.5 means no systematic ordering by training-site role. Red: pooled models; blue: L3 (*b* = 5); each dot is one repeat, averaged over its evaluable diagnoses (Section 5.4). (c–e) Score ranks at *k* = 2 under the class-pure model and, with two-way bridging and *b* = 5, under the pooled model and under L3. Within each repeat, scores were converted to ranks from 0, most control-like, to 1, most case-like, and pooled over 50 repeats. Filled densities: participants at held-out test sites; dashed densities: the reverse set; black ticks mark medians. Panels b–e: ABIDE-I, CC200.

### 6.2. Bias of internal AUC estimates relative to held-out sites (RQ1)

We compared the two internal estimates of the AUC_*W*_ of P, subject-level cross-validation and LSPO, with the value reached on held-out sites. At two sites per class, subject-level cross-validation estimated an AUC of 0.94 for models whose AUC_*W*_ on held-out sites was 0.575; the estimate exceeded AUC_*W*_ in all 50 repeats, with a mean difference of 0.365. The mean difference decreased with *k* but remained 0.19 at *k* = 6 (Fig. 4a–c): the internal estimate fell from 0.940 to 0.785, while AUC_*W*_ changed little, consistent with the weaker shortcut at larger *k* (Fig. 2b). The mean signed error of LSPO was −0.05 at *k* = 2 and below 0.01 in magnitude at *k* = 4 and 6, and its mean absolute error was less than half that of subject-level cross-validation at each tested *k*. At *k* = 2, each LSPO fold trains on one site per class instead of two and evaluates cross-site pairs (Section 4.1); both may contribute to the negative error, although the theory does not fix its sign for a refitted model. The mean absolute error of LSPO nevertheless ranged from 0.09 to 0.16, and across repeats neither estimate correlated with the held-out value by more than 0.41; LSPO thus removed most of the average bias, which fell from +0.365 to −0.05 at *k* = 2, but provides only a coarse estimate for a single study.

**Figure 4:**
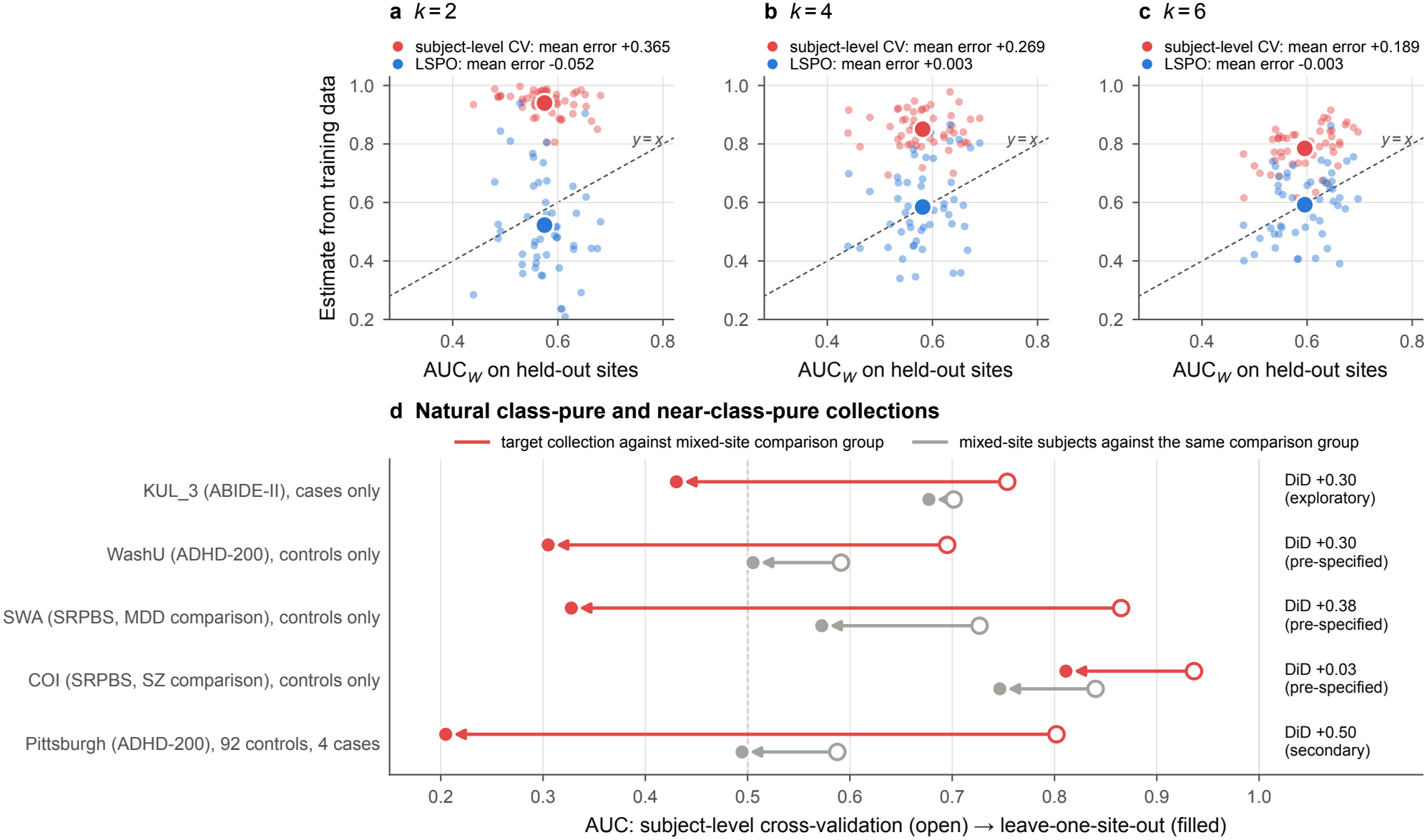
Internal AUC estimates and performance after site holdout. (a–c) Estimates of the AUC_*W*_ of P from the training data against the value reached on held-out test sites (ABIDE-I, CC200, *n* = 40): subject-level five-fold cross-validation (red) and LSPO (blue). Dots are single repeats (50 per panel), large markers are means, the dashed line is *y* = *x*, and the mean signed error is given above each panel. (d) Natural class-pure and near-class-pure collections: AUC computed from pooled out-of-fold scores under subject-level cross-validation (open marker) and leave-one-site-out evaluation (filled marker) for the collection (red) and for mixed-site participants of the same class (grey); DiD is the drop of the collection minus the drop of the mixed-site reference group, not an overestimate of the collection’s own AUC. KUL_3 (ABIDE-II) contains only cases; WashU (ADHD-200), SWA and COI (SRPBS, in the MDD and SZ comparisons, respectively) contain only controls; Pittsburgh (ADHD-200, secondary) contains 92 controls and 4 cases.

The natural collections were analyzed with pooled out-of-fold scores, so their AUCs are not within-site AUCs. When the site of a collection was held out, its additional drop in AUC relative to the mixed-site reference group was 0.30 [0.24, 0.35] for the case-only KUL_3 (exploratory), 0.30 [0.28, 0.34] for WashU and 0.38 [0.37, 0.40] for SWA (Fig. 4d; Table 3); the AUC of KUL_3, for example, fell from 0.754 to 0.430, and that of its reference group from 0.701 to 0.677. The mixed-site reference groups also lost 0.02 to 0.15 when their site was held out; the DiD subtracts this observed drop. The ranges describe variation over repeated subject-level fold assignments with the leave-one-site-out split fixed, not over samples of sites. Pittsburgh, a near-class-pure collection of 92 controls and 4 cases analyzed as a secondary target, showed an additional drop of 0.50 [0.48, 0.52]. For COI the additional drop was only 0.03 [0.02, 0.05], because its controls remained well separated from the SZ patients after their site was held out, with an AUC of 0.81; Supplementary Section S4 reports further sites. Thus, as in the constructed designs, subject-level cross-validation favored three of the four collections that are class-pure by origin: holding out the site lowered their AUC by 0.30 to 0.38 more than that of the mixed-site reference group.

**Table 3:**
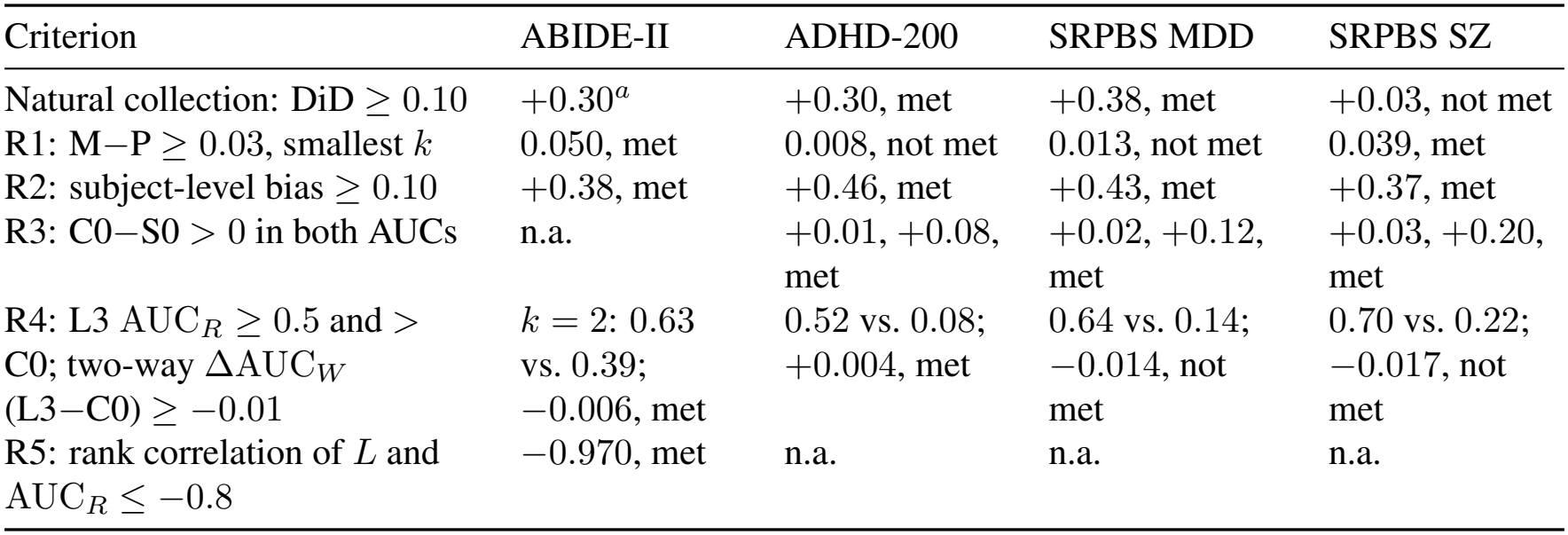
Pre-specified replication criteria, with selected components of each criterion; Supplementary Table S3 lists the complete conditions. Values are means over repeats; R3 gives the differences in AUC_*W*_ and AUC_*R*_. n.a.: not assessable, because only one site per class could be constructed or fewer than 20 repeats were feasible (ABIDE-II R3: 17 and 4 repeats at *k* = 2 and 4); for cohorts with one site per class, only the components at *k* = 1 were assessable. ^*a*^Exploratory AUC version of a pre-specified analysis whose endpoint was the sensitivity for cases (Supplementary Section S2).

| Criterion | ABIDE-II | ADHD-200 | SRPBS MDD | SRPBS SZ |
|---|---|---|---|---|
| Natural collection: DiD ≥ 0.10 | +0.30<sup>*a*</sup> | +0.30, met | +0.38, met | +0.03, not met |
| R1: M−P ≥ 0.03, smallest *k* | 0.050, met | 0.008, not met | 0.013, not met | 0.039, met |
| R2: subject-level bias ≥ 0.10 | +0.38, met | +0.46, met | +0.43, met | +0.37, met |
| R3: C0−S0 > 0 in both AUCs | n.a. | +0.01, +0.08, met | +0.02, +0.12, met | +0.03, +0.20, met |
| R4: L3 AUC<sub>*R*</sub> ≥ 0.5 and > C0; two-way ΔAUC<sub>*W*</sub> (L3−C0) ≥ −0.01 | *k* = 2: 0.63 vs. 0.39; −0.006, met | 0.52 vs. 0.08; +0.004, met | 0.64 vs. 0.14; −0.014, not met | 0.70 vs. 0.22; −0.017, not met |
| R5: rank correlation of *L* and AUC<sub>*R*</sub> ≤ −0.8 | −0.970, met | n.a. | n.a. | n.a. |

### 6.3. Shortcut mitigation without within-site class overlap

We next asked whether methods proposed to reduce site effects help when only class-pure data are available. None of the methods we evaluated both reduced the ordering by site role and preserved discrimination at new sites, in line with Proposition 1(a), by which class-pure data cannot separate the diagnosis from unrestricted site effects. Tuning by LSPO, projecting out the site-mean subspace and Group DRO with one group per site changed mean AUC_*R*_ by less than 0.005 in absolute terms relative to their baselines (Fig. 5). Group DRO left the weights of the sites nearly uniform, because the shortcut had already driven the training loss of every site far below that of a constant score (Supplementary Fig. S1). Per-site standardization and two one-class models, a Mahalanobis distance and a one-class support vector machine, avoided a low AUC_*R*_ only by losing discrimination, with AUC_*W*_ of 0.50 to 0.55; a third one-class model, which measured distances from local reference controls, reached an AUC_*R*_ of only 0.18 to 0.31 in the bridged designs (Supplementary Section S3). Both published methods used unlabeled test-site features during fitting (Section 5.3). With the reverse set kept out of training, the population graph network [38], whose graph links participants of the same site, reached an AUC_*R*_ of 0.02 at *k* = 2. Subject-level cross-validation estimated its AUC at 1.00, compared with 0.56 on held-out sites. The MIDA pipeline [18] reached an AUC_*W*_ of only 0.52 at *k* = 2 and 0.53 at *k* = 4, compared with 0.61 with mixed training sites (Fig. 6), and its subject-level cross-validation estimate at *k* = 2, 0.35, lay below its AUC_*W*_ , so the direction of the internal error depends on the method. Without an assumption on the site effects, separating the diagnosis from the site requires some sites that hold both classes (Proposition 1(a)); bridging creates such sites, and Section 6.4 tests whether they improve both endpoints.

**Figure 5:**
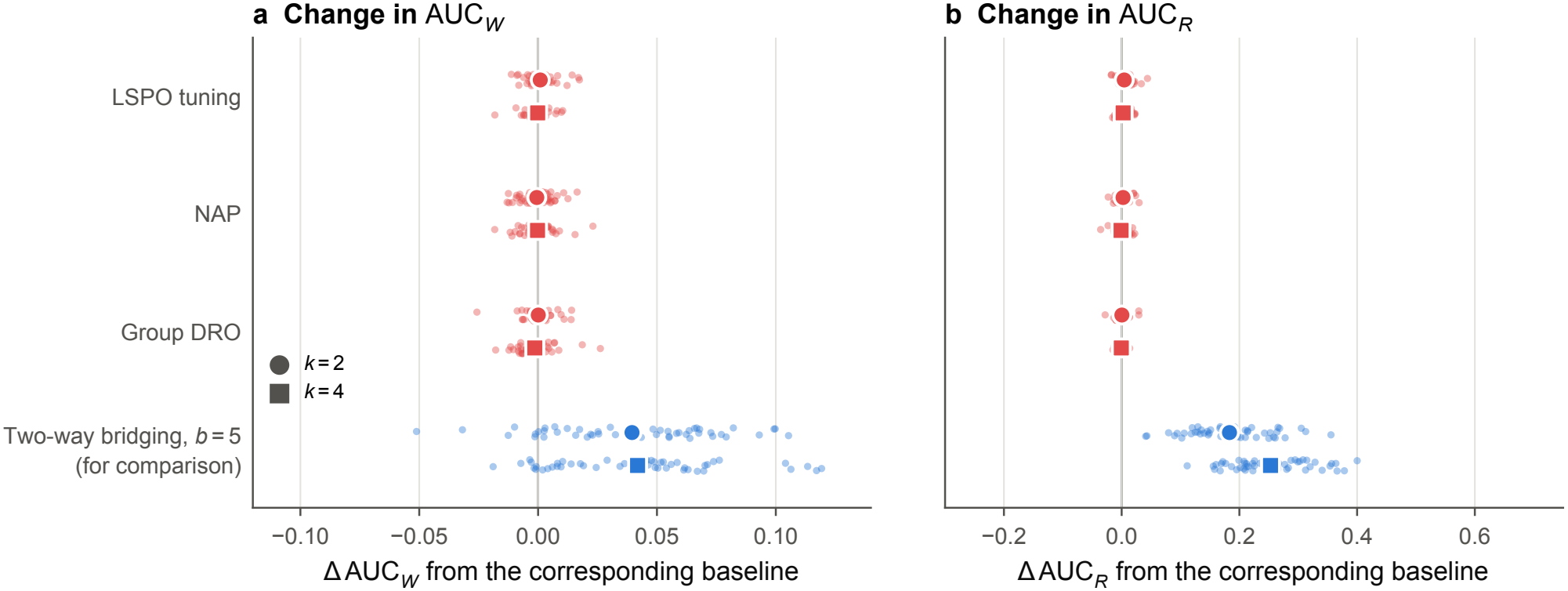
The evaluated methods that use only class-pure data leave the shortcut in place (ABIDE-I, CC200, *n* = 40). (a, b) Paired differences from the class-pure baseline B0 in AUC_*W*_ and AUC_*R*_ for tuning by LSPO, projection of the site-mean subspace (NAP) and Group DRO with one group per site, at *k* = 2 (circles) and *k* = 4 (squares). Group DRO is compared with ERM trained by the same gradient optimizer, and two-way bridging with *b* = 5 (blue) is shown for scale. Per-site standardization is omitted because all of its AUCs equal 0.500. Dots are single repeats (50 per condition), large markers are means.

**Figure 6:**
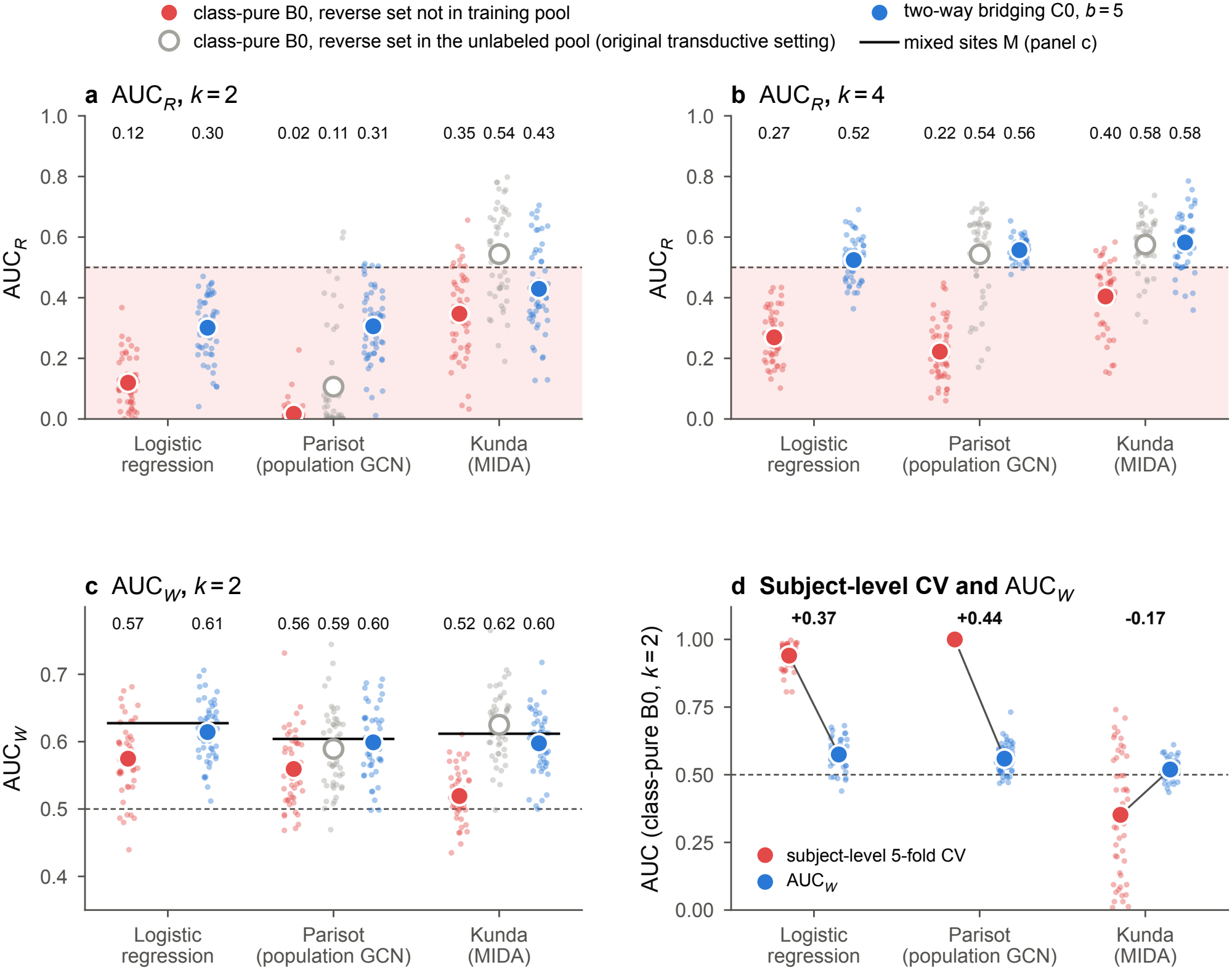
Two published multi-site methods on class-pure training data (ABIDE-I, *n* = 40; population graph network with the Harvard-Oxford atlas, MIDA pipeline and logistic regression with CC200). Red: class-pure design B0 with the reverse set kept out of training, as in a real class-pure collection. Grey, hollow: B0 in the original transductive setting, in which the reverse set entered training without labels. Blue: two-way bridging C0 with *b* = 5. (a, b) AUC_*R*_ at *k* = 2 and *k* = 4; the shaded region lies below chance. (c) AUC_*W*_ at *k* = 2; black lines mark the same method trained on mixed sites (M). (d) Subject-level five-fold cross-validation of B0 at *k* = 2 (red) against the AUC_*W*_ (blue); bold numbers are the mean differences. Logistic regression is inductive. Numbers above the dots are means; dots are single repeats (50).

### 6.4. Cross-class bridging and the design coefficient (RQ2)

If a few participants can be added, where should they be recruited? For the same number of additions, recruiting them at sites that lack their class was better on average in all eight configurations, which combine *k* ∈ {2, 4}, *b* ∈ {2, 5} and one-way or two-way bridging, and designs with a larger design coefficient, computed before training, retained more of the shortcut. We compared two ways of adding the same number of participants of each class: at sites that lacked that class (cross-class bridging, C0) or at sites that already contributed it (same-class additions, S0). Across the four configurations with five additional participants per augmented site, the paired differences favored C0 by 0.015 to 0.044 in AUC_*W*_ and by 0.10 to 0.29 in AUC_*R*_, in the 15 to 35 repeats in which both designs were feasible (Fig. 7a,b); feasibility was limited because S0 requires each site to supply *m* + *b* participants of its own class. With two additional participants per site, the differences had the same sign but were smaller (0.008 to 0.020 and 0.04 to 0.12; 27 to 50 repeats). Across the eight configurations, the gain in AUC_*R*_ rose with the relative reduction in *L* that cross-class bridges achieve and same-class additions do not, 1 − *L*_C0_*/L*_pure_, which ranged from 0.17 for one-way bridging with *b* = 2 at *k* = 2 to 0.89 for two-way bridging with *b* = 5 at *k* = 4, with a rank correlation of 0.99 (post hoc observation). Relative to the class-pure baseline, two-way bridging with *b* = 5 at *k* = 2 raised AUC_*W*_ from 0.575 to 0.614 and AUC_*R*_ from 0.12 to 0.30, lowered the same-diagnosis site AUC from 0.92 to 0.81, and moved the median ranks of the reverse-set controls and cases from 0.74 and 0.24 to 0.64 and 0.39 (Fig. 3b,d).

**Figure 7:**
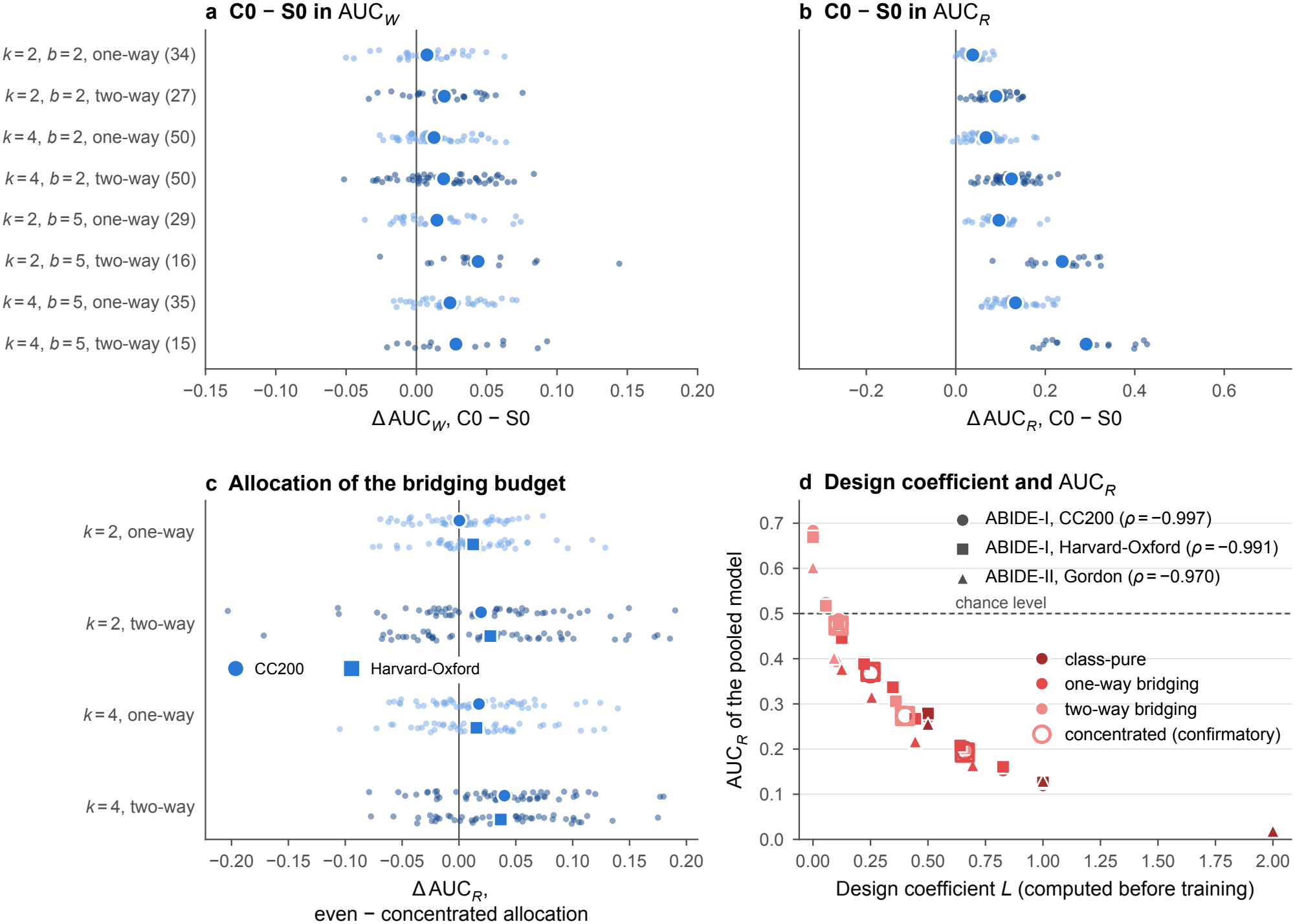
Cross-class bridging, allocation and the design coefficient (ABIDE-I; panel d also ABIDE-II). (a, b) Paired differences C0 *−* S0 between the pooled model with cross-class bridges (C0) and with as many added participants of each site’s own class (S0); positive values favor C0; numbers in brackets give the repeats in which both designs were feasible. (c) AUC_*R*_ of C0 at *b* = 5 with the budget spread evenly minus concentrated on half of the sites, computed on the same reverse-set participants for both allocations; circles CC200, squares Harvard-Oxford, light blue one-way and dark blue two-way bridging. (d) *L* against the mean AUC_*R*_ of the pooled model (B0 for class-pure cells, C0 for bridged cells) in every design cell; shade encodes the design, marker shape the cohort and atlas, hollow markers the concentrated cells; the ABIDE-I association is exploratory and the ABIDE-II cells were not inspected before the criterion was fixed. Dots: single repeats; large markers: means (cell means in d).

Across the 18 ABIDE-I designs tested with each atlas, two class-pure designs of B0 and 16 bridged designs of C0, higher values of *L*, computed before training, were associated with a lower AUC_*R*_ on the reverse set of each design (Fig. 7d), with rank correlations of −0.997 (CC200) and −0.991 (Harvard-Oxford). Most of these cells had been inspected before Proposition 2 was written, so this association is exploratory; two comparisons were pre-specified. With the total bridging budget fixed, spreading it evenly over sites, as Corollary 1 prescribes, gave a higher AUC_*R*_ on a reverse set common to both allocations than concentrating it on half of the sites, by 0.040 (CC200) and 0.037 (Harvard-Oxford) at *k* = 4 with two-way bridging (Fig. 7c). In the other three planned configurations, which were outside the pre-specified criterion, even allocation lowered *L* by only 0.02 to 0.04, against 0.056 for two-way bridging at *k* = 4, and raised AUC_*R*_ by 0.000 to 0.028. Across 11 design cells in ABIDE-II, which had not been inspected, the rank correlation was −0.970. Cross-class bridging thus reduced the reliance on sites more than same-class additions, and *L*, computed from the table of participants alone, ranked the designs by the shortcut they retained.

The choice of collections also matters when cases and controls must be collected separately. Three ABIDE-I institutions, LEUVEN, UCLA and UM, each contributed two collections, which the other analyses merge into one site (Section 5.1). In a pre-specified comparison, one collection of each institution supplied only cases and the other only controls, with 13 participants per collection. Compared with as many participants from three case-only and three control-only sites at other institutions, this design raised the AUC_*R*_ from 0.20 to 0.55, higher in all 50 repeats, and the AUC_*W*_ from 0.57 to 0.64, 0.02 below a design in which both collections held both classes (Supplementary Fig. S2). With correlated site effects, the site variance of Proposition 2 gains cross terms *c*_*s*_*c*_*t*_ Cov(*u*_*s*_, *u*_*t*_); along a scoring direction, such a term is negative when two collections enter with opposite classes and their site shifts along that direction are positively correlated, as a shared scanner may make them (Section 4.2). The two designs also differed in institutions and reverse-set participants, so the comparison does not isolate the role of the shared scanner. Consistent with these cross terms, the pair of collections that was easiest to tell apart had the lowest AUC_*R*_ of the three institutions.

ComBat applied to the bridged training sets matched the AUC_*W*_ of C0 to within 0.01; its AUC_*R*_ is not interpreted, because ComBat did not pass a pre-specified check on simulated data without a diagnostic effect (Supplementary Section S7).

### 6.5. Within-site estimation under bridged designs (RQ3)

Bridging reduced the shortcut of the pooled model but did not remove it: with two bridging participants per bridged site, the AUC_*R*_ of C0 stayed between 0.15 and 0.38 in the four ABIDE-I configurations. Proposition 3 suggests a second use of the same bridges. Each bridging participant forms case-control pairs with the participants of the other class at its site, and the site shift cancels within these pairs; L3 trains only on them. We therefore compared L3 with C0 on the same bridged participants. Because two models can rank participants at a held-out site equally well while relying on the site to different degrees, we report both endpoints of L3 − C0 (Fig. 8). Across the 12 bridged cells of ABIDE-I, the AUC_*R*_ of L3 lay between 0.59 and 0.67, even with two bridging participants per bridged site. The AUC_*R*_ of C0 ranged from 0.15 to 0.68 and was close to 0.5 only where bridging participants made up one third of each site’s training sample (*k* = 2, *b* = 10 and *k* = 4, *b* = 5, two-way; 0.49 and 0.52; Fig. 9). L3 had the higher AUC_*R*_ in all 50 repeats of 11 cells; in the twelfth (*k* = 4, *b* = 10, two-way) the design was balanced (*L* = 0) and the two models performed similarly. With two-way bridging at *k* = 2 and *b* = 5, L3 placed the reverse-set controls and cases at median ranks of 0.46 and 0.65, in the same order as participants at new sites, and in the four cells with *b* = 5 its mean same-diagnosis site AUC was 0.50 to 0.52 (Fig. 3b,e). With two-way bridging, the AUC_*W*_ of L3 differed from that of C0 by −0.003 to +0.009; with two one-way bridges at *k* = 2, which provide within-site pairs at only half of the training sites, it was 0.029 lower.

**Figure 8:**
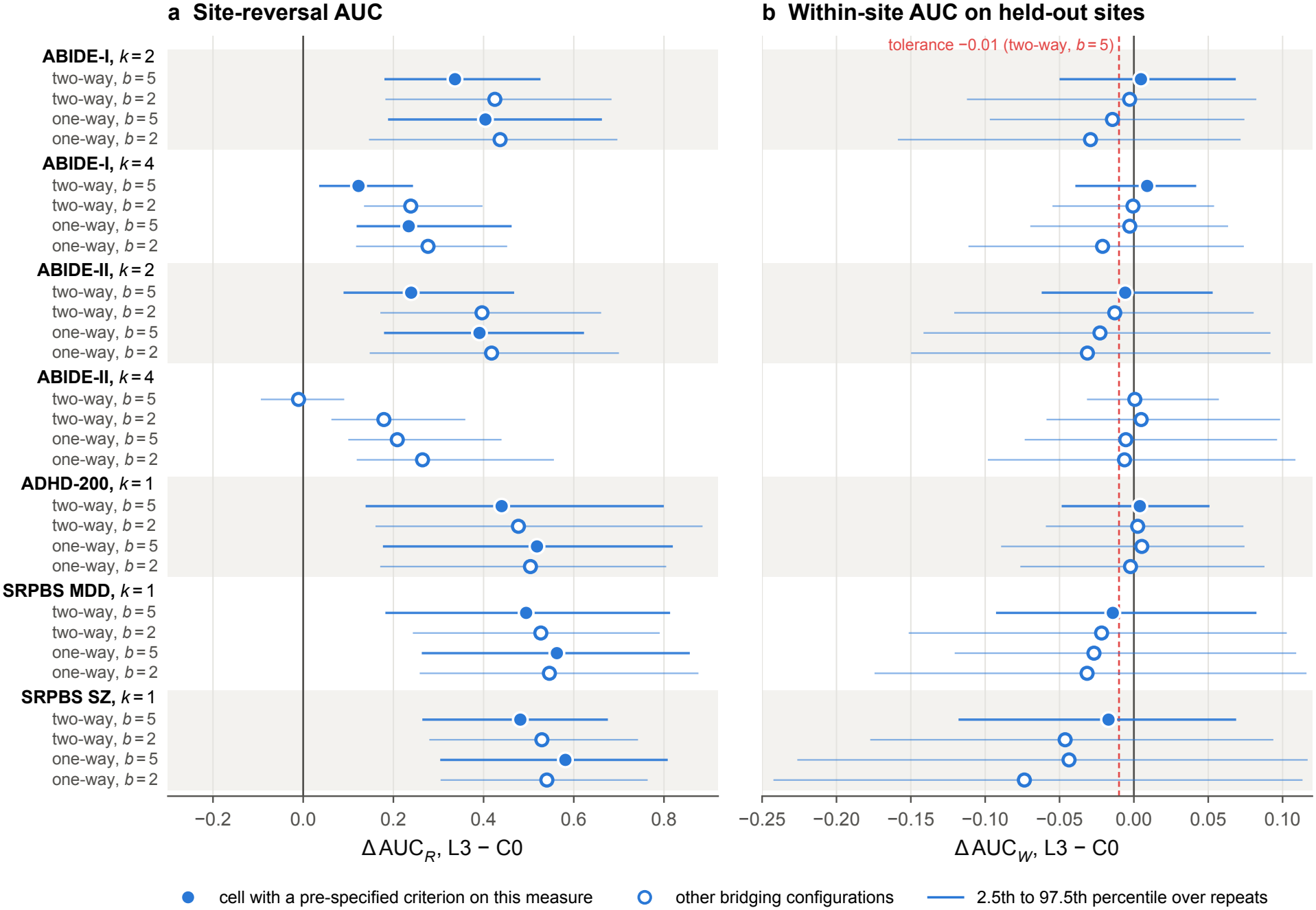
Within-site training compared with pooled training on the same bridged participants, in all five cohort-disorder comparisons. (a) Difference in AUC_*R*_ and (b) difference in AUC_*W*_ on held-out sites, L3 *−* C0, computed within each repeat; positive values favor L3. Filled markers: cells with a pre-specified criterion on the measure shown, which covers both bridging directions with *b* = 5 in (a) and two-way bridging with *b* = 5 in (b), for ABIDE-II only at *k* = 2; hollow markers: other configurations. Markers are means and lines the 2.5th to 97.5th percentiles over repeats (50 for ABIDE-I and ABIDE-II, 60 for ADHD-200 and SRPBS MDD, 63 for SRPBS SZ). The dashed line in (b) is the tolerance of *−*0.01 for the filled markers. ABIDE-I with CC200; the two SRPBS comparisons share one pool of controls.

**Figure 9:**
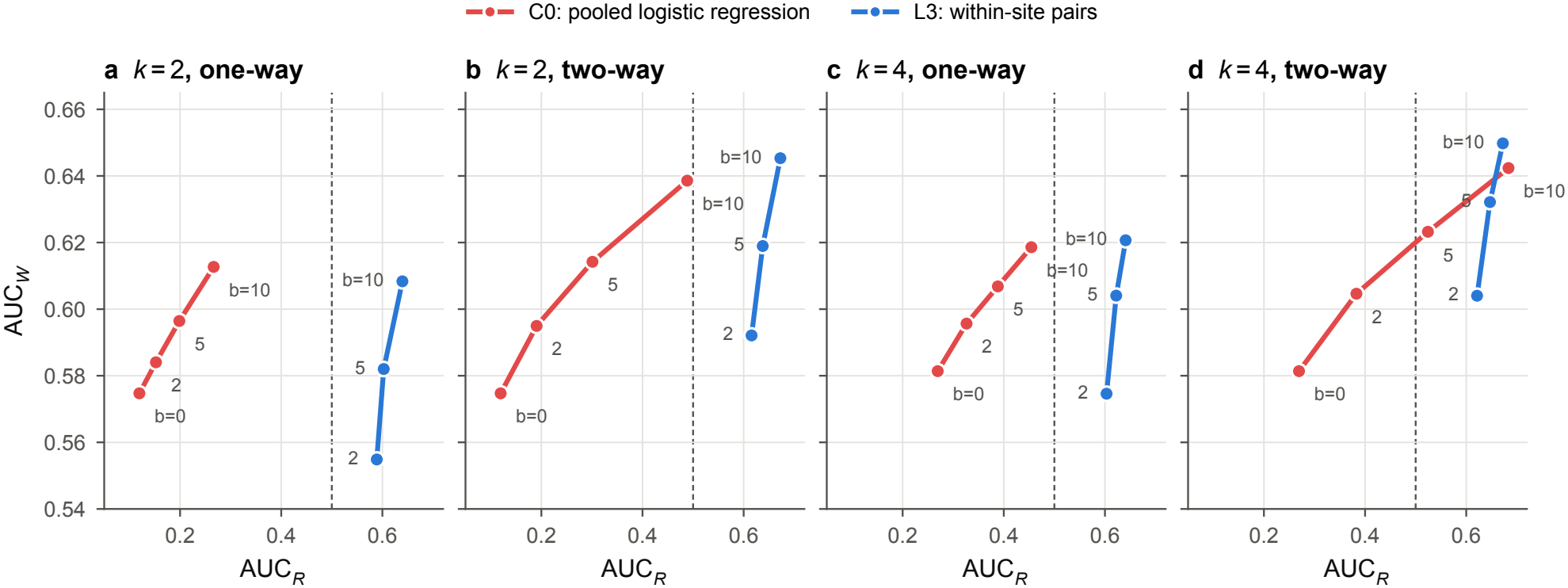
The within-site estimator keeps the AUC_*R*_ above chance from the smallest number of bridges, whereas the pooled model approaches chance only as *L* falls. AUC_*W*_ against AUC_*R*_ as bridges are added (ABIDE-I, CC200; means over 50 repeats), for (a–d) the four combinations of *k* and bridging direction. Each point is one number of bridges per site *b*; *b* = 0 is the class-pure baseline, for which L3 is undefined. Red: pooled model C0; blue: within-site estimator L3.

Across all five cohort-disorder comparisons, L3 raised AUC_*R*_ relative to C0 in every configuration of Fig. 8 except ABIDE-II at *k* = 4 with five two-way bridges, a balanced design (*L* = 0; difference −0.010). Because the AUC_*R*_ of L3 varied little, its gain mirrored how much of the shortcut C0 retained. In a post hoc analysis of the eight configurations shown for each ABIDE cohort, the gain increased with *L*, with rank correlations of 0.99 in ABIDE-I and 0.97 in ABIDE-II; among the ABIDE-I configurations shown, it was smallest at *k* = 4 with five two-way bridges (*L* = 0.056; +0.12). The cost of L3 in AUC_*W*_ stayed within the tolerance in the pre-specified comparisons of ABIDE-I, ABIDE-II and ADHD-200 and was largest when few sites supplied within-site pairs and few bridges were available, reaching 0.074 in SRPBS SZ with two one-way bridges per site. In every configuration, the 2.5th to 97.5th percentile range of the difference in AUC_*W*_ included zero (Fig. 8b), so these costs are shifts of the mean rather than losses in every repeat. On the same bridged data, training within sites thus removed most of the shortcut that pooled training kept, at a cost in AUC_*W*_ that grew as within-site pairs became scarce.

A further analysis asked where this protection comes from. At *k* = 2 with five one-way bridges per augmented site, adding the pooled loss to L3 with a weight of 0.1 lowered the mean AUC_*R*_ from 0.60 to 0.33, so the objective matters. The tuning criterion matters as well. Across the four configurations with *b* = 5, tuning this weight by 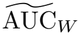 chose the pure within-site objective in 83 of 200 selections (Supplementary Fig. S3) and gave a mean AUC_*R*_ 0.146 higher than tuning by subject-level AUC on the same fits, yet it stayed below L3 by 0.05 to 0.18, more than the pre-specified 0.02, in all four configurations. The protection therefore comes from the within-site objective: when the pooled loss enters the objective, tuning by within-site pairs limits the loss of protection but does not replace the pure within-site objective.

Deep models showed the same contrast between the two objectives (Supplementary Section S6). They used the BrainNetCNN backbone of the robustness analysis in Section 6.7, in the four cells with *b* = 5. Averaged over these cells, a linear L3 head on a frozen self-supervised encoder reached an AUC_*R*_ of 0.59, against 0.43 for a logistic head on the same embedding and at most 0.39 for end-to-end deep models, although its advantage over the logistic head fell below the pre-specified 0.10 in one cell, at 0.07. This pre-specified comparison used 50 repeats per cell, except 40 in the *k* = 2 two-way cell, whose first 10 repeats had served as a pilot. A domain-adversarial network, which trains the encoder to defeat a site discriminator [16], reached an AUC_*R*_ of only 0.22 to 0.49. On the same pool of training and external participants, a linear probe identified the site from its representation with a mean accuracy of 0.69 to 0.91 across the four cells, against 0.42 to 0.48 from that of ERM, with a chance level of 0.08; the adversarial encoder had used this external pool and its site labels during training, whereas the ERM encoder had used only the labeled training participants, so the difference cannot be attributed to the adversarial objective alone. All deep models had a lower AUC_*W*_ than the linear models, 0.55 to 0.58 against 0.58 to 0.63.

### 6.6. Unequal case fractions across sites with both classes present

We then asked whether a shortcut also arises when every site holds both classes in unequal proportions. Six training sites of 20 participants each had case fractions of 0.5 + *δ* or 0.5 − *δ* (three sites each) at six pre-specified levels of *δ*, with fixed size and overall class balance, so that *L/L*_pure_ = (2*δ*)^2^ (Fig. 10; Supplementary Section S5). This experiment used its own splits: the six training sites were drawn among sites with at least 20 participants of each class, and the other 11 sites served as test sites, so that, unlike in Section 6.1, the four largest sites could be test sites. Site roles were assigned before *δ* was varied; at balance they were nominal, so the same held-back participants served as the reverse set at every *δ*, whereas the mixed reference M of Fig. 1d has no roles.

**Figure 10:**
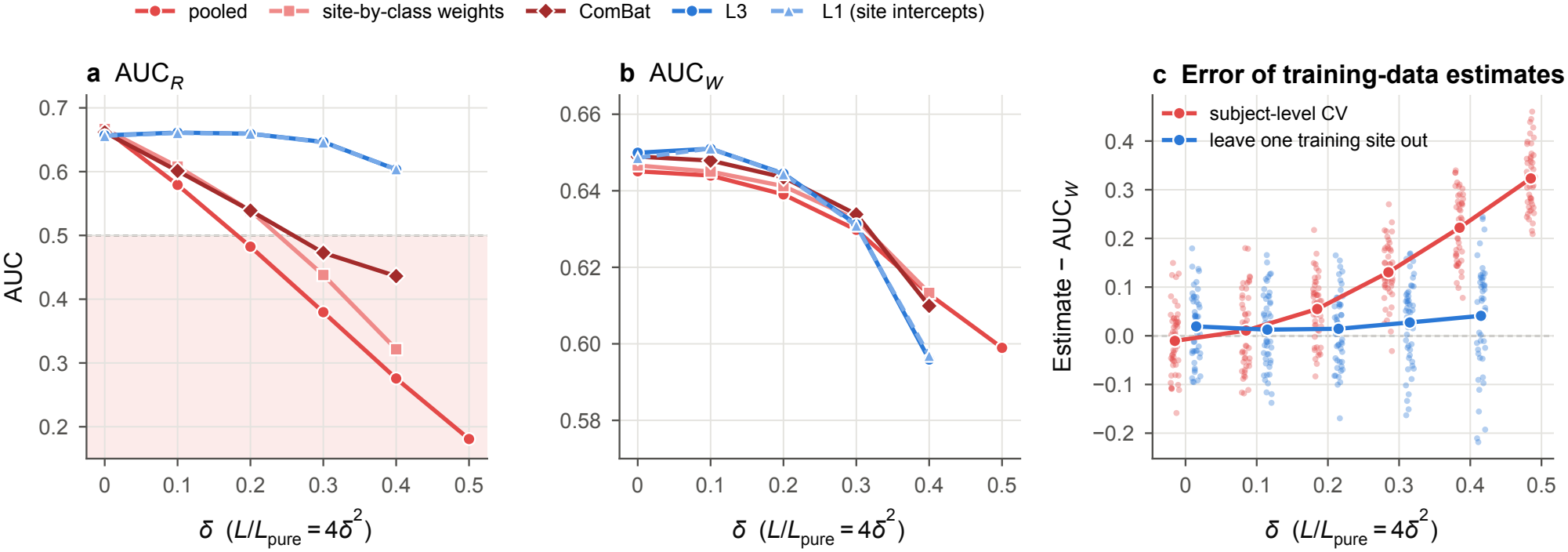
Unequal case fractions across sites with both classes present (ABIDE-I, CC200). Six training sites with 20 participants each; at 3 case-leaning sites a fraction 0.5 + *δ* are cases, at 3 control-leaning sites the same fraction are controls, so that *L/L*_pure_ = (2*δ*)^2^ and *δ* = 0.5 is design P. (a) AUC_*R*_ on held-back participants at the training sites whose class is opposite to the role of their site, defined also at *δ* = 0, and (b) AUC_*W*_ averaged over the 11 held-out sites, for the pooled model, the pooled model with site-by-class weights, ComBat with diagnosis protected before the pooled model, L3, and logistic regression with one intercept per site (L1, dashed; its means are close to those of L3); at *δ* = 0.5, only the pooled model among the methods shown is defined. (c) Error of two estimates of the AUC_*W*_ of the pooled model from its training data; leaving one training site out is undefined at *δ* = 0.5. Lines join means over 50 repeats; dots in (c) are single repeats.

The AUC_*R*_ of the pooled model fell from 0.67 for balanced sites to 0.48 at *L/L*_pure_ = 0.16 and 0.28 at 0.64, below its balanced value in all 50 repeats at every nonzero level. At the same settings, subject-level cross-validation overestimated the AUC_*W*_ of the pooled model by 0.06 and 0.22 on average, whereas leaving one training site out had mean signed errors of +0.01 and +0.04 and mean absolute errors of 0.06 and 0.10.

Reweighting did not remove the shortcut: with site-by-class weights, most of the decrease in AUC_*R*_ remained, with 0.32 at *L/L*_pure_ = 0.64 against 0.28 for the pooled model. ComBat reached 0.44 at this level; we report this value descriptively, because the same implementation had failed a null check in the bridged designs (Section 6.4). L3 kept AUC_*R*_ between 0.60 and 0.66, at an AUC_*W*_ 0.001 to 0.007 higher than the pooled model up to *L/L*_pure_ = 0.36 and 0.017 lower at 0.64, where each minority cell holds two participants; L1 performed similarly to L3. At *δ* = 0.4, all five methods had a lower mean AUC_*W*_ than at balance (Fig. 10b). For the pooled model, this decrease accompanied the growing shortcut; for L1 and L3, which use only within-site contrasts, the effective within-site sample size *H* fell from 30 at *δ* = 0 to 10.8 at *δ* = 0.4, which nearly triples the variance Σ_*ε*_*/H* of the within-site mean contrast (Proposition 3(b)). Unequal case fractions thus produced a shortcut even when every site held both classes.

### 6.7. Replication across cohorts and disorders

Three variants of the ABIDE-I analysis tested whether the main results depended on analysis choices: the 873 participants passing all quality ratings, the Harvard-Oxford atlas instead of CC200, and BrainNetCNN [53] instead of logistic regression. The pre-specified criteria for the cost of purity, the bias of subject-level cross-validation and the cross-class effect of bridging were met in all three (Supplementary Section S7). The weakest support came from BrainNetCNN: its cost of purity at *k* = 1 (0.032) was close to the pre-specified threshold of 0.03, and its bridging comparison rested on five feasible repeats.

Table 3 lists the pre-specified criteria in the four replication data sets; Supplementary Fig. S4 shows the distributions for ABIDE-II and ADHD-200, and Supplementary Section S4 those for SRPBS. Subject-level cross-validation overestimated the AUC_*W*_ of the class-pure model by 0.37 to 0.46 in all four replication comparisons; cross-class bridges outperformed same-class additions in the three comparisons with enough paired repeats to assess this, all but ABIDE-II; and in the pre-specified two-way comparison with five bridges per site, L3 kept AUC_*R*_ above 0.5 and above that of C0 in all four (Fig. 8). The purity-cost criterion was met in ABIDE-II and SRPBS SZ, whose full-pool AUC_*W*_ was 0.68 and 0.75, and not in ADHD-200 and SRPBS MDD, with 0.51 and 0.58. In these two comparisons the classes were hard to separate even with mixed training on the full pool, so class purity had little discrimination to remove; Section 8 discusses this post hoc observation. In both SRPBS comparisons, the decrease in AUC_*W*_ of L3 with five two-way bridges exceeded the tolerance of 0.01 (0.014 and 0.017), whereas in ADHD-200, where the same design also gave within-site pairs at only two sites, AUC_*W*_ rose by 0.004; the number of sites with pairs therefore does not explain the difference. The overestimate by subject-level cross-validation, the advantage of cross-class bridges and the higher AUC_*R*_ of L3 thus held in every assessable data set, whereas the cost of purity and the AUC_*W*_ cost of L3 varied between cohorts.

## 7. Implications for study design, evaluation and training

Based on these findings, Table 4 summarizes recommendations for three common data scenarios. The recommendations follow from the three components of Section 4 and depend on how much within-site overlap a study has or can obtain. While a study is being planned, the table of participants per site and diagnosis can still be chosen, so the design coefficient can be lowered before any data are collected; bridging participants also provide within-site pairs for L3 and, if cases at control-role sites and controls at case-role sites are held back, a reverse set. When every training site is class-pure and no participants can be added, the diagnostic effect cannot be separated from unrestricted site effects (Proposition 1(a)); recruiting bridging participants moves such a study into the third scenario. When at least one training site holds both diagnoses, whether through bridging or through unequal recruitment, within-site training can use these sites.

**Table 4:** Recommendations for multi-site data with class-pure sites. In every scenario, report the table of participants by site and diagnosis and the AUC_*W*_ at held-out sites that hold both diagnoses. When participants of the opposite diagnosis were held back, report AUC_*R*_ and, for the diagnoses with enough unused participants at the sites of both roles, the same-diagnosis site AUC.

| Scenario | Recommendation |
|---|---|
| Planning a new multi-site study | • Set aside the evaluation participants, then compute *L* from the planned training participants per site and diagnosis and prefer the smallest feasible *L* (Sections 3.3 and 6.4).<br>• Recruit participants of the missing diagnosis at every class-pure site, using the site’s usual recruitment and acquisition procedures. In a symmetric design, spreading the bridges evenly over sites minimizes *L* if they do not outnumber the original training participants; otherwise, compare feasible allocations by *L* (Section 4.2).<br>• If cases and controls must come from separate collections, pair a case collection with a control collection within each participating institution, which raised AUC<sub>*W*</sub> and AUC<sub>*R*</sub> in three ABIDE-I institutions; whether a shared scanner contributes was not tested (Sections 4.2 and 6.4).<br>• Hold back cases at control-role sites and controls at case-role sites as a reverse set for AUC<sub>*R*</sub> (Section 4.1).<br>• Once the data are collected, follow the second scenario if every training site is class-pure and the third otherwise. |
| Existing data in which every training site is class-pure | • Do not report subject-level cross-validation as performance at new sites; with one or two sites per class, it overestimated AUC<sub>*W*</sub> by 0.37 to 0.46 on average in our five comparisons (Sections 6.2 and 6.7).<br>• Evaluate on held-out sites, preferably independent mixed sites; leave-site-pair-out needs two or more sites per diagnosis and is imprecise for a single study (Sections 4.1 and 6.2).<br>• State that these data cannot separate the diagnosis from site effects without an assumption: under the additive model, the pooled mean difference is unbiased if case and control sites have equal expected site effects, which the data cannot test. None of the methods tested here removed the shortcut while keeping discrimination; per-site standardization reduced all AUCs to 0.50 (Section 6.3).<br>• If more data can be collected, recruit bridging participants at the class-pure sites, which moves the study into the third scenario (Section 6.4), or add sites; at fixed *k*, additional participants of the same class at the same sites leave the site term of Proposition 1(b) unchanged (Section 6.1). |
| At least one training site holds both diagnoses, through bridging or unequal recruitment | • Report *L* and evaluate on held-out sites. Train with L3, which fits one classifier to case-control pairs formed within sites, and report pooled training as a reference; reweighting by site and class did not remove the shortcut. Every training fold must keep within-site pairs for fitting and tuning.<br>• L3 kept the mean AUC<sub>*R*</sub> above 0.5 in every bridged design and lowered the mean AUC<sub>*W*</sub> relative to pooled training by at most 0.017 with five two-way bridges per site; the largest cost, 0.074 with two one-way bridges in SRPBS SZ, should be weighed when within-site pairs are few (Sections 6.5 and 6.6). |

## 8. Discussion and limitations

This section discusses why the two primary measures diverge, what within-site training costs and which explanations of the unmet criteria the data rule out, and how the results relate to prior work, and then states the limitations.

The two primary measures answer different questions. As Section 3.5 shows for linear scorers, AUC_*W*_ compares a case and a control from the same held-out site, so any offset that a model adds to all participants of a site cancels. By contrast, AUC_*R*_ pairs a case from a control-role site with a control from a case-role site, so a score component learned from the association between site and diagnosis lowers the score of the case relative to that of the control. Two models can therefore have nearly the same AUC_*W*_ and very different AUC_*R*_: in ABIDE-I at *k* = 2 with five two-way bridges per site, C0 and L3 reached an AUC_*W*_ of 0.614 and 0.619 but an AUC_*R*_ of 0.30 and 0.64. Within-site pairs also carry no information about site-specific score offsets, so within-site AUC alone cannot establish whether a common decision threshold transfers across sites.

Within-site training reduced AUC_*W*_ when within-site contrasts were scarce (Section 6.5); the effective sample size *H* of Proposition 3 is then small, and the gain in AUC_*R*_ should be weighed against this cost. Logistic regression with site intercepts (L1) closely matched L3 wherever both were run in ABIDE-I: their mean absolute per-repeat difference in AUC_*W*_ was 0.003 to 0.004 with two-way bridging, within the pre-specified 0.005, and 0.006 in an exploratory precursor on mixed data, and their means differed by less than 0.002 under partial confounding. The evidence therefore supports estimating the diagnostic direction from within-site contrasts rather than one particular loss. In both SRPBS comparisons, where only two sites contributed within-site pairs, L3 missed the tolerance for AUC_*W*_ ; in a post hoc comparison, ADHD-200, with the same design, did not, so the scarcity of pairs does not by itself explain these two unmet criteria. The two replication comparisons that did not meet the purity-cost criterion, ADHD-200 and SRPBS MDD, also had the lowest full-pool within-site AUCs; this post hoc observation does not separate diagnostic signal strength from other cohort differences.

The reversal on the reverse set reproduces across many sites the failure that Parker and Leek observed for genomic predictors trained on two batches that each held one outcome [21], and in both autism cohorts the design coefficient, computed before training, ranked the designs by the size of this reversal. A test set that balances the nuisance variables brings a model that relies on them to chance, as for a hip fracture model [30]; the reverse set reverses the association instead, so a model that ranks mainly by site falls below chance, as the class-pure model did in ABIDE-I at *k* = 1 with a mean AUC_*R*_ of 0.03. Section 2.2 distinguishes bridging participants from bridge samples and traveling subjects; the results add that, used for within-site training, a few bridging participants per site suffice to keep AUC_*R*_ above 0.5: with two bridging participants per bridged site, L3 reached a mean AUC_*R*_ of 0.59 to 0.62 in the four ABIDE-I configurations, against 0.15 to 0.38 for C0, at a cost in AUC_*W*_ of at most 0.029. Batch correction that protects the group variable can distort group differences when groups are unevenly distributed across batches [33]; in the partial-confounding experiment, ComBat with diagnosis protected did not remove the shortcut: at *L/L*_pure_ = 0.64, the pooled model reached an AUC_*R*_ of 0.44 after ComBat, against 0.66 at balance, 0.28 without ComBat and 0.60 for L3; we report the ComBat values only descriptively (Section 6.6).

The main limitation is that the class-pure sites were constructed by assigning roles to sites that hold both classes, whereas real clinical and control collections may also differ in recruitment, age or motion. Differences that shift the mean site effect of case sites relative to control sites violate (A1^*′*^), and the pooled contrast then carries the bias ∑_*s*_ *c*_*s*_ E[*u*_*s*_] in addition to its site variance (Section 3.4). The within-site contrast requires only (A0) and remains unbiased under such shifts, provided that the bridging participants at each site resemble its original participants in everything except diagnosis; bridging participants recruited prospectively at clinical sites were not tested. Differences that make the case-control difference vary by site, such as medication or illness duration of the cases, or a diagnostic effect that changes with age at sites with different age ranges, form a site-by-diagnosis interaction that violates (A0) and that neither bridging nor within-site training addresses; the theory also assumes linear scores. In ABIDE-I, the held-out sites were drawn from the 13 sites other than the four largest, which always remained in the training pool. The advantage of collecting both classes at one institution rests on three ABIDE-I institutions, and whether a shared scanner explains it was not tested. In the deep extension, L3 was a linear head on a frozen encoder; it raised the mean AUC_*R*_ above that of a logistic head on the same embedding in all four cells, by 0.07 to 0.24, but all deep models had a lower AUC_*W*_ than the linear models.

## 9. Conclusions

This study treated site-diagnosis association in multi-site neuroimaging as a problem of study design, evaluation and training objective rather than of model architecture. When each training site contributes one class, the training data cannot separate the diagnosis from unrestricted site effects (Proposition 1(a)). On the reverse set, where each diagnosis runs counter to the role of its training site, the pooled model then ranked cases below controls, with a mean site-reversal AUC of 0.03 at one site per class in ABIDE-I. With both classes at every ABIDE-I training site, it still did so once the case fractions of case-leaning and control-leaning sites reached 0.7 and 0.3; at 0.9 and 0.1 its mean site-reversal AUC was 0.28, whereas its mean within-site AUC at held-out sites was 0.61 and did not reveal the reversal. For evaluation, with one or two class-pure sites per class, subject-level cross-validation overestimated the within-site AUC at held-out sites by 0.37 to 0.46 on average and cannot be read as performance at new sites. Leave-site-pair-out, which compares cases and controls from different held-out sites, had a mean bias of −0.05 at two sites per class in ABIDE-I, against +0.37 for subject-level cross-validation, but its mean absolute error of 0.16 in ABIDE-I and 0.19 in ABIDE-II leaves it imprecise for a single study. For design, cross-class bridges raised both mean AUCs more than as many same-class additions in all eight ABIDE-I configurations and in the three replication comparisons with enough paired repeats. The design coefficient, available before recruitment, ranked the designs by the shortcut they retained, with rank correlations of −0.997 in an exploratory analysis of ABIDE-I and −0.970 in a pre-specified test in ABIDE-II. When the classes must be collected separately, drawing the case and control collections from the same institution, as at three ABIDE-I institutions, raised the mean site-reversal AUC from 0.20 to 0.55 and the mean within-site AUC from 0.57 to 0.64, relative to drawing them from different institutions. For training, using only within-site contrasts on the same bridged data kept the mean site-reversal AUC above 0.5 in all 32 bridged configurations of the five cohort-disorder comparisons and lowered the mean within-site AUC relative to pooled training by at most 0.017 with five two-way bridges per site.

The main strength of the work is that each component acts on a part of the study that researchers control. The design coefficient can be computed from the planned site-by-class table before recruitment begins. Bridging participants can be used with any classifier and the within-site objective with any model that has a trainable score; the objective needs case-control pairs only during training and scores each participant individually at deployment. Evaluation on held-out sites requires no change to the model. The components were tested against 68 pre-specified criteria or groups of criteria in four cohorts covering four disorders, and all outcomes are reported, including the 17 criteria that were not met and the 4 that could not be assessed. The main weaknesses are that the effects of bridging and within-site training were established only in constructed designs, that the theory covers additive site effects and linear scores, and that within-site training lowered the mean within-site AUC relative to pooled training when within-site pairs were scarce, by up to 0.074 in SRPBS schizophrenia with two one-way bridges per site.

For researchers who pool clinical data, Table 4 summarizes the recommended practice; in particular, a site that can recruit only a few additional participants should recruit them from the missing class rather than from the class it already contributes. For spurious correlations without bias-conflicting samples in machine learning, the results point to a data-level remedy: collecting a few such samples by design, such as bridging participants whose diagnosis conflicts with the role of their site, and training on the contrasts they create. Future work should recruit bridging participants prospectively at class-pure clinical sites, extend the theory to site-by-diagnosis interactions and non-linear scores, develop site-level calibration for within-site models, and test within-site objectives in EEG, structural MRI and end-to-end deep models.

## CRediT authorship contribution statement

**Jincheng Hu:** Conceptualization, Methodology, Software, Formal analysis, Investigation, Visualization, Writing – original draft. **Ping Xie:** Conceptualization, Funding acquisition, Supervision, Writing – review & editing. **Jiaxin Li, Sha Wang and Mengchen Liu:** Data curation, Visualization, Writing – review & editing. **Guoqian Jiang:** Conceptualization, Formal analysis, Supervision, Writing – review & editing.

## Data availability and ethics

ABIDE-I, ABIDE-II, ADHD-200 and the open release of SRPBS are public, de-identified data; each contributing site obtained ethics approval and informed consent, so this secondary analysis required no further approval. The SRPBS repository terms forbid redistribution of participant-level derivatives. Code and site-level summary tables: https://github.com/123jc-hu/class-pure-sites.

## Declaration of generative AI and AI-assisted technologies in the manuscript preparation process

During the preparation of this work the authors used Claude (Anthropic) to improve the language and readability of the manuscript. After using this tool, the authors reviewed and edited the content as needed and take full responsibility for the content of the published article.

## Acknowledgements

This work was supported by the National Natural Science Foundation of China (62471429). Data used in the preparation of this work were obtained from the DecNef Project Brain Data Repository (https://bicr-resource.atr.jp/srpbsopen/), collected as part of the Japanese Strategic Research Program for the Promotion of Brain Science (SRPBS) supported by the Japanese Advanced Research and Development Programs for Medical Innovation (AMED).

## Supplementary Material

Section, figure and table numbers without the prefix S refer to the main text. References are listed after the main text.

### S1. Proofs

Throughout, the model is Eq. (1); the counts *a*_*s*_, *t*_*s*_ are fixed or independent of *u* and *ε*, with *N*_*A*_, *N*_*T*_ *>* 0. The *ε*_*i*_ are i.i.d. with mean 0 and covariance Σ_*ε*_ and independent of the *u*_*s*_. Δ is a mean difference, not a causal effect. The AUC of a score *f* is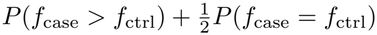, so a constant score has AUC 0.5.

#### S1.1. Proposition 1

*Part (a)*. At a class-pure site *s* every participant has *y*_*i*_ = *γ*_*s*_. Under the second parameter value an observation has mean *µ* + (Δ + *δ*)*γ*_*s*_ + (*u*_*s*_ − *δγ*_*s*_) = *µ* + Δ*γ*_*s*_ + *u*_*s*_, the same as under the first. Labels and the law of *ε* are unchanged, so the training data have the same distribution under both values, and so does any estimator *T*. With *Z* = *T* − Δ,

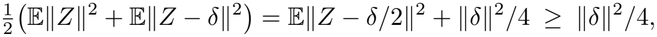

and the larger of the two risks is at least their average.

*Part (b)*. Let 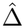 be the mean of the *k* case-site means minus the mean of the *k* control-site means, each site holding *m* participants. Substituting Eq. (1),

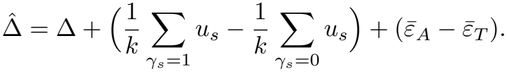

The common mean *m*_*u*_ cancels in the bracket, so (A1^*′*^) suffices for unbiasedness. Under (A1) the bracket has covariance (2*/k*)Σ_*u*_ and the noise term (2*/*(*km*))Σ_*ε*_; the two are independent. The statement concerns the mean contrast, not the AUC of a particular classifier.

#### S1.2. Proposition 2

Under (A0), 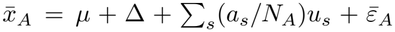 and 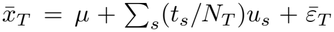; subtracting gives the decomposition. Since ∑_*s*_ *c*_*s*_ = 1 − 1 = 0, the mean *m*_*u*_ cancels, and the contrast is unbiased under (A1^*′*^). Independent sites contribute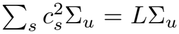, and cases and controls are disjoint, which gives the noise term. If site effects are correlated or heteroscedastic, the site term is ∑_*s,r*_ *c*_*s*_*c*_*r*_ Cov(*u*_*s*_, *u*_*r*_); if (A1^*′*^) fails, a bias ∑_*s*_ *c*_*s*_E*u*_*s*_ appears.

*L* = 0 if and only if *c*_*s*_ = 0 for every site, that is, *a*_*s*_*/N*_*A*_ = *t*_*s*_*/N*_*T*_ , which for a non-empty site means that its case fraction equals *N*_*A*_*/*(*N*_*A*_ + *N*_*T*_).

For the symmetric designs, each class occupies *k* originally pure sites with *m* participants. With two-way bridging, *N*_*A*_ = *N*_*T*_ = *k*(*m* + *b*), and *c*_*s*_ = ±(*m* − *b*)*/*(*k*(*m* + *b*)) on case and control sites. With one-way bridging, *N*_*A*_ = *km* and *N*_*T*_ = *k*(*m* + *b*), and *c*_*s*_ = ±*m/*(*k*(*m* + *b*)). The class-pure design is *b* = 0. Squaring and summing over 2*k* sites gives Eq. (7). In all three designs *c*_*s*_ = +*α* at the sites that contribute mainly cases and −*α* at the others, with 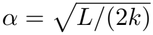, provided that *b* ≤ *m* in the two-way design; for *b > m* the signs swap.

#### S1.3. Corollary 1

Add *b*_*j*_ ≥ 0 controls to case site *j* and *d*_*j*_ ≥ 0 cases to control site *j*, with *U* = ∑_*j*_ *b*_*j*_, *V* = ∑_*j*_ *d*_*j*_ and *B* = *U* + *V*. The statements are for real-valued allocations. With integer allocations, rounding the even split need not minimize *L*: with two sites per side, two participants per site and six bridges, splitting the budget 3:3 between the sides, with one and two bridges at the two sites of each side, gives *L* = 2*/*49, whereas a 2:4 split, with one bridge at each site of one side and two at each site of the other, gives *L* = 1*/*36. Feasible integer tables should therefore be compared directly by *L*.

*Part (i)*. For fixed *U* and *V* the totals *N*_*A*_ = *km* + *V* and *N*_*T*_ = *km* + *U* are fixed, and

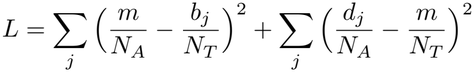

is a separable, strictly convex function of the *b*_*j*_ and of the *d*_*j*_, each set under one linear constraint. The minimum is at equal allocation. With integer counts and *k* not dividing *U* , the most even integer allocation is optimal by the same separable convexity.

*Part (ii)*. Write *u* = *U/k, v* = *V/k, t* = *B/k* and *p* = *uv*. With equal allocation within each side, a case site has 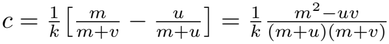 and a control site the negative, so

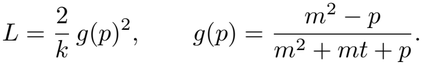

Here *g*^*′*^(*p*) = −(2*m*^2^ + *mt*)*/*(*m*^2^ + *mt* + *p*)^2^ *<* 0. If *B* ≤ 2*km*, then *t* ≤ 2*m* and *p* ≤ *t*^2^*/*4 ≤ *m*^2^, so *g* ≥ 0 and *g*^2^ decreases in *p*; *p* is largest at *u* = *v*. The condition cannot be dropped: for *k* = 1, *m* = 2, *B* = 5, the split (*u, v*) = (4, 1) gives *uv* = *m*^2^ and *L* = 0, the even split gives *L* = 0.0247, and the best near-even integer split (3, 2) gives *L* = 0.02. All experimental cells have *b* ≤ *m* and hence *B* ≤ 2*km*.

#### S1.4. Proposition 3

##### Part (a)

For a case *a* and a control *t* at the same site, *x*_*a*_ − *x*_*t*_ = Δ + *ε*_*a*_ − *ε*_*t*_ under (A0). A deterministic procedure whose input is only the set of these differences, with a fixed penalty and tuning rule, receives the same input after any change of the site shifts *u*_*s*_.

##### Part (b)

Assume *H >* 0, that is, at least one training site holds both classes. For a scalar feature, regress *x* on *y* and one indicator per site. By the Frisch–Waugh–Lovell theorem the slope is 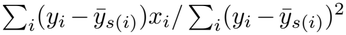. At site *s*, 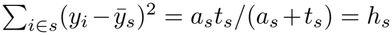 and 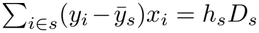, which gives 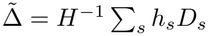. A class-pure site contributes nothing to either sum, and its *D*_*s*_ is not defined, so sums involving *D*_*s*_ run over mixed sites (*a*_*s*_*t*_*s*_ *>* 0). At each mixed site *D*_*s*_ has covariance (1*/a*_*s*_ + 1*/t*_*s*_)Σ_*ε*_ = Σ_*ε*_*/h*_*s*_, and the *D*_*s*_ are independent, so 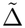 is unbiased with covariance Σ_*ε*_*/H*. If *H* = 0 the slope is not defined.

L3 and the exact conditional logistic likelihood are different objectives. For a site with one case and two controls, with score differences *d*_1_ and *d*_2_, the negative conditional log likelihood contributes 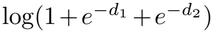 and L3 contributes 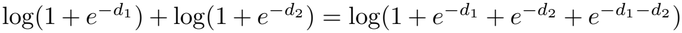; the two coincide only for strata with one case and one control.

#### S1.5. Score gaps of linear scorers

Section 3.5 summarizes the following result, which was derived after the experiments.

##### Proposition S1

(Leakage in score gaps). *Fix a symmetric Q* ⪰ 0 *and consider the pooled linear scorer* 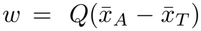 *and the within-site scorer*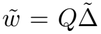. *Score a new case from training site s and a new control from training site r, and let* Γ *be the score gap (case minus control). Under (A0) and (A1), with new participants whose residuals are independent of the training sample given the shared site effects: (a) for the pooled scorer*, E Γ = Δ^⊤^*Q*Δ + (*c*_*s*_ − *c*_*r*_) tr(*Q*Σ_*u*_); *(b) in the symmetric designs, with b* ≤ *m under two-way bridging, a reverse-set pair has*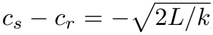, *so* 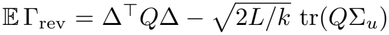, *whereas a pair from P*_*S*_ *has* 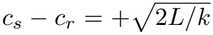; *(c) for a same-site pair (s* = *r) the pooled scorer has* E Γ = Δ^⊤^*Q*Δ; *(d) if H >* 0, *for the within-site scorer*, E Γ = Δ^⊤^*Q*Δ *for every pair. Parts (a)–(c) also hold for class-pure designs*.

*Proof*. Assume (A0) and (A1). New participants share the site effect *u*_*s*_ of their site with the training participants of that site; their residuals *ε* are independent of the training sample. By Proposition 2, *w* = *Q*Δ + *Q* ∑_*q*_ *c*_*q*_(*u*_*q*_ − *m*_*u*_) + *Qē* with 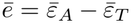, where ∑_*q*_ *c*_*q*_ = 0 allows centring. A new case from site *s* and a new control from site *r* give *x*_case_ − *x*_ctrl_ = Δ + (*u*_*s*_ − *m*_*u*_) − (*u*_*r*_ − *m*_*u*_) + *ε*_case_ − *ε*_ctrl_. Taking the expectation of Γ = *w*^⊤^(*x*_case_ − *x*_ctrl_), all cross terms vanish by independence except Δ^⊤^*Q*Δ and

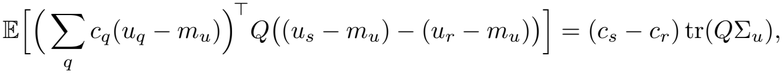

which proves (a). Part (b) uses 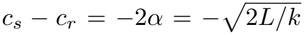 for a case from a control site and a control from a case site, and *c*_*s*_ − *c*_*r*_ = +2*α* for a pair from P_*S*_; in the two-way design this requires *b* ≤ *m*. Part (c) is *s* = *r*. For (d), 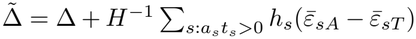 contains no site term, so only Δ^⊤^*Q*Δ remains. The proposition concerns the mean score gap of linear scorers with a fixed *Q*; equal mean gaps do not imply equal AUCs, and it says nothing about the AUC of regularized logistic regression or about how its penalty is selected.

#### S1.6. Within-site and between-site targets

Section 4.1 uses the following result.

##### Proposition S2

(Two targets). *Assume (A0) and (A1) with Gaussian u and ε, and let the site effects of new sites be independent draws from the common distribution of site effects. For a fixed w with w*^⊤^Δ *>* 0 *and w*^⊤^Σ_*ε*_*w >* 0,

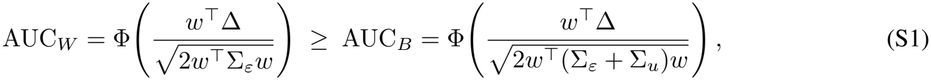

*where* AUC_*W*_ *ranks a case and a control from the same new site and* AUC_*B*_ *a case and a control drawn from two independent new sites. Both are population probabilities for participants and sites drawn independently from the model; the AUCs computed on a finite test sample estimate them*.

*Proof*. For a case and a control from the same new site, the score difference is Gaussian with mean *w*^⊤^Δ and variance 2*w*^⊤^Σ_*ε*_*w*, because the site effect cancels; for two independent new sites, whose site effects have the same mean, the mean is again *w*^⊤^Δ and the variance is 2*w*^⊤^(Σ_*ε*_ + Σ_*u*_)*w*. Ties have probability zero, so each AUC equals Φ of the mean divided by the standard deviation. If *w*^⊤^Δ *>* 0, the larger variance gives the smaller AUC.

#### S1.7. Site-invariant representations under class-pure training

Suppose every training site is class-pure, *Y* = *γ*(*S*), and a representation *Z* satisfies *P* (*Z* ∈ *A* | *S* = *s*) = *R*(*A*) for all sites *s* and measurable sets *A*. Then 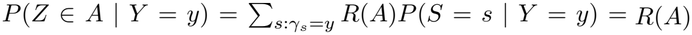, so *Z* is independent of *Y* , and any score computed from *Z* alone has AUC 0.5 on the training distribution. The argument needs exact marginal invariance, class-pure sites only, and scores that use *Z* only; training with a finite adversarial weight guarantees none of these. This result is a special case of the conflict between marginal alignment and label shift [19].

#### S1.8. Monte Carlo check

Table S1 compares the formulas with simulations on synthetic data (*d* = 3, seed 0).

**Table S1:**
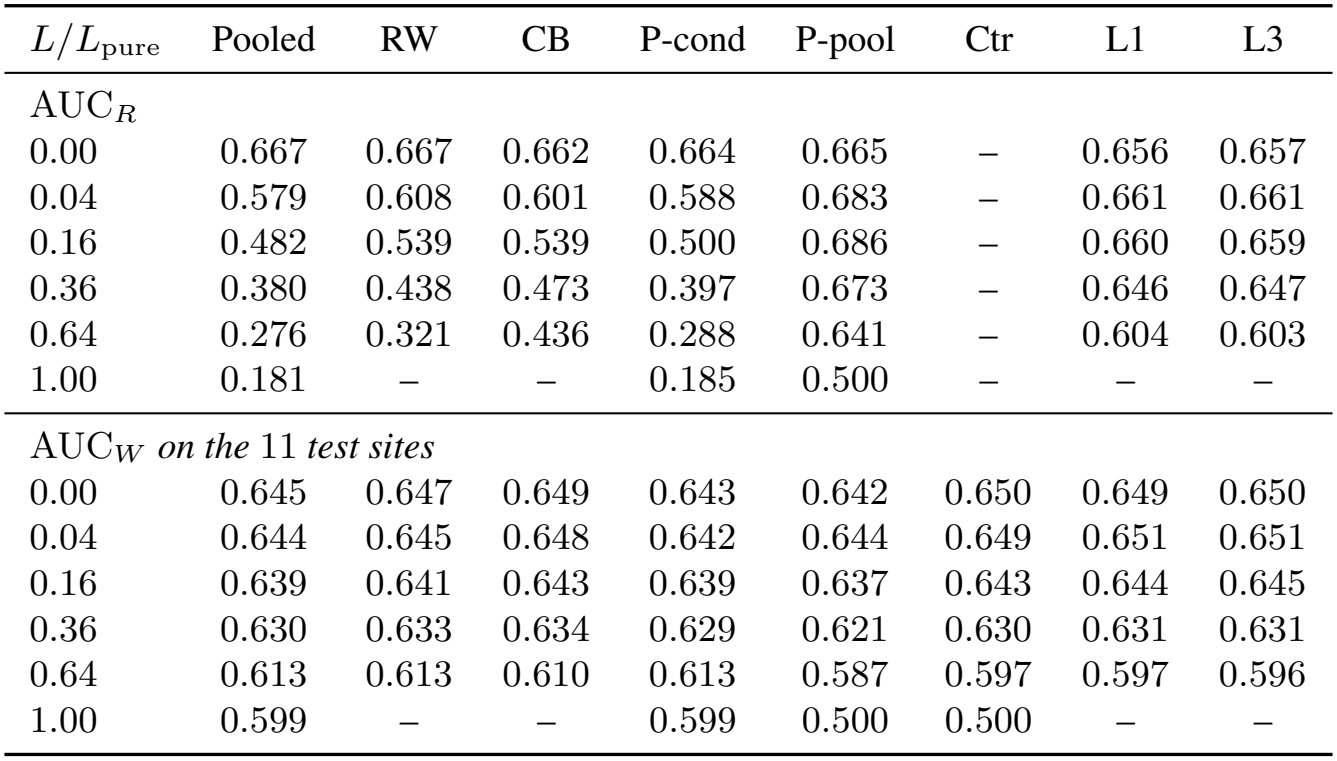
Monte Carlo check of the formal results on synthetic data.

| *L*/*L*<sub>pure</sub> | Pooled | RW | CB | P-cond | P-pool | Ctr | L1 | L3 |
|---|---|---|---|---|---|---|---|---|
| AUC<sub>*R*</sub> |  |  |  |  |  |  |  |  |
| 0.00 | 0.667 | 0.667 | 0.662 | 0.664 | 0.665 | – | 0.656 | 0.657 |
| 0.04 | 0.579 | 0.608 | 0.601 | 0.588 | 0.683 | – | 0.661 | 0.661 |
| 0.16 | 0.482 | 0.539 | 0.539 | 0.500 | 0.686 | – | 0.660 | 0.659 |
| 0.36 | 0.380 | 0.438 | 0.473 | 0.397 | 0.673 | – | 0.646 | 0.647 |
| 0.64 | 0.276 | 0.321 | 0.436 | 0.288 | 0.641 | – | 0.604 | 0.603 |
| 1.00 | 0.181 | – | – | 0.185 | 0.500 | – | – | – |
| AUC<sub>*W*</sub> *on the* 11 *test sites* |  |  |  |  |  |  |  |  |
| 0.00 | 0.645 | 0.647 | 0.649 | 0.643 | 0.642 | 0.650 | 0.649 | 0.650 |
| 0.04 | 0.644 | 0.645 | 0.648 | 0.642 | 0.644 | 0.649 | 0.651 | 0.651 |
| 0.16 | 0.639 | 0.641 | 0.643 | 0.639 | 0.637 | 0.643 | 0.644 | 0.645 |
| 0.36 | 0.630 | 0.633 | 0.634 | 0.629 | 0.621 | 0.630 | 0.631 | 0.631 |
| 0.64 | 0.613 | 0.613 | 0.610 | 0.613 | 0.587 | 0.597 | 0.597 | 0.596 |
| 1.00 | 0.599 | – | – | 0.599 | 0.500 | 0.500 | – | – |

#### S1.9. A synthetic illustration of Proposition S1

Table S2 evaluates Proposition S1(b) for the plug-in scorer (*Q* = *I*) in a three-dimensional example with ∥Δ∥^2^ = 0.21 and tr Σ_*u*_ = 0.96, using the design of our ABIDE-I experiments (*k* = 2, *m* = 20). Without bridges, the expected reverse-set gap is −0.75, more than three times the size of the true signal and of opposite sign. Two-way bridging with *b* = 5 shrinks it to −0.37 and with *b* = 10 to −0.11; one-way bridging with the same number of bridges per site removes less. A Monte Carlo check with 40,000 replicates of the two-way *b* = 5 design gives −0.367 for the pooled scorer (formula −0.366), +0.214 for the within-site scorer (formula +0.21), and +0.210 for a same-site pair scored by the pooled scorer.

**Table S2:** Expected reverse-set score gap E Γ_rev_ of the pooled plug-in scorer in the synthetic example (*k* = 2, *m* = 20, ∥Δ∥ ^2^ = 0.21). The within-site scorer has E Γ = 0.21 in every design that contains bridges.

|  | *k* = 2, one-way | *k* = 2, two-way | *k* = 4, one-way | *k* = 4, two-way |
|---|---|---|---|---|
| E-CE (frozen encoder) | 0.567 / 0.341 | 0.579 / 0.406 | 0.570 / 0.471 | 0.573 / 0.513 |
| E-GDRO (frozen encoder) | 0.564 / 0.358 | 0.576 / 0.400 | 0.569 / 0.497 | 0.573 / 0.515 |
| E-L3 (frozen encoder) | 0.554 / 0.577 | 0.584 / 0.598 | 0.569 / 0.592 | 0.583 / 0.586 |
| D-ERM | 0.554 / 0.268 | 0.574 / 0.354 | 0.568 / 0.407 | 0.577 / 0.513 |
| D-GDRO | 0.554 / 0.267 | 0.573 / 0.355 | 0.567 / 0.405 | 0.576 / 0.513 |
| D-DANN | 0.554 / 0.218 | 0.565 / 0.300 | 0.563 / 0.379 | 0.571 / 0.492 |
| Linear C0 | 0.596 / 0.199 | 0.616 / 0.315 | 0.607 / 0.388 | 0.623 / 0.524 |
| Linear L3 | 0.582 / 0.603 | 0.619 / 0.642 | 0.604 / 0.622 | 0.632 / 0.647 |

### S2. Pre-specified criteria

Each experiment was specified in writing before it was run, including the cells, the repeats, the primary metric and the criteria that would count as success. In the confirmation of L3, two cells, CC200 at *k* = 2 and *b* = 5 with one-way and two-way bridging, reused the exploratory results that had motivated it; its criteria were fixed before the other cells were run. Table S3 lists every criterion in the order in which the criteria were fixed, with its outcome, including criteria for methods that are not reported in the main text. The following analyses in the main text were not pre-specified and are labeled as exploratory or post hoc where they appear: the rank correlation between *L* and the AUC_*R*_ over cells that had been inspected before Proposition 2 was written, the AUC version of the difference-in-differences for KUL_3, the comparison of the two settings for the published methods, whose own criteria N1 and N2 were fixed before it was run, the score ranks of individual participants, computed from existing predictions (Sections 6.1, 6.4 and 6.5), and three descriptions added after all results were known: the training-site composition across *k* and *n* (Section 6.1), the relation between the relative reduction in *L* and the gain of cross-class bridging (Section 6.4), and the relation between *L* and the gain of L3 in AUC_*R*_ (Section 6.5). Proposition S1 was derived after the experiments. For SRPBS, the overall level of the leave-one-site-out AUC of both disorders was known from a companion analysis of the same data before the criteria were fixed, but no result of the class-pure constructions was. Two observations on the replications were made after their results were known: the lowest full-pool AUC_*W*_ of the two comparisons that missed the purity-cost criterion, and the comparison of the SRPBS outcome of criterion R4 with ADHD-200 (Section 6.7). In the deep pilot, the learning rate of the autoencoder was lowered from 10^*−*3^ to 10^*−*4^ after the training loss diverged; this change was judged on training losses only.

**Table S3:**
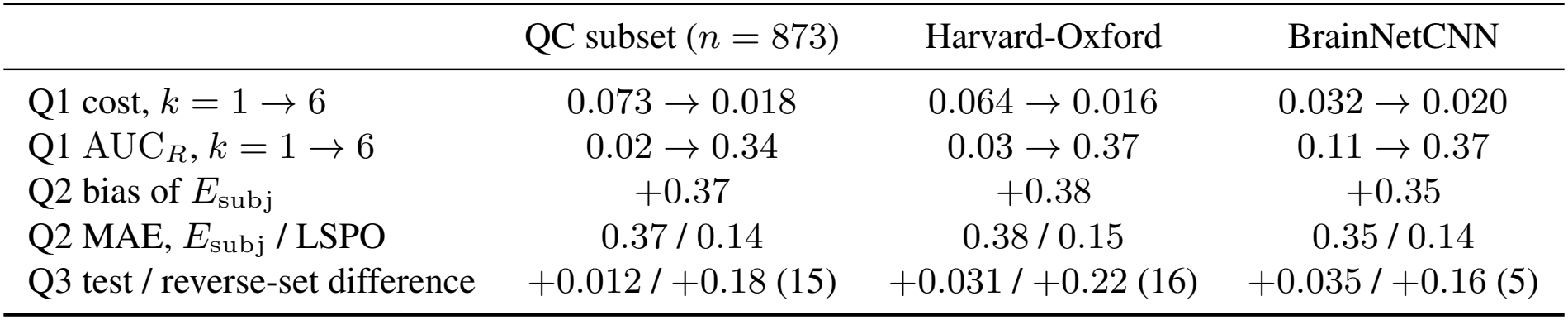
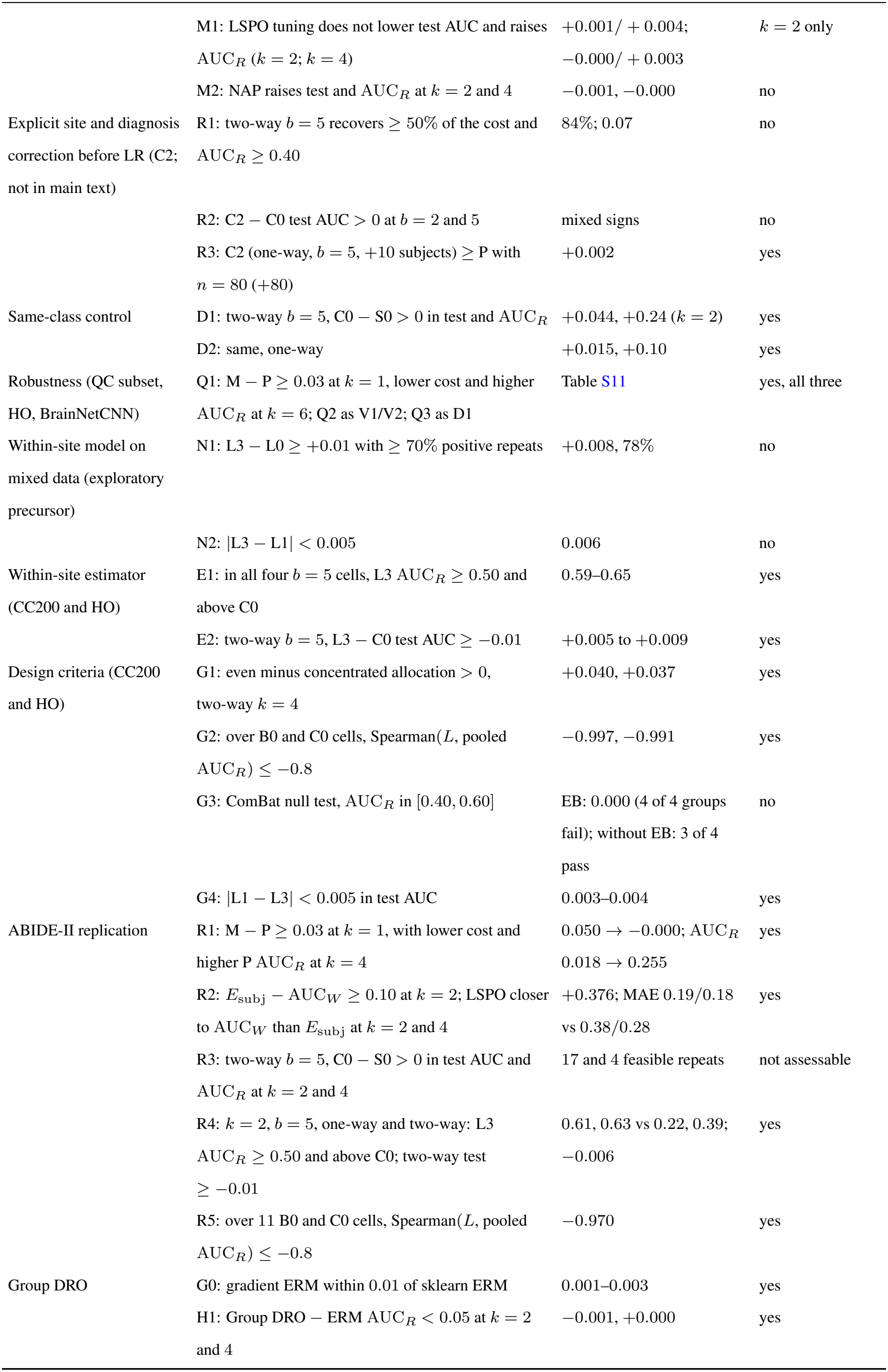
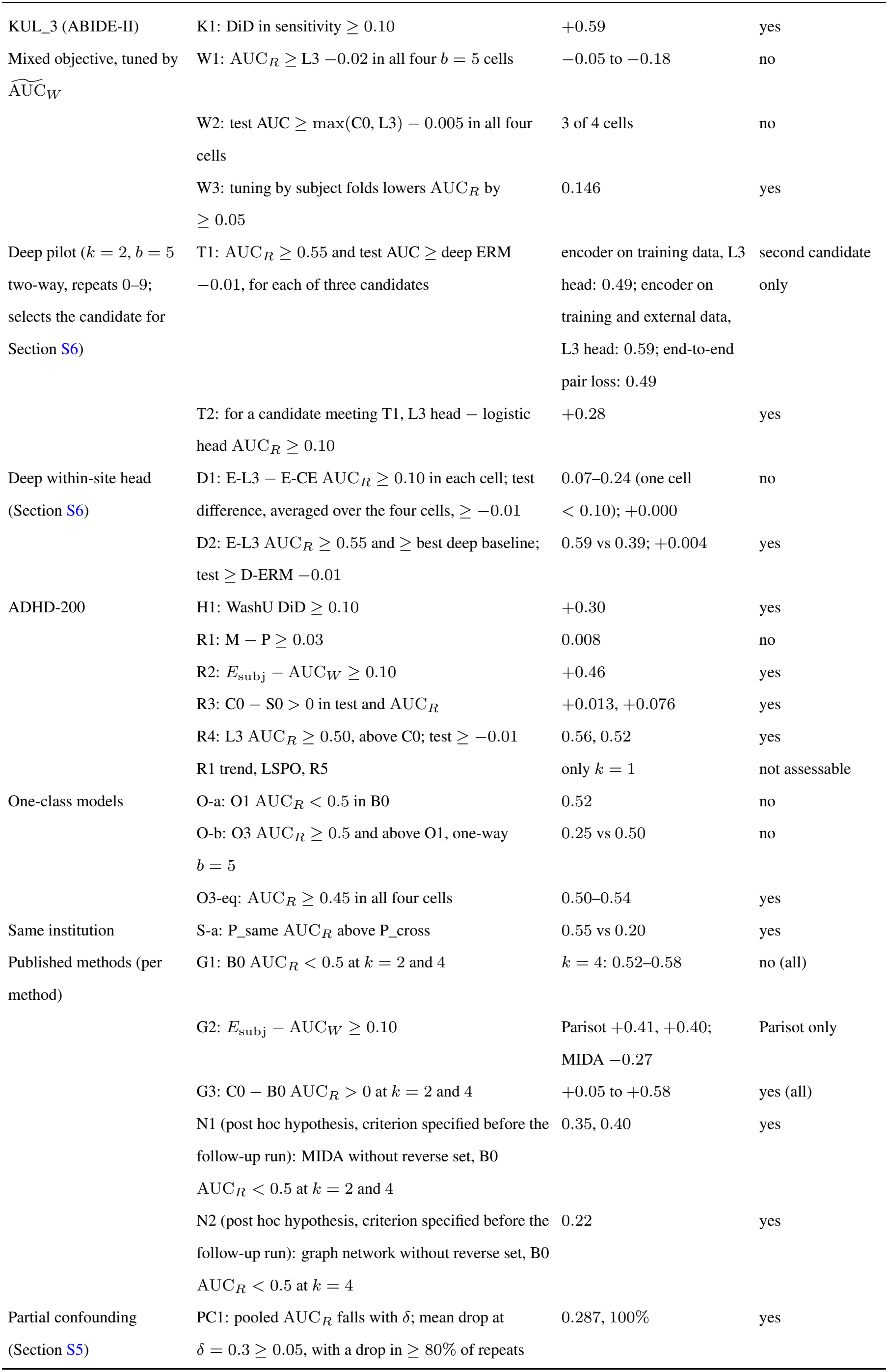
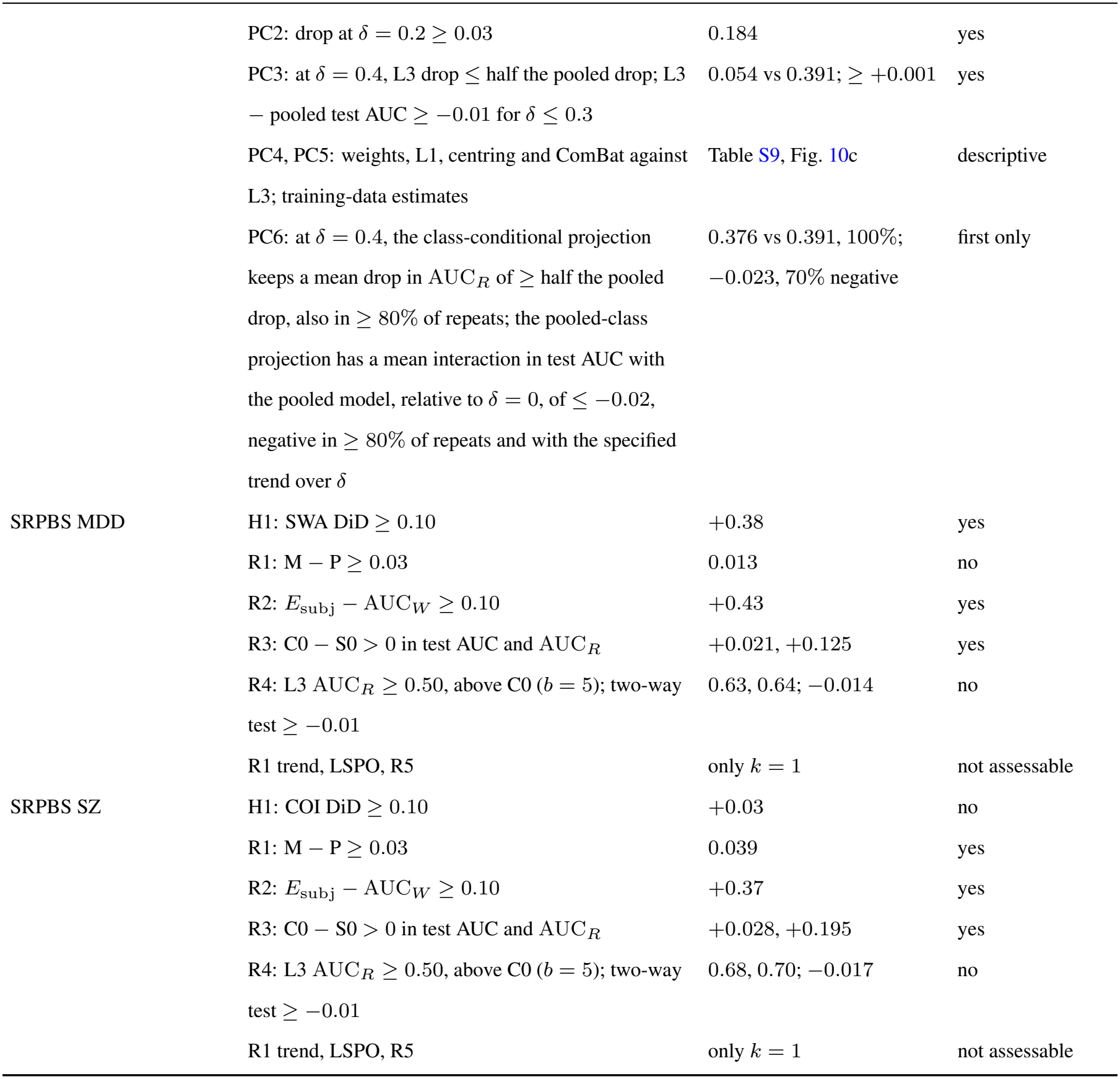
Pre-specified criteria and outcomes, in the order in which they were fixed. ABIDE-I with CC200 unless stated otherwise; values are means over repeats.

|  | QC subset (*n* = 873) | Harvard-Oxford | BrainNetCNN |
|---|---|---|---|
| Q1 cost, *k* = 1 → 6 | 0.073 → 0.018 | 0.064 → 0.016 | 0.032 → 0.020 |
| Q1 AUC<sub>*R*</sub>, *k* = 1 → 6 | 0.02 → 0.34 | 0.03 → 0.37 | 0.11 → 0.37 |
| Q2 bias of *E*<sub>subj</sub> | +0.37 | +0.38 | +0.35 |
| Q2 MAE, *E*<sub>subj</sub> / LSPO | 0.37 / 0.14 | 0.38 / 0.15 | 0.35 / 0.14 |
| Q3 test / reverse-set difference | +0.012 / +0.18 (15) | +0.031 / +0.22 (16) | +0.035 / +0.16 (5) |
|  | M1: LSPO tuning does not lower test AUC and raises AUC<sub>*R*</sub> (*k* = 2; *k* = 4) | +0.001/ + 0.004; −0.000/ + 0.003 | *k* = 2 only |
|  | M2: NAP raises test and AUC<sub>*R*</sub> at *k* = 2 and 4 | −0.001, −0.000 | no |
| Explicit site and diagnosis correction before LR (C2; not in main text) | R1: two-way *b* = 5 recovers ≥ 50% of the cost and AUC<sub>*R*</sub> ≥ 0.40 | 84%; 0.07 | no |
|  | R2: C2 − C0 test AUC > 0 at *b* = 2 and 5 | mixed signs | no |
|  | R3: C2 (one-way, *b* = 5, +10 subjects) ≥ P with *n* = 80 (+80) | +0.002 | yes |
| Same-class control | D1: two-way *b* = 5, C0 − S0 > 0 in test and AUC<sub>*R*</sub> | +0.044, +0.24 (*k* = 2) | yes |
|  | D2: same, one-way | +0.015, +0.10 | yes |
| Robustness (QC subset, HO, BrainNetCNN) | Q1: M − P ≥ 0.03 at *k* = 1, lower cost and higher AUC<sub>*R*</sub> at *k* = 6; Q2 as V1/V2; Q3 as D1 | Table S11 | yes, all three |
| Within-site model on mixed data (exploratory precursor) | N1: L3 − L0 ≥ +0.01 with ≥ 70% positive repeats | +0.008, 78% | no |
|  | N2: \|L3 − L1\| < 0.005 | 0.006 | no |
| Within-site estimator (CC200 and HO) | E1: in all four *b* = 5 cells, L3 AUC<sub>*R*</sub> ≥ 0.50 and above C0 | 0.59–0.65 | yes |
|  | E2: two-way *b* = 5, L3 − C0 test AUC ≥ −0.01 | +0.005 to +0.009 | yes |
| Design criteria (CC200 and HO) | G1: even minus concentrated allocation > 0, two-way *k* = 4 | +0.040, +0.037 | yes |
|  | G2: over B0 and C0 cells, Spearman(*L*, pooled AUC<sub>*R*</sub>) ≤ −0.8 | −0.997, −0.991 | yes |
|  | G3: ComBat null test, AUC<sub>*R*</sub> in [0.40, 0.60] | EB: 0.000 (4 of 4 groups fail); without EB: 3 of 4 pass | no |
|  | G4: \|L1 − L3\| < 0.005 in test AUC | 0.003–0.004 | yes |
| ABIDE-II replication | R1: M − P ≥ 0.03 at *k* = 1, with lower cost and higher P AUC<sub>*R*</sub> at *k* = 4 | 0.050 → −0.000; AUC<sub>*R*</sub> 0.018 → 0.255 | yes |
|  | R2: *E*<sub>subj</sub> − AUC<sub>*W*</sub> ≥ 0.10 at *k* = 2; LSPO closer to AUC<sub>*W*</sub> than *E*<sub>subj</sub> at *k* = 2 and 4 | +0.376; MAE 0.19/0.18 vs 0.38/0.28 | yes |
|  | R3: two-way *b* = 5, C0 − S0 > 0 in test AUC and AUC<sub>*R*</sub> at *k* = 2 and 4 | 17 and 4 feasible repeats | not assessable |
|  | R4: *k* = 2, *b* = 5, one-way and two-way: L3 AUC<sub>*R*</sub> ≥ 0.50 and above C0; two-way test ≥ −0.01 | 0.61, 0.63 vs 0.22, 0.39; −0.006 | yes |
|  | R5: over 11 B0 and C0 cells, Spearman(*L*, pooled AUC<sub>*R*</sub>) ≤ −0.8 | −0.970 | yes |
| Group DRO | G0: gradient ERM within 0.01 of sklearn ERM | 0.001–0.003 | yes |
|  | H1: Group DRO − ERM AUC<sub>*R*</sub> < 0.05 at *k* = 2 and 4 | −0.001, +0.000 | yes |
| KUL_3 (ABIDE-II) | K1: DiD in sensitivity ≥ 0.10 | +0.59 | yes |
| Mixed objective, tuned by $\widetilde{\mathrm{AUC}}_W$ | W1: AUC<sub>*R*</sub> ≥ L3 −0.02 in all four *b* = 5 cells | −0.05 to −0.18 | no |
|  | W2: test AUC ≥ max(C0, L3) − 0.005 in all four cells | 3 of 4 cells | no |
|  | W3: tuning by subject folds lowers AUC<sub>*R*</sub> by ≥ 0.05 | 0.146 | yes |
| Deep pilot (*k* = 2, *b* = 5 two-way, repeats 0–9; selects the candidate for Section S6) | T1: AUC<sub>*R*</sub> ≥ 0.55 and test AUC ≥ deep ERM −0.01, for each of three candidates | encoder on training data, L3 head: 0.49; encoder on training and external data, L3 head: 0.59; end-to-end pair loss: 0.49 | second candidate only |
|  | T2: for a candidate meeting T1, L3 head − logistic head AUC<sub>*R*</sub> ≥ 0.10 | +0.28 | yes |
| Deep within-site head (Section S6) | D1: E-L3 − E-CE AUC<sub>*R*</sub> ≥ 0.10 in each cell; test difference, averaged over the four cells, ≥ −0.01 | 0.07–0.24 (one cell < 0.10); +0.000 | no |
|  | D2: E-L3 AUC<sub>*R*</sub> ≥ 0.55 and ≥ best deep baseline; test ≥ D-ERM −0.01 | 0.59 vs 0.39; +0.004 | yes |
| ADHD-200 | H1: WashU DiD ≥ 0.10 | +0.30 | yes |
|  | R1: M − P ≥ 0.03 | 0.008 | no |
|  | R2: *E*<sub>subj</sub> − AUC<sub>*W*</sub> ≥ 0.10 | +0.46 | yes |
|  | R3: C0 − S0 > 0 in test and AUC<sub>*R*</sub> | +0.013, +0.076 | yes |
|  | R4: L3 AUC<sub>*R*</sub> ≥ 0.50, above C0; test ≥ −0.01 | 0.56, 0.52 | yes |
|  | R1 trend, LSPO, R5 | only *k* = 1 | not assessable |
| One-class models | O-a: O1 AUC<sub>*R*</sub> < 0.5 in B0 | 0.52 | no |
|  | O-b: O3 AUC<sub>*R*</sub> ≥ 0.5 and above O1, one-way *b* = 5 | 0.25 vs 0.50 | no |
|  | O3-eq: AUC<sub>*R*</sub> ≥ 0.45 in all four cells | 0.50–0.54 | yes |
| Same institution | S-a: P_same AUC<sub>*R*</sub> above P_cross | 0.55 vs 0.20 | yes |
| Published methods (per method) | G1: B0 AUC<sub>*R*</sub> < 0.5 at *k* = 2 and 4 | *k* = 4: 0.52–0.58 | no (all) |
|  | G2: *E*<sub>subj</sub> − AUC<sub>*W*</sub> ≥ 0.10 | Parisot +0.41, +0.40; MIDA −0.27 | Parisot only |
|  | G3: C0 − B0 AUC<sub>*R*</sub> > 0 at *k* = 2 and 4 | +0.05 to +0.58 | yes (all) |
|  | N1 (post hoc hypothesis, criterion specified before the follow-up run): MIDA without reverse set, B0 AUC<sub>*R*</sub> < 0.5 at *k* = 2 and 4 | 0.35, 0.40 | yes |
|  | N2 (post hoc hypothesis, criterion specified before the follow-up run): graph network without reverse set, B0 AUC<sub>*R*</sub> < 0.5 at *k* = 4 | 0.22 | yes |
| Partial confounding (Section S5) | PC1: pooled AUC<sub>*R*</sub> falls with *δ*; mean drop at *δ* = 0.3 ≥ 0.05, with a drop in ≥ 80% of repeats | 0.287, 100% | yes |
|  | PC2: drop at *δ* = 0.2 ≥ 0.03 | 0.184 | yes |
|  | PC3: at *δ* = 0.4, L3 drop ≤ half the pooled drop; L3 − pooled test AUC ≥ −0.01 for *δ* ≤ 0.3 | 0.054 vs 0.391; ≥ +0.001 | yes |
|  | PC4, PC5: weights, L1, centring and ComBat against L3; training-data estimates | Table S9, Fig. 10c | descriptive |
|  | PC6: at *δ* = 0.4, the class-conditional projection keeps a mean drop in AUC<sub>*R*</sub> of ≥ half the pooled drop, also in ≥ 80% of repeats; the pooled-class projection has a mean interaction in test AUC with the pooled model, relative to *δ* = 0, of ≤ −0.02, negative in ≥ 80% of repeats and with the specified trend over *δ* | 0.376 vs 0.391, 100%; −0.023, 70% negative | first only |
| SRPBS MDD | H1: SWA DiD ≥ 0.10 | +0.38 | yes |
|  | R1: M − P ≥ 0.03 | 0.013 | no |
|  | R2: *E*<sub>subj</sub> − AUC<sub>*W*</sub> ≥ 0.10 | +0.43 | yes |
|  | R3: C0 − S0 > 0 in test AUC and AUC<sub>*R*</sub> | +0.021, +0.125 | yes |
|  | R4: L3 AUC<sub>*R*</sub> ≥ 0.50, above C0 (*b* = 5); two-way test ≥ −0.01 | 0.63, 0.64; −0.014 | no |
|  | R1 trend, LSPO, R5 | only *k* = 1 | not assessable |
| SRPBS SZ | H1: COI DiD ≥ 0.10 | +0.03 | no |
|  | R1: M − P ≥ 0.03 | 0.039 | yes |
|  | R2: *E*<sub>subj</sub> − AUC<sub>*W*</sub> ≥ 0.10 | +0.37 | yes |
|  | R3: C0 − S0 > 0 in test AUC and AUC<sub>*R*</sub> | +0.028, +0.195 | yes |
|  | R4: L3 AUC<sub>*R*</sub> ≥ 0.50, above C0 (*b* = 5); two-way test ≥ −0.01 | 0.68, 0.70; −0.017 | no |
|  | R1 trend, LSPO, R5 | only *k* = 1 | not assessable |

### S3. Additional results

Unless stated otherwise, results are for ABIDE-I with the CC200 atlas, as means over 50 repeats.

#### S3.1. Main designs and methods

#### S3.2. Results by number of sites

Table S5 gives the numbers behind Figs. 2 and 4a–c.

#### S3.3. Methods that use only class-pure data

##### Methods

Tuning by LSPO instead of subject-level folds; removal of the subspace spanned by site means (nuisance attribute projection, NAP); per-site standardization; and group distributionally robust optimization (Group DRO) with one group per site [13], compared with ERM trained by the same gradient optimizer.

**Table S4:** Training data and training objective of the main designs and methods, for *k* = 2, *m* = 20 and *b* = 5 (cases/controls contributed by each training site). Sites 1 and 2 are assigned the case role and sites 3 and 4 the control role; M assigns no roles. The S0, C0 and L3 rows without a direction are two-way; in the one-way rows, both arms add ten controls, at the case-role sites for C0 and at the control-role sites for S0. Pooled LR: *ℓ*_2_-penalized logistic regression on all training participants.

| Cohort | Contrast | Metric | Cell | *J* | Mean | *n*<sub>>0</sub> | *p* | *p*<sub>Holm</sub> |
|---|---|---|---|---|---|---|---|---|
| *1. Cost of class purity* |  |  |  |  |  |  |  |  |
| ABIDE-I | M − P | AUC<sub>*W*</sub> | k1 | 50 | +0.057 | 37 | 0.674 | 1.000 |
| ABIDE-I | M − P | AUC<sub>*W*</sub> | k2 | 50 | +0.053 | 40 | 0.615 | 1.000 |
| ABIDE-I | M − P | AUC<sub>*W*</sub> | k4 | 50 | +0.028 | 34 | 0.734 | 1.000 |
| ABIDE-I | M − P | AUC<sub>*W*</sub> | k6 | 50 | +0.015 | 29 | 0.868 | 1.000 |
| *2. Evaluation* |  |  |  |  |  |  |  |  |
| ABIDE-I | *E*<sub>subj</sub> − AUC<sub>*W*</sub> | AUC<sub>*W*</sub> | k2 | 50 | +0.365 | 50 | 0.006 | 0.035 |
| ABIDE-I | abs. error LSPO − subj. | AUC<sub>*W*</sub> | k2 | 50 | −0.204 | 6 | 0.371 | 1.000 |
| ABIDE-I | *E*<sub>subj</sub> − AUC<sub>*W*</sub> | AUC<sub>*W*</sub> | k4 | 50 | +0.269 | 50 | 0.062 | 0.309 |
| ABIDE-I | abs. error LSPO − subj. | AUC<sub>*W*</sub> | k4 | 50 | −0.154 | 4 | 0.419 | 1.000 |
| ABIDE-I | *E*<sub>subj</sub> − AUC<sub>*W*</sub> | AUC<sub>*W*</sub> | k6 | 50 | +0.189 | 50 | 0.107 | 0.428 |
| ABIDE-I | abs. error LSPO − subj. | AUC<sub>*W*</sub> | k6 | 50 | −0.100 | 7 | 0.536 | 1.000 |
| *3. Bridging* |  |  |  |  |  |  |  |  |
| ABIDE-I | C0 − B0 | AUC<sub>*R*</sub> | k2/b5/1w | 50 | +0.079 | 50 | 0.086 | 1.000 |
| ABIDE-I | C0 − B0 | AUC<sub>*W*</sub> | k2/b5/1w | 50 | +0.022 | 39 | 0.634 | 1.000 |
| ABIDE-I | C0 − B0 | AUC<sub>*R*</sub> | k2/b5/2w | 50 | +0.183 | 50 | 0.046 | 0.642 |
| ABIDE-I | C0 − B0 | AUC<sub>*W*</sub> | k2/b5/2w | 50 | +0.040 | 44 | 0.471 | 1.000 |

**Table S5:** ABIDE-I, CC200, *n* = 40 per class. AUC_*W*_ on held-out test sites for the pure (P) and mixed (M) designs, AUC_*R*_ of P, and two estimates of the AUC_*W*_ of P computed from the training data: subject-level five-fold cross-validation (*E*_subj_) and leave-site-pair-out (*E*_LSPO_). MAE: mean absolute error against the test-site value across repeats.

|  | *k* = 1 | *k* = 2 | *k* = 4 | *k* = 6 |
|---|---|---|---|---|
| P, AUC<sub>*W*</sub> | 0.578 | 0.575 | 0.581 | 0.596 |
| M, AUC<sub>*W*</sub> | 0.636 | 0.627 | 0.609 | 0.611 |
| Cost M−P | 0.057 | 0.053 | 0.028 | 0.015 |
| P, AUC<sub>*R*</sub> | 0.029 | 0.120 | 0.269 | 0.365 |
| *E*<sub>subj</sub> (MAE) | n.a. | 0.940 (0.365) | 0.851 (0.269) | 0.785 (0.189) |
| *E*<sub>LSPO</sub> (MAE) | n.a. | 0.523 (0.161) | 0.584 (0.115) | 0.592 (0.090) |

##### Results

None of these methods materially reduced the measured shortcut (Fig. 5, Table S6). LSPO tuning and NAP changed the AUC_*W*_ by less than 0.002 and the AUC_*R*_ by less than 0.005 at every *k*. Per-site standardization produced an AUC of exactly 0.500 on every metric in every repeat: when each site holds one class, subtracting the site mean also subtracts the class mean. Group DRO differed from ERM by −0.001 (*k* = 2) and +0.000 (*k* = 4) in AUC_*R*_, also with a larger step size. The site shortcut had already driven the final training loss of every group below 0.15, against log 2 ≈ 0.69 for a constant score, so the group weights stayed close to uniform: the largest weight of a repeat averaged 0.284 at *k* = 2 and 0.169 at *k* = 4, against uniform weights of 0.250 and 0.125 (Fig. S1).

**Table S6:**
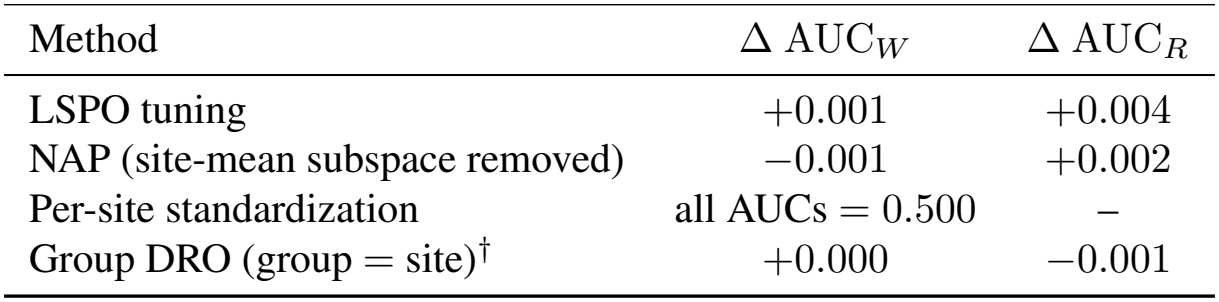
ABIDE-I, CC200, *k* = 2, *n* = 40. Methods that use only class-pure data, compared with the pure baseline B0. Paired differences from B0 are means over 50 repeats. ^*†*^Compared with ERM trained by the same gradient optimizer.

#### S3.4. One-class models

##### Methods

O1 is a Ledoit–Wolf Mahalanobis distance to the mean of the training controls in a 30-component principal subspace; O2 is a one-class support vector machine; O3 is the O1 distance measured from the mean of the controls at the participant’s own site, with half of the controls at each test site used as its reference and excluded from evaluation. A variant, O3-eq, uses five reference controls at every training site.

**Figure S1:**
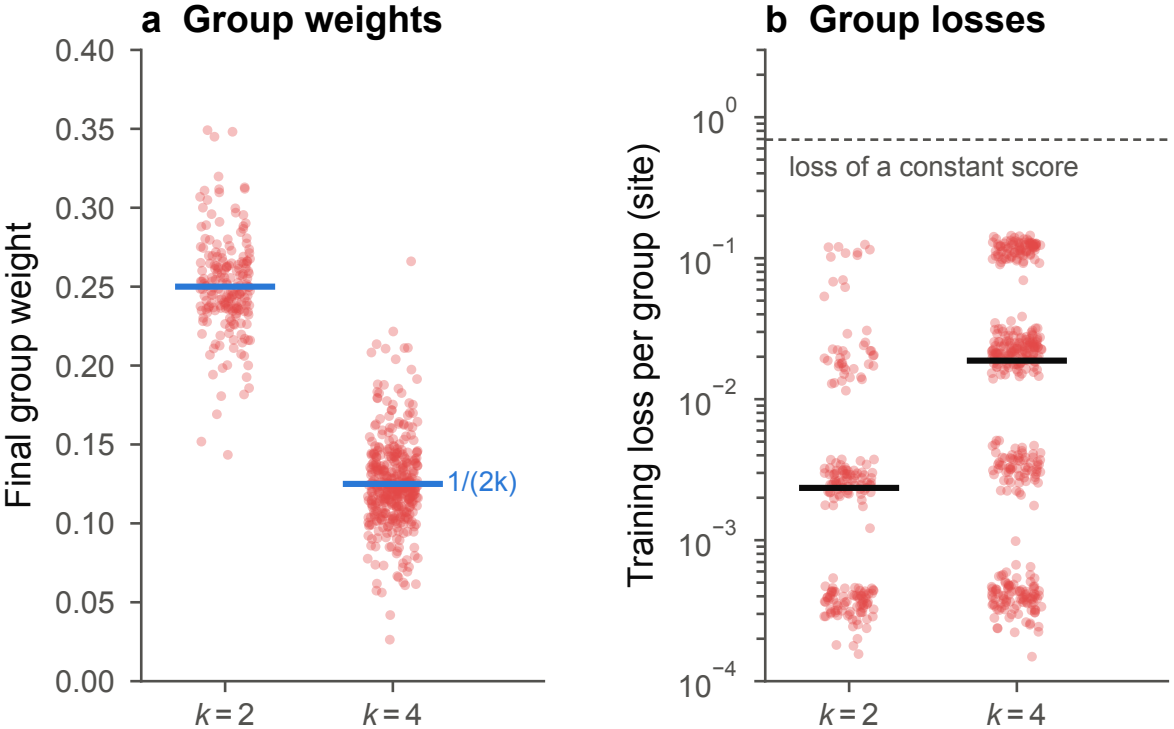
Group DRO with one group per site on class-pure training data (ABIDE-I, CC200, *n* = 40). (a) Final weight of each group in each repeat; blue lines mark uniform weights 1*/*(2*k*). (b) Final training loss of each group, on a logarithmic scale; black lines are medians and the dashed line is the loss log 2 of a constant score. Each dot is one group in one of 50 repeats.

##### Results

We had predicted, before running them, that O1 would rank the reverse set below chance and that O3 would not. Neither prediction held. O1 and O2 had values of AUC_*W*_ of only 0.50 and 0.55 and values of AUC_*R*_ near 0.5. Their scores therefore showed little case-control discrimination under either pairing, and these values do not show whether site information was encoded. O3 had an AUC_*W*_ of 0.51, and its AUC_*R*_ fell to 0.18–0.31 in the bridged designs, because a case site had only five bridging controls to estimate its reference whereas a control site had twenty. In the variant O3-eq, in which every training site used five reference controls, the AUC_*R*_ rose to 0.50–0.54 in all four cells, as a check specified before it was run required. The one-class models O1 and O2 thus avoided a low AUC_*R*_ only by giving up discrimination, and normative calibration requires enough controls at every site.

#### S3.5. Same-institution designs

##### Methods

LEUVEN, UCLA and UM each contributed two collections. In each repeat, one collection of each institution supplied only cases and the other only controls, 13 participants per collection. This design was compared with 13 per site from three other case-only and three other control-only sites, and with both classes drawn from all six collections. Test sites were drawn from the remaining sites.

##### Results

With collections from the same institution, the AUC_*R*_ was 0.55 instead of 0.20, higher in all 50 repeats, and the AUC_*W*_ was 0.64 instead of 0.57, 0.02 below a design in which both collections held both classes (Fig. S2). Across the three institutions, the pair of collections that was easiest to distinguish had the lowest AUC_*R*_: LEUVEN’s two collections could be distinguished with an AUC of 0.98 and its AUC_*R*_ was 0.27; for UM these values were 0.74 and 0.59, and for UCLA 0.53 and 0.68. With three institutions this pattern is descriptive. It is consistent with the theory once site effects are allowed to be correlated: the site term becomes ∑_*s,t*_ *c*_*s*_*c*_*t*_ Cov(*u*_*s*_, *u*_*t*_), and two collections whose site effects are positively correlated, for example through a shared scanner, and that enter with opposite classes contribute a negative cross term.

**Figure S2:**
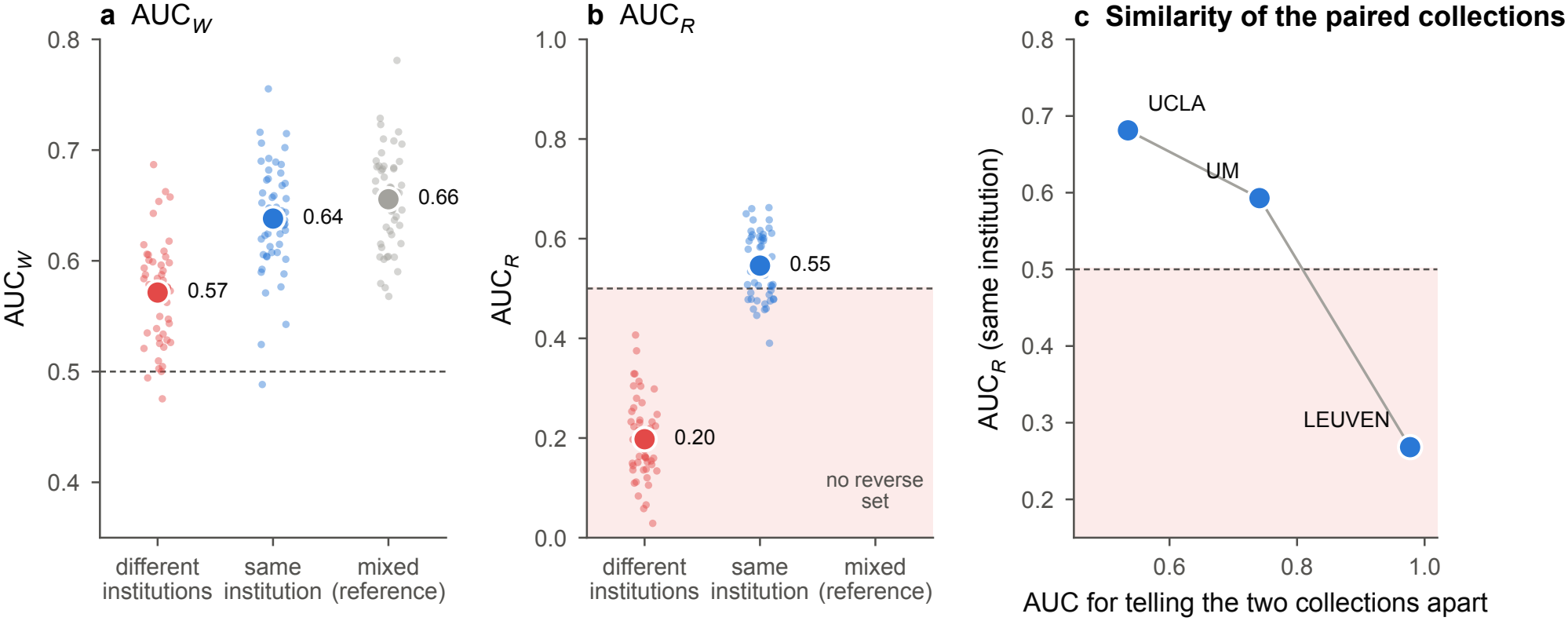
Class-pure collections taken from the same institution carry less site shortcut than collections from different institutions (ABIDE-I, CC200; 39 participants per class from three institutions, LEUVEN, UCLA and UM, or from six other sites). (a) AUC_*W*_ and (b) AUC_*R*_ when cases and controls come from different institutions (red), from two collections of the same institution (blue), or from both collections with both classes (grey; no reverse set). Dots are single repeats (50), large markers are means. (c) For each institution, the AUC with which its two collections can be told apart from their connectivity, against the AUC_*R*_ of its participants in the same-institution design; three points, shown descriptively.

#### S3.6. Mixing the within-site and pooled objectives

We mixed the two objectives as (1 − *λ*) *ℓ*_pair_ + *λ ℓ*_CE_ and traced *λ* from 0, the objective of L3, to 1, the pooled objective of C0, on the same training data; at each *λ, C* was selected by 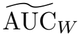 in inner folds of the training sites. At *k* = 2, *b* = 5, one-way, moving from *λ* = 0 to *λ* = 0.1 lowered the AUC_*R*_ from 0.603 to 0.328 while raising the AUC_*W*_ by only 0.016, and larger *λ* changed little (Fig. S3a,b). When *λ* was selected by 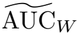 in inner folds, *λ* = 0 was the most frequent choice but was chosen in only 83 of 200 selections, and the selected models had values of AUC_*R*_ 0.05–0.18 below L3 in the four *b* = 5 cells. When *λ* was selected by the subject-level AUC on the same inner folds and fits, *λ* = 0 was chosen in 1% of repeats (Fig. S3c). The pre-specified criteria W1 and W2 were not met (Table S3).

#### S3.7. Natural class-pure collections

For KUL_3, the AUC of its cases against mixed-site controls fell from 0.754 under subject-level cross-validation to 0.430 under leave-one-site-out evaluation, while that of mixed-site cases fell from 0.701 to 0.677, so that DiD = +0.30, with a mean over repeats of +0.299 [0.240, 0.346]; this AUC analysis is exploratory; the pre-specified endpoint for KUL_3 was the sensitivity for cases. For WashU the AUCs fell from 0.695 to 0.305 and from 0.591 to 0.505, giving a pre-specified DiD of +0.304 [0.276, 0.343], and the DiD was +0.29 to +0.33 for males only, ages 7–13, or separate Peking collections. Pittsburgh holds 92 controls and 4 cases; its AUCs fell from 0.802 to 0.205 and from 0.588 to 0.495, a DiD of +0.50 [0.48, 0.52].

**Figure S3:**
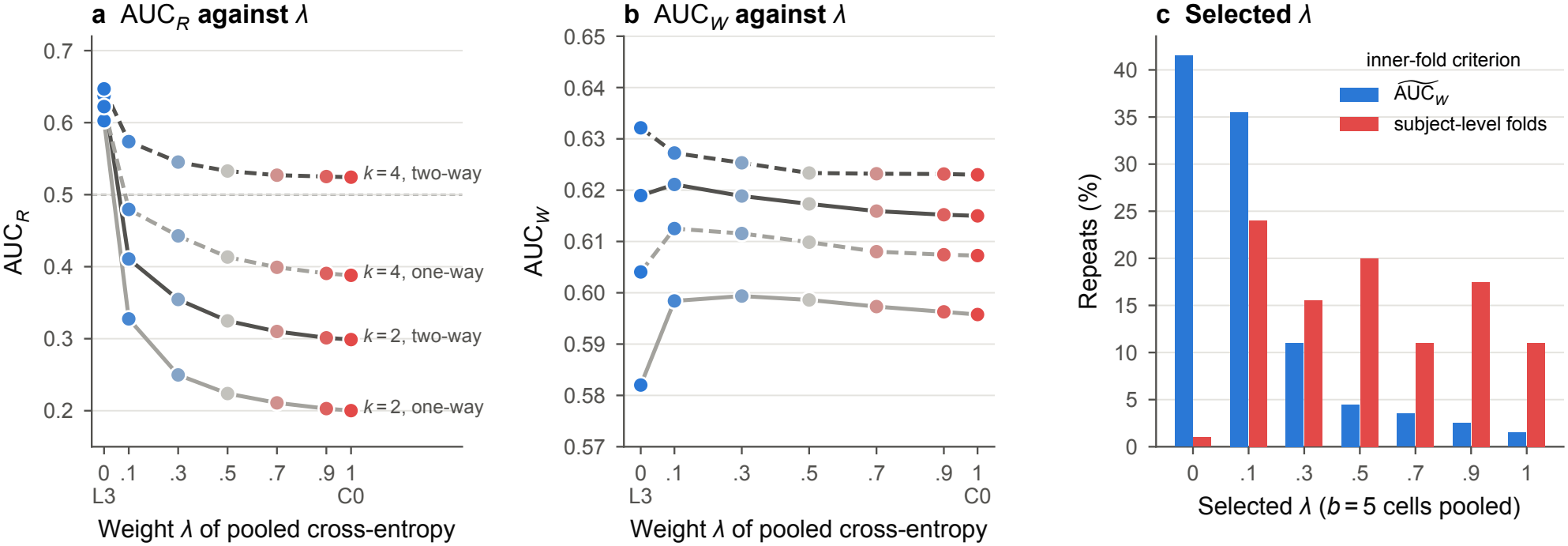
Admitting even a small weight of the pooled cross-entropy brings the shortcut back, and tuning does not reliably avoid it (ABIDE-I, CC200, *b* = 5). The objective is (1 *− λ*) *ℓ*_pair_ + *λ ℓ*_CE_, so *λ* = 0 is L3 and *λ* = 1 is C0; marker color runs from blue (*λ* = 0) to red (*λ* = 1). (a) AUC_*R*_ and (b) AUC_*W*_ against *λ*, means over 50 repeats; solid lines *k* = 2, dashed lines *k* = 4, light grey one-way and dark grey two-way bridging. (c) Distribution of the *λ* selected in inner folds, pooled over the four cells, when selection maximizes 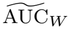 (blue) or the subject-level AUC (red).

#### S3.8. Published multi-site methods: results and implementation

Fig. 6 shows the results summarized in Section 6.3. In both settings, the unlabeled features of the test-site participants entered the fit, so both settings are transductive with respect to the test sites; no test labels were used. In the original setting, the reverse set also entered training without labels, and both methods had higher values of AUC_*R*_, up to 0.58 for the class-pure design B0, plausibly because these participants acted as unlabeled bridges; this post hoc comparison also changes the pool size, the feasible MIDA dimension and the scoring. For the MIDA pipeline, subject-level cross-validation of B0 at *k* = 2 gave 0.35, below chance and below its AUC_*W*_ of 0.52 (Fig. 6d), so its internal estimate erred in the opposite direction; we did not examine the cause.

We ported the TensorFlow code of the population graph network [38] line by line to PyTorch, fitted its recursive feature elimination on the training participants only, and used the Harvard-Oxford atlas of the original paper. We ran the authors’ code of the MIDA pipeline [18]. Before the main runs, each method reproduced its published ABIDE-I accuracy within three percentage points, a margin fixed in advance: 69.2% against 70.4%, and 71.9% against 73.0%. The MIDA pipeline departed from the original in two respects. It received only age and sex as phenotypes, because full-scale IQ carries diagnostic information and eye status during the scan is set by the acquisition protocol and therefore identifies the site. Its MIDA dimension was searched only over values not larger than the number of participants in the fit; *h* = 300 was unavailable in 32 of 50 B0 repeats when the reverse set was kept out of training. To score the reverse set after training, for the MIDA pipeline we projected it with the fitted MIDA kernel, centered with the column means of the fitted kernel, and scored it with the fitted ridge classifier; for the graph network we attached its nodes to the trained graph by the original edge rules and ran one forward pass with the trained weights. This out-of-sample scoring is our extension of the authors’ code. Full results are in Table S13.

#### S3.9. Replication in ABIDE-II and ADHD-200

Fig. S4 shows the distributions underlying the ABIDE-II and ADHD-200 columns of Table 3.

**Figure S4:**
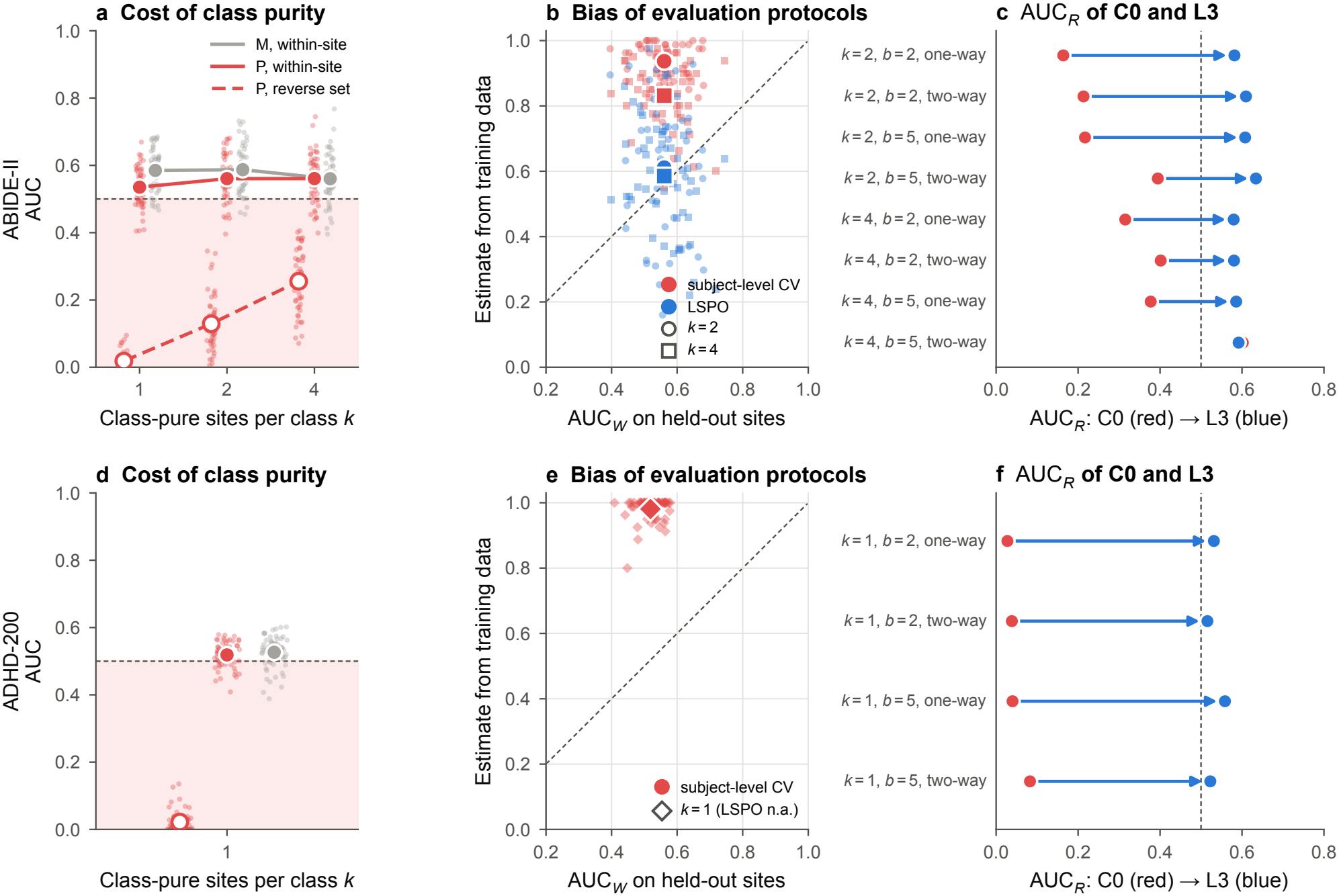
Replication on ABIDE-II (Gordon atlas, *n* = 20; top row) and on ADHD-200 (CC200, *n* = 20, only *k* = 1; bottom row); on ADHD-200 the purity-cost criterion was not met. (a, d) AUC_*W*_ of P (red) and M (grey) and AUC_*R*_ of P (hollow markers, dashed line). (b, e) Estimates from training data against AUC_*W*_ on new sites, for subject-level cross-validation (red) and LSPO (blue), which requires *k ≥* 2. (c, f) AUC_*R*_ of C0 (red) and L3 (blue) in each bridged cell; no arrow is drawn where the two differ by less than 0.04. Dots are single repeats, large markers are means, and dashed lines mark chance or *y* = *x*.

### S4. SRPBS cohort

#### Data and preprocessing

We used the open release of the SRPBS database [3], obtained from the DecNef Project Brain Data Repository. Each site used one acquisition protocol, except ATT and ATV, which used two each and were treated as one site each. After removing the first four volumes, we applied rigid motion correction (ANTs), registered the N4-corrected T1-weighted image nonlinearly (SyN) to the MNI ICBM152 2009 template, registered the mean EPI rigidly to the T1-weighted image, and resampled all volumes to a 3 mm grid in a single interpolation. Nuisance regression included 24 motion parameters and the mean white-matter and cerebrospinal-fluid signals, together with linear detrending and 0.01 to 0.1 Hz band-pass filtering in one step; the global signal was not regressed. Region time series were extracted with the 190 regions of the Athena version of the CC200 atlas. Participants were excluded for a mean framewise displacement above 0.3 mm or more than 20% of frames above 0.5 mm, and for coverage: regions in which more than 5% of the retained participants had less than half of their voxels inside the field of view were removed, leaving 178 regions, and participants with insufficient coverage in a remaining region were excluded. The same pipeline and exclusions are used in a companion study on the same data.

##### Sites

Table S7 lists the participants after quality control. Each comparison uses only the healthy controls and the target diagnosis. Sites with at least 10 participants of each class were used as mixed sites; HKH, with 8 controls and 7 MDD patients, was excluded, and so was ATT, whose 12 controls were too few for a control-only target. A case site must provide *n* + *b* = 25 cases. In MDD, the case site was therefore COI, HUH or UTO and the control site any other mixed site, giving 12 ordered pairs and 60 repeats; in SZ, the case site was KTT, KUT or UTO, giving 9 ordered pairs and 63 repeats. The remaining mixed sites served as test sites.

**Table S7:** SRPBS participants after quality control and the role of each site in the two comparisons. Mixed: both classes, used for construction and testing; controls only: contributes only controls to the comparison.

| Site | Controls | MDD | SZ | MDD comparison | SZ comparison |
|---|---|---|---|---|---|
| ATT | 12 | 0 | 0 | excluded | excluded |
| ATV | 39 | 0 | 0 | controls only | controls only |
| CIN | 36 | 0 | 0 | controls only | controls only |
| COI | 87 | 48 | 0 | mixed | controls only (primary target) |
| HKH | 8 | 7 | 0 | excluded | excluded |
| HRC | 49 | 16 | 0 | mixed | controls only |
| HUH | 64 | 55 | 0 | mixed | controls only |
| KTT | 56 | 0 | 30 | controls only | mixed |
| KUT | 148 | 16 | 39 | mixed | mixed |
| SWA | 95 | 0 | 13 | controls only (primary target) | mixed |
| UTO | 92 | 59 | 35 | mixed | mixed |

##### Natural collections

Table S8 gives the DiD for the primary targets, fixed by size before these comparisons were run, and for the other control-only sites with at least 30 controls. For SWA, the patients were ranked above the SWA controls in 87% of pairs under subject-level cross-validation but in only 33% under leave-one-site-out evaluation. For COI, the corresponding values were 94% and 81%; the COI controls were older than the participants of the four mixed sites, with a median age of 48 years against medians of 27 to 38 years, but restricting all groups to the overlapping age range left the DiD unchanged.

##### Constructed designs

With one site per class, the class-pure model P ranked the reverse set almost entirely by site, with an AUC_*R*_ of 0.03 in MDD and 0.04 in SZ, and subject-level cross-validation estimated its AUC at 0.98 in both disorders against AUC_*W*_ of 0.55 and 0.61. With *b* = 5, L3 raised AUC_*R*_ to 0.63 with one-way and 0.64 with two-way bridging in MDD and to 0.68 and 0.70 in SZ, against 0.07 to 0.22 for C0, at a cost in AUC_*W*_ of 0.027 and 0.014 in MDD and 0.044 and 0.017 in SZ. With *b* = 2, the AUC_*R*_ of L3 was 0.59 to 0.62 and that of C0 at most 0.09, at a cost in AUC_*W*_ of 0.032 with one-way and 0.022 with two-way bridging in MDD and 0.074 and 0.046 in SZ.

**Table S8:** DiD of the control-only SRPBS sites. Drops are subject-level minus leave-one-site-out AUC; ranges are the 2.5th and 97.5th percentiles over 50 (primary) or 20 repeats. Sensitivity analyses restrict all groups to the overlapping age range, to men, or to participants with mean framewise displacement *≤* 0.2 mm.

| Comparison | Target and analysis | Drop, target | Drop, mixed | DiD [range] |
|---|---|---|---|---|
| MDD | SWA, primary | 0.537 | 0.154 | +0.38 [0.37, 0.40] |
|  | SWA, overlapping age | 0.536 | 0.167 | +0.37 [0.35, 0.38] |
|  | SWA, men | 0.525 | 0.156 | +0.37 [0.35, 0.39] |
|  | SWA, low motion | 0.538 | 0.166 | +0.37 [0.36, 0.39] |
|  | ATV | 0.483 | 0.222 | +0.26 [0.23, 0.28] |
|  | KTT | 0.367 | 0.225 | +0.14 [0.13, 0.17] |
|  | CIN | 0.272 | 0.235 | +0.04 [0.01, 0.05] |
| SZ | COI, primary | 0.125 | 0.094 | +0.03 [0.02, 0.05] |
|  | COI, overlapping age | 0.122 | 0.092 | +0.03 [0.02, 0.05] |
|  | COI, men | 0.153 | 0.118 | +0.03 [0.01, 0.06] |
|  | COI, low motion | 0.166 | 0.109 | +0.06 [0.04, 0.08] |
|  | HRC | 0.334 | 0.087 | +0.25 [0.23, 0.27] |
|  | HUH | 0.142 | 0.071 | +0.07 [0.05, 0.09] |
|  | ATV | 0.010 | 0.067 | −0.06 [−0.08, −0.04] |
|  | CIN | −0.004 | 0.097 | −0.10 [−0.12, −0.08] |

### S5. Partial confounding

#### S5.1. Design

Sites with at least 20 cases and 20 controls were eligible, 10 of the 17 ABIDE-I sites. In each of 50 repeats, 6 eligible sites were drawn as training sites and split at random into 3 case-leaning and 3 control-leaning sites; the other 11 sites were test sites with their natural composition. At each training site the cases and the controls were put in a random order once. For each *δ* ∈ {0, 0.1, … , 0.5}, a case-leaning site contributed its first 20(0.5 + *δ*) cases and first 20(0.5 − *δ*) controls, and a control-leaning site the reverse. Every *δ* therefore has 120 training participants, a prevalence of 0.5 and 20 participants per site, and

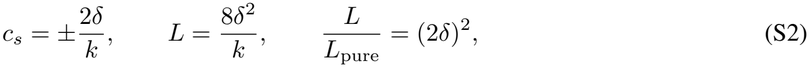

which the code checks for every training list. The reverse set consists of the controls in positions 11 and later at case-leaning sites and the cases in positions 11 and later at control-leaning sites, 185 participants on average; they never enter training. Within a repeat all values of *δ* share the training sites, their roles, the test sites and the reverse set, and each site-by-class cell takes the first participants of one fixed order, so neighboring levels of *δ* share 108 of their 120 training participants and contrasts across *δ* are paired. At *δ* = 0 the roles are nominal, and the AUC_*R*_ is the reference value.

#### S5.2. Methods

The pooled model is the logistic regression of Section 5.3, tuned as C0. Site-by-class weights give each participant a weight proportional to 1*/n*_*s,y*_, normalized to the number of training participants, in fitting and in the inner validation AUC. ComBat with empirical Bayes and diagnosis as a protected covariate was fitted on the training participants as for the bridged designs. L1 and L3 were tuned with inner folds stratified by site and diagnosis; the number of folds was min(5, 20(0.5−*δ*)), the size of the smallest training cell, so that every validation fold holds both classes at every site. Three further methods remove site information without labels of new sites. Per-site centring subtracts each site’s training mean, as per-site standardization does in Section 6.3; its AUC_*R*_ is not a measure of the shortcut, because a reverse-set participant is centered with a site mean dominated by the other class, so only its test AUC is reported. Two closed-form projections remove a subspace estimated on the standardized training data: the span of the site-by-class mean offsets from the class means, of rank at most 10, or the span of the site mean offsets pooled over classes, of rank at most 5. At *δ* = 0.5, the first equals the site-mean projection of Section 6.3. A pooled model is then fitted on the projected data. Each method was fitted at every *δ* at which it is defined.

The criteria in Table S3 (PC1 to PC6) were fixed before the experiment was run. Evaluation estimates were computed for the pooled model only: subject-level five-fold cross-validation stratified by diagnosis, with tuning inside each fold, and leaving one training site out, averaging the AUC_*W*_ over the six held-out training sites.

#### S5.3. Results

Table S9 lists the means. The mean AUC_*R*_ of the pooled model fell at each successive level of *δ*. Relative to *δ* = 0, the paired drops were 0.09, 0.18, 0.29, 0.39 and 0.49, and at each nonzero level all 50 repeats were below their own balanced value; the AUC_*R*_ was below chance in 8, 25, 46, 50 and 50 repeats. Site-by-class weights make site and diagnosis independent in the weighted training sample but add no information; their AUC_*R*_ stayed 0.12 to 0.28 below that of L3 for *δ* ≥ 0.2, and poorly estimated offsets of the minority cells, with 2 to 8 participants, may contribute. The class-conditional projection showed a similar decline in AUC_*R*_, possibly for the same reason. The projection pooled over classes kept the mean AUC_*R*_ between 0.641 and 0.686 while every site held both classes, against 0.665 at balance, but lowered the test AUC as *δ* grew, to 0.587 against 0.613 for the pooled model at *L/L*_pure_ = 0.64, and at *δ* = 0.5 it removed the class difference together with the site means, as per-site centring does. L1 and L3 differed by less than 0.002 in mean test and AUC_*R*_ at every *δ* below 0.5, where both are defined. Their lower test AUC at *L/L*_pure_ = 0.64, where each site holds 2 participants of its minority class, may reflect the cost of using only within-site contrasts: the effective within-site sample size *H* falls from 30 to 10.8, whereas the pooled model also uses contrasts between sites. Because *δ* changes the minority counts, *L* and *H* together, these attributions are not separately tested.

**Table S9:** Partial confounding (ABIDE-I, CC200, *k* = 3, 20 participants per training site, means over 50 repeats). Pooled: pooled logistic regression; RW: site-by-class weights; CB: ComBat with diagnosis protected; P-cond: projection of the site-by-class offsets; P-pool: projection of the site offsets pooled over classes; Ctr: per-site centring. –: undefined, or for Ctr not a measure of the shortcut.

| *L*/*L*<sub>pure</sub> | Pooled | RW | CB | P-cond | P-pool | Ctr | L1 | L3 |
|---|---|---|---|---|---|---|---|---|
| AUC<sub>*R*</sub> |  |  |  |  |  |  |  |  |
| 0.00 | 0.667 | 0.667 | 0.662 | 0.664 | 0.665 | – | 0.656 | 0.657 |
| 0.04 | 0.579 | 0.608 | 0.601 | 0.588 | 0.683 | – | 0.661 | 0.661 |
| 0.16 | 0.482 | 0.539 | 0.539 | 0.500 | 0.686 | – | 0.660 | 0.659 |
| 0.36 | 0.380 | 0.438 | 0.473 | 0.397 | 0.673 | – | 0.646 | 0.647 |
| 0.64 | 0.276 | 0.321 | 0.436 | 0.288 | 0.641 | – | 0.604 | 0.603 |
| 1.00 | 0.181 | – | – | 0.185 | 0.500 | – | – | – |
| AUC<sub>*W*</sub> *on the* 11 *test sites* |  |  |  |  |  |  |  |  |
| 0.00 | 0.645 | 0.647 | 0.649 | 0.643 | 0.642 | 0.650 | 0.649 | 0.650 |
| 0.04 | 0.644 | 0.645 | 0.648 | 0.642 | 0.644 | 0.649 | 0.651 | 0.651 |
| 0.16 | 0.639 | 0.641 | 0.643 | 0.639 | 0.637 | 0.643 | 0.644 | 0.645 |
| 0.36 | 0.630 | 0.633 | 0.634 | 0.629 | 0.621 | 0.630 | 0.631 | 0.631 |
| 0.64 | 0.613 | 0.613 | 0.610 | 0.613 | 0.587 | 0.597 | 0.597 | 0.596 |
| 1.00 | 0.599 | – | – | 0.599 | 0.500 | 0.500 | – | – |

### S6. Deep within-site objectives

We asked whether the within-site principle carries over to a deep representation, and how it compares with deep domain generalization; Section 6.5 summarizes the results. All deep models used the BrainNetCNN backbone [53] of the robustness analysis.

#### Frozen encoder with linear heads

A denoising autoencoder with 20% symmetric masking was trained on an unlabeled pool made of the training participants, without their labels, and all ABIDE-I participants at sites that were neither training nor test sites of the repeat; input standardization was fitted on the same pool. Training used Adam for 100 epochs, with a learning rate of 10^*−*4^, weight decay 5 × 10^*−*4^ and batch size 14. Test-site participants and the reverse set never entered it. Three linear heads were fitted on the frozen embedding of the training participants: logistic regression (E-CE), linear Group DRO with one group per site (E-GDRO), and L3 (E-L3).

#### End-to-end baselines

These models were trained from random initialization with the settings of the robustness analysis, SGD with a learning rate of 10^*−*4^, momentum 0.9, weight decay 5 × 10^*−*4^, batch size 14 and 50 epochs, without tuning. They were ERM (D-ERM), online Group DRO with one group per site (D-GDRO), and a multi-source domain-adversarial network [16] (D-DANN) with a site discriminator behind a gradient-reversal layer, which also saw the same unlabeled pool. In timing runs, the D-DANN loss diverged because the encoder could enlarge its unnormalized features without bound; before the formal runs, and judged on training losses only, we normalized the discriminator input with a layer normalization without affine parameters.

The four cells were *k* ∈ {2, 4}, *b* = 5, one-way and two-way, with 50 repeats; in the *k* = 2 two-way cell, repeats 0–9 had been used in a pilot and only repeats 10–49 were used for the criteria. Table S10 shows the results. With the same embedding, the L3 head kept the AUC_*R*_ at 0.58–0.60, against 0.34–0.51 for the logistic head, at similar test AUC. Criterion D1 was not met because the difference in the *k* = 4 two-way cell was 0.07, below the threshold of 0.10. The end-to-end baselines had values of AUC_*R*_ of 0.22–0.51. In this D-DANN configuration, the site remained linearly decodable from the representation. After the final epoch, a logistic regression on the raw 128-dimensional layer, with five folds stratified by site within the training and external pool, identified the site with a mean accuracy of 0.69–0.91 across cells and 0.61–0.97 in single repeats, against 0.42–0.48 and 0.30–0.58 for ERM, with a chance level of 0.08. This probe measures decodability within the pool, not transfer to unseen sites; the D-DANN encoder had used the whole pool and its site labels during training, the ERM encoder only the labeled training participants. The discriminator of D-DANN, whose accuracy during the last epoch was near 0, read the layer-normalized representation, so the two accuracies are not directly comparable. All deep models stayed below the linear models in test AUC, at 0.55–0.58 against 0.58–0.63.

**Table S10:** Deep models (ABIDE-I, CC200, *b* = 5). Within-site test AUC / AUC_*R*_, means over repeats (40 for *k* = 2 two-way, 50 otherwise). Linear C0 and L3 are the models of the main text.

|  | *k* = 2, one-way | *k* = 2, two-way | *k* = 4, one-way | *k* = 4, two-way |
|---|---|---|---|---|
| E-CE (frozen encoder) | 0.567 / 0.341 | 0.579 / 0.406 | 0.570 / 0.471 | 0.573 / 0.513 |
| E-GDRO (frozen encoder) | 0.564 / 0.358 | 0.576 / 0.400 | 0.569 / 0.497 | 0.573 / 0.515 |
| E-L3 (frozen encoder) | 0.554 / 0.577 | 0.584 / 0.598 | 0.569 / 0.592 | 0.583 / 0.586 |
| D-ERM | 0.554 / 0.268 | 0.574 / 0.354 | 0.568 / 0.407 | 0.577 / 0.513 |
| D-GDRO | 0.554 / 0.267 | 0.573 / 0.355 | 0.567 / 0.405 | 0.576 / 0.513 |
| D-DANN | 0.554 / 0.218 | 0.565 / 0.300 | 0.563 / 0.379 | 0.571 / 0.492 |
| Linear C0 | 0.596 / 0.199 | 0.616 / 0.315 | 0.607 / 0.388 | 0.623 / 0.524 |
| Linear L3 | 0.582 / 0.603 | 0.619 / 0.642 | 0.604 / 0.622 | 0.632 / 0.647 |

### S7. Robustness, statistical tests and further details

#### S7.1. Robustness variants

Table S11 gives the three pre-specified robustness criteria for the three ABIDE-I variants. The BrainNetCNN cost at *k* = 1 exceeded its threshold of 0.03 only marginally, and the bridging comparisons of the three variants rested on 5 to 16 repeats in which both designs were feasible.

**Table S11:** Robustness variants of ABIDE-I. Q1: cost of purity M *−* P at *k* = 1 and *k* = 6, and AUC_*R*_ of P at *k* = 1 and *k* = 6. Q2: *E*_subj_ *−* AUC_*W*_ at *k* = 2, and mean absolute error of *E*_subj_ and LSPO at *k* = 2. Q3: C0 *−* S0 in test and AUC_*R*_, two-way *b* = 5, *k* = 2, with the number of feasible repeats.

|  | QC subset (*n* = 873) | Harvard-Oxford | BrainNetCNN |
|---|---|---|---|
| Q1 cost, *k* = 1 → 6 | 0.073 → 0.018 | 0.064 → 0.016 | 0.032 → 0.020 |
| Q1 AUC<sub>*R*</sub>, *k* = 1 → 6 | 0.02 → 0.34 | 0.03 → 0.37 | 0.11 → 0.37 |
| Q2 bias of *E*<sub>subj</sub> | +0.37 | +0.38 | +0.35 |
| Q2 MAE, *E*<sub>subj</sub> / LSPO | 0.37 / 0.14 | 0.38 / 0.15 | 0.35 / 0.14 |
| Q3 test / reverse-set difference | +0.012 / +0.18 (15) | +0.031 / +0.22 (16) | +0.035 / +0.16 (5) |

#### S7.2. ComBat null test

Before ComBat was applied to the bridged designs, we ran it on pure noise with the dimensions of each atlas: standard normal features plus one *N* (0, 1) shift vector per site, no diagnostic effect, *k* = 2, *b* = 5, one-way and two-way, five repeats each. The pre-specified requirement was a mean AUC_*R*_ within [0.40, 0.60]. With empirical Bayes, ComBat gave 0.000 in all four groups. Empirical Bayes shrinks each site’s location estimate towards a common prior, so a fraction of each site shift remains after harmonization; in an unbalanced design this remainder is correlated with the class, and across thousands of features a linear classifier exploits it. In a small simulation, exact removal of site means and ComBat without empirical Bayes both gave about 0.5. Without empirical Bayes, three of the four groups passed, with 0.53, 0.41 and 0.44, and the Harvard-Oxford two-way group gave 0.34. We therefore report only the test AUC of ComBat in the bridged designs, which was within 0.01 of C0 for both versions in all four *b* = 5 cells and both atlases.

#### S7.3. Corrected resampled tests

Table S12 lists all 82 corrected resampled *t*-tests [52], grouped into the six families within which Holm correction was applied. The statistic is the mean paired difference divided by its standard deviation over the *J* repeats times 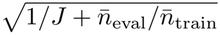, where 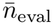 is the mean number of participants evaluated at the test sites or in the reverse set and 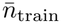 the mean number of training participants, referred to a *t* distribution with *J* − 1 degrees of freedom. For each paired contrast the table gives the mean difference over the *J* repeats, the number of repeats with a positive difference (*n*_*>*0_), and the two-sided *p*-values before and after Holm correction. One test remains below 0.05 after correction. As explained in Section 5.4, the correction is an approximation in this design; the counts of positive repeats describe stability across overlapping splits and are not independent trials. Cells: *k, b*, one-way (1w) or two-way (2w).

**Table S12:** Corrected resampled *t*-tests of the paired contrasts (AUC_*W*_ : within-site AUC on held-out sites; AUC_*R*_: site-reversal AUC).

| Cohort | Contrast | Metric | Cell | *J* | Mean | *n*<sub>>0</sub> | *p* | *p*<sub>Holm</sub> |
|---|---|---|---|---|---|---|---|---|
| *1. Cost of class purity* |  |  |  |  |  |  |  |  |
| ABIDE-I | M − P | AUC<sub>*W*</sub> | k1 | 50 | +0.057 | 37 | 0.674 | 1.000 |
| ABIDE-I | M − P | AUC<sub>*W*</sub> | k2 | 50 | +0.053 | 40 | 0.615 | 1.000 |
| ABIDE-I | M − P | AUC<sub>*W*</sub> | k4 | 50 | +0.028 | 34 | 0.734 | 1.000 |
| ABIDE-I | M − P | AUC<sub>*W*</sub> | k6 | 50 | +0.015 | 29 | 0.868 | 1.000 |
| *2. Evaluation* |  |  |  |  |  |  |  |  |
| ABIDE-I | *E*<sub>subj</sub> − AUC<sub>*W*</sub> | AUC<sub>*W*</sub> | k2 | 50 | +0.365 | 50 | 0.006 | 0.035 |
| ABIDE-I | abs. error LSPO − subj. | AUC<sub>*W*</sub> | k2 | 50 | −0.204 | 6 | 0.371 | 1.000 |
| ABIDE-I | *E*<sub>subj</sub> − AUC<sub>*W*</sub> | AUC<sub>*W*</sub> | k4 | 50 | +0.269 | 50 | 0.062 | 0.309 |
| ABIDE-I | abs. error LSPO − subj. | AUC<sub>*W*</sub> | k4 | 50 | −0.154 | 4 | 0.419 | 1.000 |
| ABIDE-I | *E*<sub>subj</sub> − AUC<sub>*W*</sub> | AUC<sub>*W*</sub> | k6 | 50 | +0.189 | 50 | 0.107 | 0.428 |
| ABIDE-I | abs. error LSPO − subj. | AUC<sub>*W*</sub> | k6 | 50 | −0.100 | 7 | 0.536 | 1.000 |
| *3. Bridging* |  |  |  |  |  |  |  |  |
| ABIDE-I | C0 − B0 | AUC<sub>*R*</sub> | k2/b5/1w | 50 | +0.079 | 50 | 0.086 | 1.000 |
| ABIDE-I | C0 − B0 | AUC<sub>*W*</sub> | k2/b5/1w | 50 | +0.022 | 39 | 0.634 | 1.000 |
| ABIDE-I | C0 − B0 | AUC<sub>*R*</sub> | k2/b5/2w | 50 | +0.183 | 50 | 0.046 | 0.642 |
| ABIDE-I | C0 − B0 | AUC<sub>*W*</sub> | k2/b5/2w | 50 | +0.040 | 44 | 0.471 | 1.000 |
| ABIDE-I | C0 − B0 | AUC<sub>*R*</sub> | k4/b5/1w | 50 | +0.117 | 50 | 0.159 | 1.000 |
| ABIDE-I | C0 − B0 | AUC<sub>*W*</sub> | k4/b5/1w | 50 | +0.025 | 39 | 0.543 | 1.000 |
| ABIDE-I | C0 − B0 | AUC<sub>*R*</sub> | k4/b5/2w | 50 | +0.253 | 50 | 0.017 | 0.273 |
| ABIDE-I | C0 − B0 | AUC<sub>*W*</sub> | k4/b5/2w | 50 | +0.042 | 43 | 0.415 | 1.000 |
| ABIDE-I | C0 − S0 | AUC<sub>*R*</sub> | k2/b5/1w | 29 | +0.096 | 29 | 0.085 | 1.000 |
| ABIDE-I | C0 − S0 | AUC<sub>*W*</sub> | k2/b5/1w | 29 | +0.015 | 18 | 0.740 | 1.000 |
| ABIDE-I | C0 − S0 | AUC<sub>*R*</sub> | k2/b5/2w | 16 | +0.238 | 16 | 0.021 | 0.312 |
| ABIDE-I | C0 − S0 | AUC<sub>*W*</sub> | k2/b5/2w | 16 | +0.044 | 15 | 0.451 | 1.000 |
| ABIDE-I | C0 − S0 | AUC<sub>*R*</sub> | k4/b5/1w | 35 | +0.133 | 35 | 0.107 | 1.000 |
| ABIDE-I | C0 − S0 | AUC<sub>*W*</sub> | k4/b5/1w | 35 | +0.024 | 28 | 0.504 | 1.000 |
| ABIDE-I | C0 − S0 | AUC<sub>*R*</sub> | k4/b5/2w | 15 | +0.291 | 15 | 0.048 | 0.642 |
| ABIDE-I | C0 − S0 | AUC<sub>*W*</sub> | k4/b5/2w | 15 | +0.028 | 11 | 0.564 | 1.000 |
| *4. Within-site estimation* |  |  |  |  |  |  |  |  |
| ABIDE-I | L3 − C0 | AUC<sub>*R*</sub> | k2/b2/1w | 50 | +0.437 | 50 | 0.026 | 0.546 |
| ABIDE-I | L3 − C0 | AUC<sub>*W*</sub> | k2/b2/1w | 50 | −0.029 | 15 | 0.769 | 1.000 |
| ABIDE-I | L3 − C0 | AUC<sub>*R*</sub> | k2/b2/2w | 50 | +0.425 | 50 | 0.026 | 0.546 |
| ABIDE-I | L3 − C0 | AUC<sub>*W*</sub> | k2/b2/2w | 50 | −0.003 | 27 | 0.973 | 1.000 |
| ABIDE-I | L3 − C0 | AUC<sub>*R*</sub> | k2/b5/1w | 50 | +0.404 | 50 | 0.017 | 0.386 |
| ABIDE-I | L3 − C0 | AUC<sub>*W*</sub> | k2/b5/1w | 50 | −0.014 | 18 | 0.846 | 1.000 |
| ABIDE-I | L3 − C0 | AUC<sub>*R*</sub> | k2/b5/2w | 50 | +0.337 | 50 | 0.014 | 0.341 |
| ABIDE-I | L3 − C0 | AUC<sub>*W*</sub> | k2/b5/2w | 50 | +0.005 | 28 | 0.919 | 1.000 |
| ABIDE-I | L3 − C0 | AUC<sub>*R*</sub> | k2/b10/1w | 50 | +0.373 | 50 | 0.024 | 0.517 |
| ABIDE-I | L3 − C0 | AUC<sub>*W*</sub> | k2/b10/1w | 50 | −0.004 | 24 | 0.931 | 1.000 |
| ABIDE-I | L3 − C0 | AUC<sub>*R*</sub> | k2/b10/2w | 50 | +0.184 | 50 | 0.042 | 0.801 |
| ABIDE-I | L3 − C0 | AUC<sub>*W*</sub> | k2/b10/2w | 50 | +0.007 | 33 | 0.746 | 1.000 |
| ABIDE-I | L3 − C0 | AUC<sub>*R*</sub> | k4/b2/1w | 50 | +0.277 | 50 | 0.135 | 1.000 |
| ABIDE-I | L3 − C0 | AUC<sub>*W*</sub> | k4/b2/1w | 50 | −0.021 | 19 | 0.801 | 1.000 |
| ABIDE-I | L3 − C0 | AUC<sub>*R*</sub> | k4/b2/2w | 50 | +0.238 | 50 | 0.098 | 1.000 |
| ABIDE-I | L3 − C0 | AUC<sub>*W*</sub> | k4/b2/2w | 50 | −0.001 | 26 | 0.990 | 1.000 |
| ABIDE-I | L3 − C0 | AUC<sub>*R*</sub> | k4/b5/1w | 50 | +0.234 | 50 | 0.138 | 1.000 |
| ABIDE-I | L3 − C0 | AUC<sub>*W*</sub> | k4/b5/1w | 50 | −0.003 | 26 | 0.961 | 1.000 |
| ABIDE-I | L3 − C0 | AUC<sub>*R*</sub> | k4/b5/2w | 50 | +0.123 | 50 | 0.160 | 1.000 |
| ABIDE-I | L3 − C0 | AUC<sub>*W*</sub> | k4/b5/2w | 50 | +0.009 | 35 | 0.725 | 1.000 |
| ABIDE-I | L3 − C0 | AUC<sub>*R*</sub> | k4/b10/1w | 50 | +0.186 | 50 | 0.117 | 1.000 |
| ABIDE-I | L3 − C0 | AUC<sub>*W*</sub> | k4/b10/1w | 50 | +0.002 | 27 | 0.958 | 1.000 |
| ABIDE-I | L3 − C0 | AUC<sub>*R*</sub> | k4/b10/2w | 50 | −0.011 | 20 | 0.811 | 1.000 |
| ABIDE-I | L3 − C0 | AUC<sub>*W*</sub> | k4/b10/2w | 50 | +0.007 | 38 | 0.551 | 1.000 |
| *5. Methods on class-pure data* |  |  |  |  |  |  |  |  |
| ABIDE-I | LSPO tuning − B0 | AUC<sub>*R*</sub> | k2 | 50 | +0.004 | 26 | 0.786 | 1.000 |
| ABIDE-I | LSPO tuning − B0 | AUC<sub>*W*</sub> | k2 | 50 | +0.001 | 19 | 0.925 | 1.000 |
| ABIDE-I | LSPO tuning − B0 | AUC<sub>*R*</sub> | k4 | 50 | +0.003 | 21 | 0.868 | 1.000 |
| ABIDE-I | LSPO tuning − B0 | AUC<sub>*W*</sub> | k4 | 50 | −0.000 | 16 | 0.982 | 1.000 |
| ABIDE-I | LSPO tuning − B0 | AUC<sub>*R*</sub> | k6 | 50 | +0.003 | 20 | 0.864 | 1.000 |
| ABIDE-I | LSPO tuning − B0 | AUC<sub>*W*</sub> | k6 | 50 | +0.000 | 18 | 0.954 | 1.000 |
| ABIDE-I | NAP − B0 | AUC<sub>*R*</sub> | k2 | 50 | +0.002 | 29 | 0.866 | 1.000 |
| ABIDE-I | NAP − B0 | AUC<sub>*W*</sub> | k2 | 50 | −0.001 | 24 | 0.959 | 1.000 |
| ABIDE-I | NAP − B0 | AUC<sub>*R*</sub> | k4 | 50 | −0.001 | 21 | 0.961 | 1.000 |
| ABIDE-I | NAP − B0 | AUC<sub>*W*</sub> | k4 | 50 | −0.000 | 25 | 0.983 | 1.000 |
| ABIDE-I | NAP − B0 | AUC<sub>*R*</sub> | k6 | 50 | +0.001 | 27 | 0.958 | 1.000 |
| ABIDE-I | NAP − B0 | AUC<sub>*W*</sub> | k6 | 50 | −0.001 | 24 | 0.947 | 1.000 |
| ABIDE-I | Group DRO − B0 | AUC<sub>*R*</sub> | k2 | 50 | −0.003 | 12 | 0.757 | 1.000 |
| ABIDE-I | Group DRO − B0 | AUC<sub>*W*</sub> | k2 | 50 | +0.000 | 25 | 0.963 | 1.000 |
| ABIDE-I | Group DRO − B0 | AUC<sub>*R*</sub> | k4 | 50 | −0.001 | 18 | 0.943 | 1.000 |
| ABIDE-I | Group DRO − B0 | AUC<sub>*W*</sub> | k4 | 50 | +0.000 | 27 | 0.958 | 1.000 |
| *6. Replication* |  |  |  |  |  |  |  |  |
| ABIDE-II | *E*<sub>subj</sub> − AUC<sub>*W*</sub> | AUC<sub>*W*</sub> | k2 | 50 | +0.376 | 50 | 0.024 | 0.383 |
| ABIDE-II | abs. error LSPO − subj. | AUC<sub>*W*</sub> | k2 | 50 | −0.184 | 5 | 0.474 | 1.000 |
| ABIDE-II | abs. error LSPO − subj. | AUC<sub>*W*</sub> | k4 | 50 | −0.102 | 9 | 0.727 | 1.000 |
| ABIDE-II | M − P | AUC<sub>*W*</sub> | k1 | 50 | +0.050 | 35 | 0.728 | 1.000 |
| ABIDE-II | cost, *k*4 − *k*1 | AUC<sub>*W*</sub> | k4-k1 | 50 | −0.050 | 19 | 0.819 | 1.000 |
| ABIDE-II | P, *k*4 − *k*1 | AUC<sub>*R*</sub> | k4-k1 | 50 | +0.237 | 50 | 0.192 | 1.000 |
| ABIDE-II | L3 − C0 | AUC<sub>*R*</sub> | k2/b5/1w | 50 | +0.391 | 50 | 0.036 | 0.533 |
| ABIDE-II | L3 − C0 | AUC<sub>*W*</sub> | k2/b5/1w | 50 | −0.023 | 17 | 0.799 | 1.000 |
| ABIDE-II | L3 − C0 | AUC<sub>*R*</sub> | k2/b5/2w | 50 | +0.239 | 50 | 0.055 | 0.766 |
| ABIDE-II | L3 − C0 | AUC<sub>*W*</sub> | k2/b5/2w | 50 | −0.006 | 21 | 0.901 | 1.000 |
| ADHD-200 | C0 − S0 | AUC<sub>*R*</sub> | k1/b5/2w | 48 | +0.076 | 46 | 0.462 | 1.000 |
| ADHD-200 | C0 − S0 | AUC<sub>*W*</sub> | k1/b5/2w | 48 | +0.013 | 31 | 0.900 | 1.000 |
| ADHD-200 | L3 − C0 | AUC<sub>*R*</sub> | k1/b5/1w | 60 | +0.518 | 60 | 0.099 | 1.000 |
| ADHD-200 | L3 − C0 | AUC<sub>*W*</sub> | k1/b5/1w | 60 | +0.005 | 34 | 0.967 | 1.000 |
| ADHD-200 | L3 − C0 | AUC<sub>*R*</sub> | k1/b5/2w | 60 | +0.440 | 60 | 0.125 | 1.000 |
| ADHD-200 | L3 − C0 | AUC<sub>*W*</sub> | k1/b5/2w | 60 | +0.004 | 35 | 0.954 | 1.000 |

#### S7.4. Published multi-site methods

Table S13 gives all results of the two published methods. In both settings the unlabeled features of the test-site participants entered the fit, and no test labels were used. In the original transductive setting the reverse set also entered training without labels; in the second setting it was kept out and scored after training. The mixed design M has no reverse set, so it was run once. Subject-level cross-validation uses class-pure training data only and is the same for both settings. The graph network with the CC200 atlas was run in the transductive setting only.

**Table S13:** Published multi-site methods on ABIDE-I (*n* = 40, 50 repeats). Within-site test AUC and AUC_*R*_ for *k* = 2 / *k* = 4; *E*_subj_: subject-level five-fold cross-validation of B0 at *k* = 2. Trans.: original transductive setting, with unlabeled test-site and reverse-set features in the fit; out: unlabeled test-site features in the fit, reverse set kept out of training and scored afterwards.

| Method | Setting | B0 test | B0 reverse | C0 test | C0 reverse | M test | *E*<sub>subj</sub> |
|---|---|---|---|---|---|---|---|
| Logistic regression | inductive | .575 / .581 | .120 / .269 | .614 / .623 | .301 / .524 | .627 / .609 | .940 |
| Graph network, HO | trans. | .589 / .634 | .107 / .543 | .620 / .642 | .608 / .619 | .604 / .605 | 1.000 |
| Graph network, HO | out | .559 / .591 | .017 / .222 | .599 / .630 | .306 / .557 |  |  |
| Graph network, CC200 | trans. | .598 / .627 | .070 / .524 | .643 / .641 | .646 / .638 | .618 / .605 | 1.000 |
| MIDA pipeline | trans. | .625 / .642 | .544 / .576 | .643 / .648 | .596 / .622 | .612 / .611 | .352 |
| MIDA pipeline | out | .519 / .527 | .347 / .404 | .598 / .625 | .429 / .582 |  |  |

